# An electrophysiological atlas of the mouse brain

**DOI:** 10.64898/2026.12.12.773144

**Authors:** Alon Saguy, Han Yu, Pranav Rai, Kcénia Bougrova, Cole Hurwitz, Petrina Lau, Cyrille Rossant, Mayo Faulkner, Charlie Windolf, Julius Benson, Niccolò Bonacchi, Joana Catarino, Felicia Davatolhagh, Fei Hu, Anup Khanal, Christopher Krasniak, Inês Laranjeira, Guido Meijer, Maxwell Melin, Kimberly E. Miller, Nathaniel J. Miska, Jean-Paul Noel, Alejandro Pan-Vazquez, Noam Roth, Karolina Socha, Marsa Taheri, Anne E. Urai, Dora Angelaki, Matteo Carandini, Anne K. Churchland, Yang Dan, Kenneth D. Harris, Michael Häusser, Zachary F. Mainen, Thomas D. Mrsic-Flogel, Ilana B. Witten, Anthony M. Zador, Tatiana A. Engel, Sonja B. Hofer, Gaëlle A. Chapuis, Yanliang Shi, Olivier Winter, Nicholas A. Steinmetz, Liam Paninski, International Brain Laboratory

**Affiliations:** Columbia University, New York, NY, USA; Champalimaud Foundation, Lisbon, Portugal; IBM, Boston, MA, USA; University College London, London, UK; New York University, New York, NY, USA; William James Center for Research, ISPA – Instituto Universitário, Lisbon, Portugal; University of California, Los Angeles, Los Angeles, CA, USA; University of California, Berkeley, Berkeley, CA, USA; Cold Spring Harbor Laboratory, Cold Spring Harbor, NY, USA; University of Washington, Seattle, WA, USA; University of Minnesota, Minneapolis, MN, USA; Princeton University, Princeton, NJ, USA; Leiden University, Leiden, The Netherlands; School of Biomedical Sciences, The University of Hong Kong, Hong Kong, China; University of Geneva, Geneva, Switzerland; Tufts University, Boston, MA, USA; Virtual Entity

**Keywords:** Electrophysiology, Neuropixels, mouse brain, brain region classification, cell type classification, probe localization

## Abstract

Brain-wide atlases of gene expression, cell types, and connectivity provide common anatomical references for interpreting and integrating measurements across experiments, animals, and laboratories, but no comparable reference exists for electrical activity. Here, we present the Electrophysiological Reference Atlas (ElectRA), a brain-wide atlas of electrophysiological signatures in the mouse brain, built from 956 Neuropixels recordings across 12 laboratories of the International Brain Laboratory. The atlas maps local field potential and action potential features throughout the brain, together with the distribution of single-neuron phenotypes at each brain location. The atlas recapitulates anatomical boundaries, reveals electrophysiological landmarks, and predicts electrophysiological features in held-out recordings at sparsely measured brain locations. We further show that electrophysiologically defined neuronal phenotypes are spatially organized and correspond to transcriptomically defined cell classes throughout the brain, and that they distinguish ground-truth cerebellar cell types. We use the atlas to localize probes automatically, identifying the brain location of a recording from its electrophysiological features. We publicly release the dataset, trained models, pipelines and interactive tools, with which experimenters can compare a new recording with the signals expected at its location and localize their probes automatically.

## INTRODUCTION

Electrical activity is the fundamental language through which neurons communicate, process information, and coordinate activity across distributed brain circuits. Patterns of action potentials and local field potentials arise from interactions among neurons and synapses across multiple spatial and temporal scales^1,2^, and provide the physiological substrate of perception, cognition, learning, and behavior^3–5^. In recent years, large-scale atlases have systematically mapped gene expression^6–8^, cell types^9–15^, and connectivity^16–19^ within common coordinate frameworks (CCFs)^20–23^ in the mouse as well as in humans, primates, flies and fish. These resources have become indispensable references for interpreting experiments and relating measurements across studies. Prior work from the International Brain Laboratory (IBL)^24^ analyzed the spike counts of recorded neurons in hundreds of regions of the mouse brain in relation to a decision-making task but did not systematically create a reference of the signals themselves. Other compilations of electrophysiological measurements have been limited to the cortex and to bulk signals such as the intracranial electroencephalogram or local field potentials^25–27^. The spatial organization of extracellular electrical signals, from field potentials to the spikes of single neurons, has not been systematically characterized at a brain-wide scale in mammals.

Although past studies of extracellular electrophysiological recordings have revealed numerous canonical regional signatures, such as the narrow spike waveforms of fast-spiking, parvalbumin-expressing interneurons^28,29^ and the existence of prominent theta oscillations in the hippocampus during locomotion^30,31^, these observations have largely remained fragmented across individual studies. Historically, constructing a brain-wide reference has been hindered by differences in acquisition protocols, feature-extraction pipelines, anatomical annotations, and data formats, which make recordings from different laboratories difficult to combine. High-density probes such as Neuropixels^32–34^ now enable simultaneous measurements of extracellular electrophysiological signals across hundreds of recording sites with characteristics suitable for measurement of both local field potentials (LFPs) and action potentials (APs). Meanwhile, large collaborative efforts using such methods have begun to generate sufficiently standardized and reproducible datasets to support systematic brain-wide analyses^24,35–38^.

A brain-wide atlas of electrophysiological properties would provide both a scientific reference and a practical resource for extracellular recording experiments. Such an atlas would systematically characterize how electrical signatures vary across anatomical structures and how the distributions of single-neuron electrophysiological phenotypes change throughout the brain. By placing these measurements in a common anatomical framework, the atlas could also facilitate comparisons between electrical properties and other brain-wide modalities, including gene expression and cellular composition^39–41^. Finally, if electrical signatures are sufficiently structured by anatomy, this relationship could potentially be used in the inverse direction to infer anatomical identity from recorded signals^42–45^ and to assist the localization of recording sites^46^.

However, constructing such an atlas presents a fundamental challenge: currently available brain-wide extracellular recordings sample activity along sparse, approximately one-dimensional probe trajectories, whereas an atlas requires estimates of electrophysiological features throughout the three-dimensional brain volume. Even a large collection of recordings leaves many locations unobserved. Existing brain-wide molecular and cellular atlases provide dense information about anatomical organization at these unobserved locations, raising the possibility that these atlases can provide useful context for inferring electrical properties between sampled locations. In this study, we assembled 956 Neuropixels 1.0 recordings in adult mice, spanning 584 brain regions, into a brain-wide atlas of electrophysiological properties. The dataset includes 289 recordings that have not been published before. We developed standardized pipelines for quality control and feature extraction. We then developed a context-conditioned neural network that interpolates expected electrophysiological properties throughout the brain. The resulting electrophysiological volume successfully predicted properties of held-out recordings, recapitulated known anatomical structures, and revealed new electrophysiological landmarks. A complementary generative unit-level model represents the diversity of neuronal waveforms, firing statistics, and population coupling^47^ at each location; we show that its electrophysiological phenotypes relate to transcriptomic cell classes, with an application to cerebellar cell type classification. Finally, we applied the atlas to the localization of recording sites, by automated alignment of recordings along histologically reconstructed probe tracks and from the electrophysiological recording alone. We provide the atlas, datasets, trained models, software tools, a visualization website, and accompanying documentation as an open resource for the community.

## RESULTS

### A brain-wide dataset of electrophysiological features

We analyzed a curated electrophysiology dataset that combines the Reproducibility and Brain-Wide Map recording sessions^24,37^ with additional Neuropixels 1.0 sessions from the International Brain Laboratory, producing a total of 1,049 insertions in 162 mice. Recording sites were localized by reconstructing each probe track from histology, registering it to the Allen Common Coordinate Framework (CCF)^20^, and aligning the recording channels along the track to electrophysiological landmarks^46^. For 119 of the 1,049 insertions, no such alignment was available, and the channels were placed along the reconstructed track by their spacing on the probe alone. Throughout, brain regions are reported at three levels of anatomical granularity, based on the IBL groupings of the regions of the Allen CCF^24^: Cosmos, which divides the brain into 10 major structures (Figure 1b); Beryl, which divides the brain into approximately 300 regions, including individual cortical areas and thalamic nuclei; and Allen, which retains the full anatomical resolution of the original Allen CCF parcellation.

**Figure 1.**
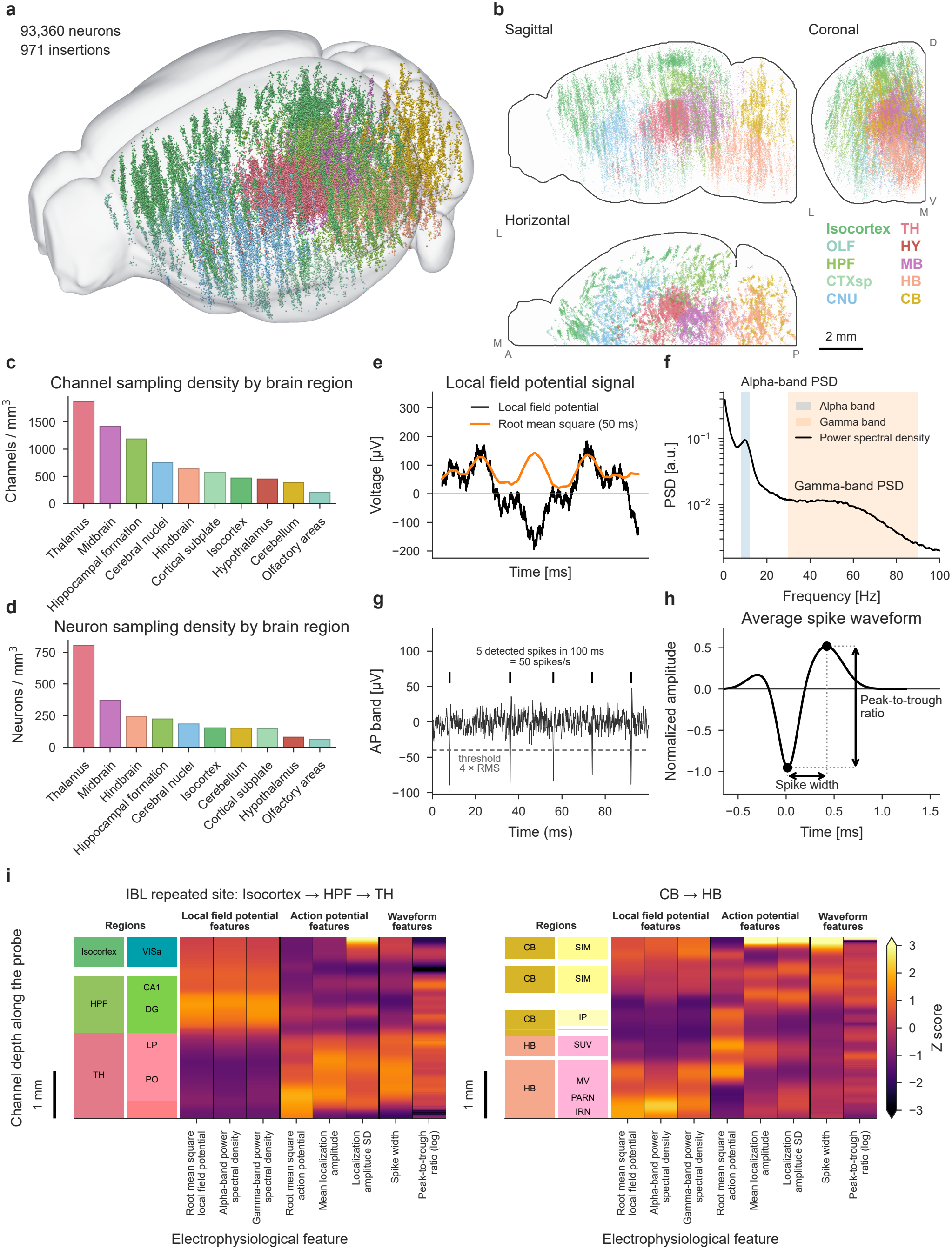
A brain-wide electrophysiological dataset. **(a)** Every quality-controlled, spike-sorted neuron of the unit-level dataset in the ten major brain structures (93,360 of the 101,135 units, on 971 insertions) is drawn as a sphere at its position in the Allen Common Coordinate Framework, colored by its structure (the 7,775 units in fiber tracts, ventricles and root are not shown). Neurons are mirrored onto the left hemisphere about the plane of symmetry of the atlas. **(b)** The same neurons in sagittal, coronal and horizontal projections of the left hemisphere, at one scale (Isocortex; OLF, olfactory areas; HPF, hippocampal formation; CTXsp, cortical subplate; CNU, cerebral nuclei; TH, thalamus; HY, hypothalamus; MB, midbrain; HB, hindbrain; CB, cerebellum). Each neuron is placed at its peak recording channel, and positions are randomly jittered for display (standard deviation 30 µm), since neurons recorded on one channel share a position. Scale bar, 2 mm. **(c)** Density of recording channels (channels per mm^3^ of each structure) in each major brain structure. **(d)** Density of neurons in each major brain structure. **(e)** Local field potential (LFP) and its root mean square (RMS), shown over 50 ms windows (the feature is the RMS of the whole 5 s snippet). **(f)** Power spectral density (PSD) of the LFP, whose band-averaged values in the alpha (8– 12 Hz) and gamma (30–90 Hz) bands are features. **(g)** The number of spikes per second detected on the channel, that is, crossing the detection threshold (4× RMS). **(h)** Average spike waveform, with its spike width (peak-to-trough duration) and peak-to-trough ratio. Panels e–h are schematic illustrations of how the features are computed, on a typical voltage scale, not recorded data. **(i)** Z-scored profiles of eight representative features along two Neuropixels insertions, grouped into LFP, action-potential and waveform features, to the right of two stripes giving the major brain divisions (Cosmos level, left) and the regions (Beryl level, right) of the channels. Left, the insertion at the IBL repeated site ^37^ with the median LFP power in the dentate gyrus (DG) among the 82 repeated-site insertions that cross it; right, an insertion through the cerebellum and hindbrain. Each feature is z-scored across the channels of its probe, on one color scale for both probes (saturating at ±3). Scale bar, 1 mm along the probe.

We applied stringent quality controls to exclude recordings with low data quality and histological errors. An automatic procedure (STAR Methods, Automatic quality control) flagged suspicious recordings according to three main metrics: the average deviation of an insertion from the other insertions recorded in the same brain regions; the number of dead or noisy recording channels^48^; and potential channel position errors, such as a probe assigned to the wrong histological track (Figure S1). The procedure marked 93 of the 1,049 insertions (9%) as bad. We tested the sensitivity of our quality control metrics by planting errors in recorded insertions. The quality controls caught most large position errors but few small ones (74% of the insertions shifted by 2 mm along the probe, 48% of those shifted by 1 mm and 20% of those shifted by 500 *µ*m, against 9% of the same insertions as recorded; Figure S1d). The models were trained and evaluated on the remaining insertions and then applied to the 93 flagged ones (STAR Methods).

The resulting dataset covers most brain regions, although unevenly. It consists of 956 insertions in 162 mice (the quality control removed no mouse entirely), from 653 sessions across 12 laboratories, and covers 23% of the brain volume. The spike-sorted neurons come from 971 insertions, because the unit-level model also keeps some insertions that the channel-level models leave out (Figure 1a,b; STAR Methods, Unit data). Channel density was highest in the thalamus, midbrain and hippocampal formation and lowest in the olfactory areas (Figure 1c), and neuron density followed a similar order (Figure 1d).

We characterized a diverse set of electrophysiological features recorded at each brain location. Each Neuropixels probe records an action potential band (AP; *>*300 Hz) and a local field potential band (LFP; *<*300 Hz) as separate streams, and we detected, localized, and denoised spikes in the AP band^49,50^. From these three types of signals we computed 43 electrophysiological features per recording channel, intended to capture commonly analyzed summaries of the signals. The single neurons isolated by spike sorting (Figure 1a,b,d) have features of their own (mean waveform, autocorrelogram and population coupling; Table S2), which we introduce with the unit-level atlas below.

Five features describe the AP band signal: its average activity (root mean square, RMS AP), the rate of detected spikes (spike-count; Figure 1g), the spatial coherence of the signal across neighboring channels (cor-ratio), and the mean and standard deviation of the spikes’ amplitude at their source, estimated by localizing each spike (alpha-mean, alpha-std)^49^.

Twenty-five features describe the LFP band. Seven measure its power: its average activity (root mean square, RMS LF) and its power spectral density (PSD) in six frequency bands (lfp: 0– 90 Hz; delta: 0–4 Hz; theta: 4–10 Hz; alpha: 8–12 Hz; beta: 15–30 Hz; gamma: 30–90 Hz), which have been related to functions such as motor planning, working memory and selective attention^1^. Seven more are the same measures of its first spatial difference along the probe (bipolar re-referencing, BPR), an estimate related to the current source density^51^. The last eleven describe the aperiodic and periodic components of the spectrum: the aperiodic offset and exponent, the error and *R*^2^ of the fit, the number of spectral peaks, and the residual power in the six bands^52^.

Thirteen features describe the waveforms of the spikes detected on each channel. The spikes were individually denoised and localized^49^, and for each spike we estimated features including spike width, peak-to-trough ratio, depolarization and repolarization slopes, spatial spread and slowness (the inverse of the propagation speed), which may relate to the biophysics and morphology of the neurons and have been used previously for cell type classification^53–57^ (Figure 1h; Table S1). Each spike was assigned to the one channel on which it was detected, where its amplitude relative to the channel’s noise was largest, and the value of a feature on a channel is its mean or standard deviation over the spikes assigned to that channel.

Because these spikes are detected before spike sorting assigns them to neurons, the waveform features of a channel pool all the neurons close enough to be detected on it. Each neuron contributes in proportion to how often it fires, large-amplitude neurons contribute more, the detection threshold makes the features depend on the recording’s noise, and overlapping and axonal spikes, which spike sorting would separate or discard, are included. The channel-level waveform features therefore describe the local population rather than single neurons, which we model with the unit-level atlas. Unlike the features of sorted neurons, they need no unit isolation and are available on every channel, including where few units pass the single-unit quality criteria.

Together, these features give a feature vector for each of 367,104 recording channels across the dataset, and along an insertion they vary with the brain regions the probe crosses (Figure 1i; each feature z-scored across the channels of its probe). All features are defined in the STAR Methods (LFP band features, AP band features, and Waveform features).

### Gene expression and cell type context enables brain-wide interpolation of electrical signals

Averaging the electrophysiological features within each region of the Allen CCF^20^ gives a coarse electrophysiological map, but features also vary within regions, following the heterogeneous organization of cell types and connections^9,11,58^. Resolving the finer-scale variation is challenging because our sampling at the sub-regional level was neither uniform nor complete: at 200 *µ*m resolution, the recordings sample about 14,300 of the 63,000 brain voxels (23%). We therefore developed an interpolation model that predicts the electrophysiological features at any location in the brain, at 200 *µ*m resolution.

To build the interpolation model, we relied on the spatial context provided by two complementary brain-wide reference atlases: molecular densities from the Allen Gene Expression Atlas (AGEA)^6,7^, which describes the spatial distribution of thousands of genes; and cellular densities from the Allen Brain Cell Atlas^11,12^, which describes the spatial density of 338 transcriptomically defined cell subclasses. We compressed the molecular and cellular representations independently using principal component analysis (50 components each) and used the resulting low-dimensional representations as the molecular and cellular context of each voxel (Figure 2a). Full details of these representations are provided in the STAR Methods.

**Figure 2.**
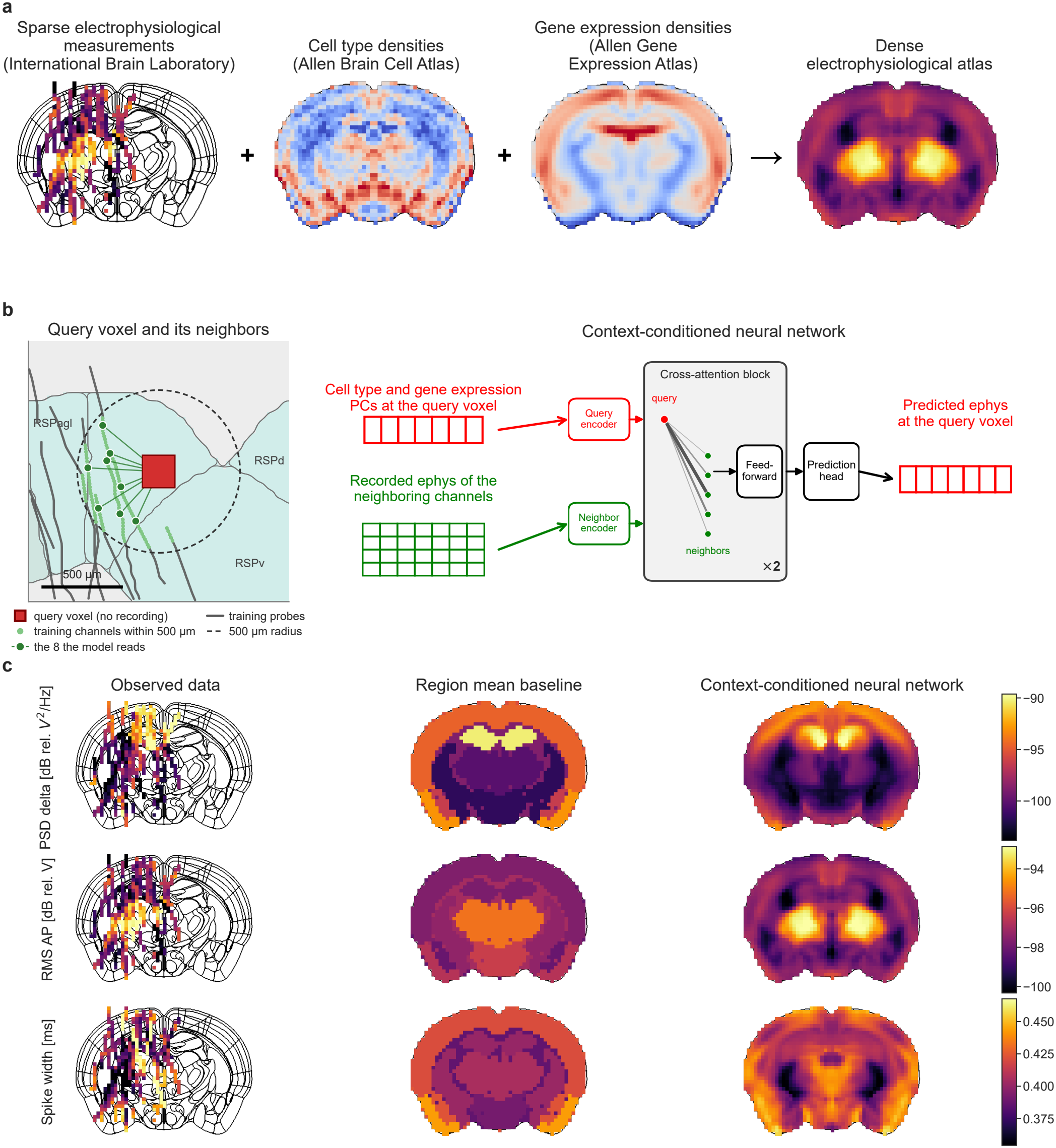
Interpolation conditioned on gene expression and cell types generates dense maps of channel-level electrophysiological properties. **(a)** Conceptual overview of atlas construction. Sparse electrophysiological measurements are combined with cell type densities (338 transcriptomic subclasses, Allen Brain Cell Atlas) and gene expression densities (4,345 genes, Allen Gene Expression Atlas) to generate a dense electrophysiological atlas. The example shows RMS AP in a coronal section. **(b)** Context-conditioned neural network. Left, a query voxel (red, 200 µm) without a recording, in a coronal section (AP = −1.2 mm, as in a and c) with the region boundaries (gray lines), training probes (dark green), the training channels within 500 µm (light green; dashed circle), and the up to eight training channels the model reads (dark green dots). Right, the model: a query encoder embeds the cell type and gene expression context of the query voxel, and a neighbor encoder the recorded features of each neighboring channel; in each of two cross-attention blocks, the query attends to the neighbors (line widths, attention weights) and a feed-forward layer updates the query; a prediction head then gives the feature vector at the query voxel. **(c)** Delta-band PSD, RMS AP, and spike width in a coronal section (AP = −1.2 mm) on a 200 µm grid. Columns show the recorded values of all insertions within ±100 µm of the section, the Cosmos-region-average baseline, and the prediction of the context-conditioned neural network.

The interpolation model is a context-conditioned neural network that combines this spatial context with the recordings of nearby channels to predict the electrophysiological features at any query location (Figure 2b). The recorded features of up to eight training channels within 500 *µ*m of the query provide local electrophysiological evidence, while the molecular and cellular context describes the query voxel itself. In the network, the context of the query voxel attends to the recordings of the neighboring channels through cross-attention layers^59,60^, and a prediction head estimates the expected channel-level electrophysiological properties at the query location. Applying the trained model throughout the brain produced a dense atlas of predicted electrophysiological features (Figure 2c).

The context-conditioned neural network outperformed other interpolation approaches (Figure S2; Figure S3a; Table S3). Averaged over the 43 features, the network reached a held-out *R*^2^ of 0.387, compared with 0.239 and 0.288 for Cosmos- and Beryl-region averages, 0.356 for ridge regression on the molecular and cellular context and the coordinates^61^, and 0.375 for the best spatial smoother we found, whose kernel width adapts to the local sampling density. Unlike region averages, the predicted maps of delta-band LFP power, RMS AP and spike width, among other features, varied both within and across anatomical regions (Figure 2c). Furthermore, our model’s lead over every baseline held in paired comparisons over resampled test mice and in a five-fold cross-validation over all 956 insertions (Table S3; Figure S3e; STAR Methods, Comparison of the methods). Ablation studies revealed that most of the context information came from the molecular atlas: a model conditioned on the molecular atlas alone was as accurate as the complete model (Figure S3e). The advantage of the context-conditioned neural network was largest at locations with sparse recordings. On the 4,694 test channels with at most two training insertions within 500 *µ*m (6% of the test channels), our model (*R*^2^ of 0.21) increased its lead to 0.10 over the adaptive smoother, and 0.08 over ridge regression (Figure S3f; Table S3).

Finally, we estimated the best accuracy that any interpolation could reach from the replicability of the recordings. Two recordings of the same place in different mice differ, through sampling variability and differences between animals, and this part of the variance cannot be predicted from the location. We estimated the sampling variability from the 12,130 test channels that have a training channel of another mouse within 50 *µ*m. The differences between these pairs of recordings give a ceiling on the *R*^2^ of any model predicting the average features in those brain locations (STAR Methods). On these channels, the ceiling was *R*^2^ = 0.51 and our model reached 0.45, closest to the ceiling for LFP features and least close for AP-band features (Figure S3b). The lower ceiling for waveform features reflects their lower replicability, whereas AP-band predictions leave the most room for improvement.

The atlas can be explored without programming on an interactive website (https://electra.iblcore.org; Figure S4). The website shows the recorded features of the channels and spike-sorted units summarized by brain region, the predicted electrophysiological volumes and their boundaries, and, at the same locations, the task-event responses of the IBL Brain-Wide Map, gene expression from the Allen Gene Expression Atlas, the cell classes of the Allen Brain Cell Atlas and the cell classes of the Allen Brain Cell Atlas and the Lipid Brain Atlas of the mouse brain^62^ (Figure S4d–k). The features can be shown in coronal, sagittal and horizontal sections and, per region, in 3D; the distributions of selected regions can be compared (Figure S4a), and two regions can be compared across all features at once (Figure S4b,c). Every view is a link that can be shared, and the regional values and the images of the views can be downloaded. Users can also import their own datasets, which stay in their browser, and view them in the same coordinates. Like the reference atlases of gene expression and cell types, the website gives the field a common place to look up the electrical signature of a brain region and to compare it with the other modalities mapped at the same location. Next, we asked what it reveals about the brain’s electrophysiological organization.

### The predicted electrophysiological volume recapitulates anatomical structures

The predicted volume reflected the anatomical organization of the brain. We generated dense three-dimensional volumes of the 43 predicted features by querying the interpolation model at 50 *µ*m voxel resolution (the effective resolution, set by the context, is 200 *µ*m). To test whether these volumes reflect anatomy, we whitened the predicted features and projected the whitened feature vectors onto their first three principal components (PCs), which explained 37%, 24% and 15% of the variance. The three principal components were dominated by LFP spectral power, AP-band activity and waveform shape, respectively (Figure 3a). Next, we displayed the three PCs as a ternary colormap, which reproduced many subdivisions of the Allen CCF parcellation (Figure 3a, middle row). Moreover, we observed that the local gradient of the PCs, which marks where the electrophysiology changes most rapidly, outlined many anatomical boundaries (Figure 3a, bottom row).

**Figure 3.**
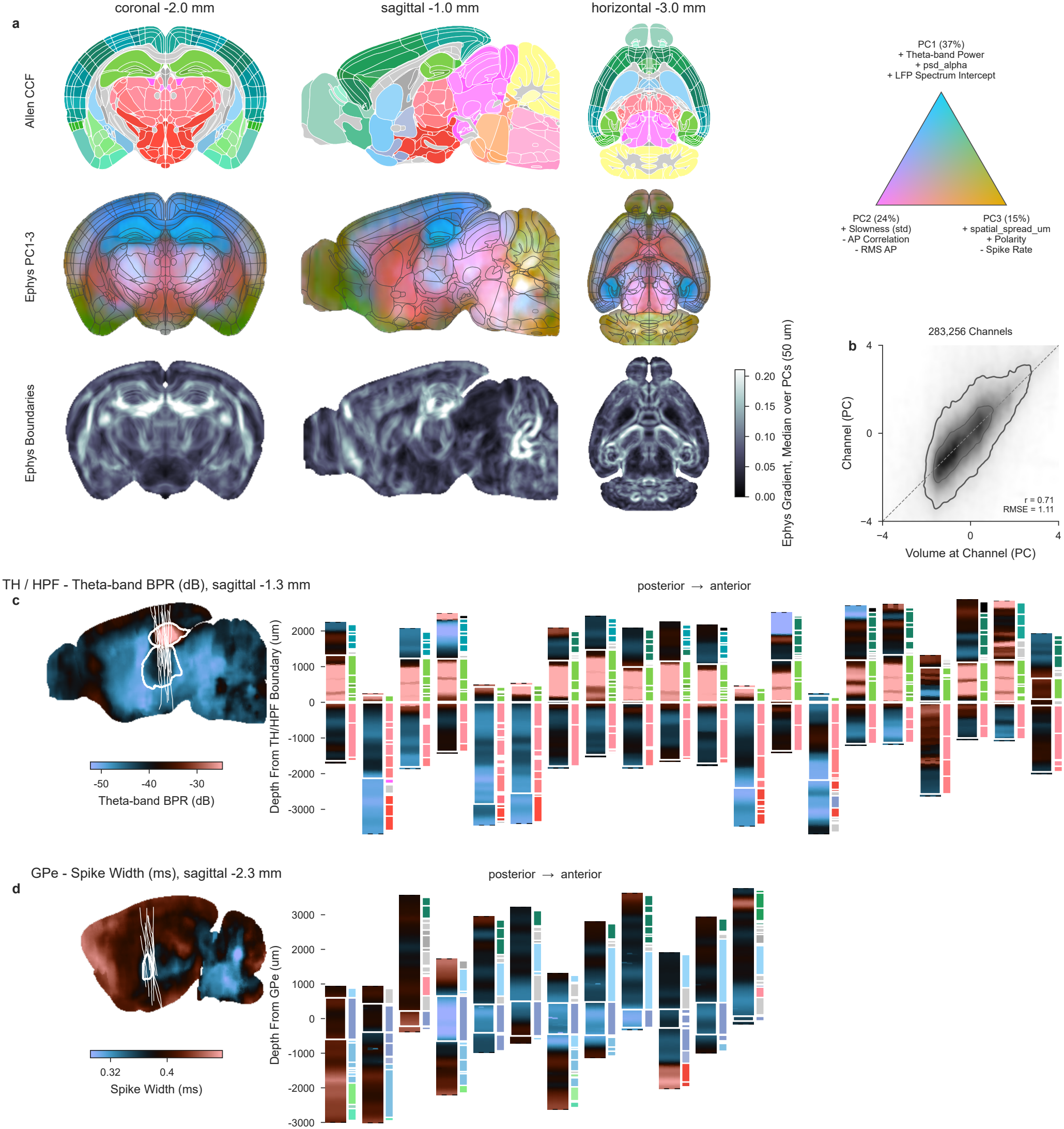
Volumetric representation of brain-wide electrophysiological recordings and anatomical structures. **(a)** Electrophysiology volumes, predicted by the channel-level model on a 50 µm grid. Top row: Allen CCF parcellation. Middle row: the first three principal components (PCs) of the whitened electrophysiological features, shown as a ternary colormap. The triangle key gives the mixing, with each vertex’s top three feature loadings and explained variance (PC1 37%, PC2 24%, PC3 15%). Bottom row: ephys boundaries, the median over the whitened PCs of their local gradient magnitude (per 50 µm), after Gaussian smoothing (σ = 2 voxels, 100 µm). **(b)** Cross plot of PC1–3 from 283,256 recording channels plotted against the same PCs of the volume at each channel’s location, with the three PCs pooled (density, square-root scale; contours enclose 50% and 90% of the points). Dashed line, identity; r = 0.71 and root-mean-square error 1.11, over the three PCs pooled. **(c, d)** Selected landmarks. Left: sagittal slice of a single feature volume with the trajectories of the probes overlaid. Right: channel features as recorded on the nearest probes, sorted from posterior to anterior, with Allen region labels alongside. **(c)** Theta-band bipolar referencing (BPR) power (dB relative to (A/m^2^)^2^/Hz), aligned to the TH/HPF boundary. **(d)** The spike width (ms), aligned to GPe.

The generated volume was consistent with the recordings: the PCs of the recorded channels and the PCs of the volume at the channel locations scattered around the identity line, with slopes of 0.97 to 1.03 and correlations of 0.88, 0.68 and 0.55 for PC1–3 (Figure 3b). These channels include the training recordings from which the volume is predicted, so this comparison measures the consistency of the volume with the data rather than its accuracy on held-out insertions (Figure S3a).

Beyond testing the anatomical agreement, the volumes can be used to discover electrophysiological landmarks: anatomical boundaries at which a recorded feature changes sharply and reproducibly, and which can therefore guide the localization of recording sites. We illustrate two such landmarks, each in a single feature of the predicted volume, and verified both landmarks on the recordings themselves: the channels of the probes nearest to each landmark, as recorded, aligned to the landmark and ordered from posterior to anterior (Figure 3c,d). The theta-band power of the bipolar re-referenced LFP was higher in the hippocampal formation than in the thalamus, with a sharp transition at their boundary on most probes (Figure 3c), in line with the prominent theta rhythm of the hippocampus^31^. Spike width was narrower in the external globus pallidus (GPe) than in the structures above and below the GPe (Figure 3d), consistent with the sustained high-frequency firing of pallidal neurons^63,64^. Two further region pairs show that such landmarks range from sharp to graded: spike width drops abruptly from the subiculum to the motor layers of the superior colliculus, whereas most features change only moderately from motor cortex to caudoputamen (Figure S5). Landmarks of this kind are visible on single probes, and the volume allows such landmarks to be searched for systematically; the alignment methods below use the full predicted feature vector in a similar manner.

### Single-neuron electrophysiology reveals anatomical organization and neuronal diversity

The channel-level atlas suits continuous signals such as the LFP and AP-band activity, but it cannot describe the diversity of individual neurons: a 200 *µ*m voxel can contain hundreds of neurons with markedly different electrophysiological properties, whose average may resemble none of them. Spike sorting separates extracellular activity into individual neurons (units), allowing us to characterize this diversity at the single-neuron level^48,65^. We therefore developed a complementary unit-level atlas that predicts, at any brain location, the distribution of electrophysiological phenotypes of single neurons (waveform, firing statistics and population coupling), rather than one average feature vector per location, as the channel-level atlas does. We assembled 101,135 quality-controlled spike-sorted units from 971 insertions (STAR Methods; Table S2) and characterized each by three complementary measurements: its mean spike waveform across 20 channels centered on its peak channel, normalized by its amplitude; its three-dimensional autocorrelogram (ACG), which captures firing statistics across different instantaneous firing rates^66^; and its population coupling, which measures the activity of neighboring units within 500 *µ*m around the neuron’s spikes, normalized by their mean firing rate^47,67^.

Single-neuron electrophysiological properties displayed clear anatomical organization alongside substantial within-region diversity. Waveform measurements such as spike width and the peak-to-trough ratio varied systematically throughout the brain (Figure 4a). For instance, neurons recorded in the isocortex and the hindbrain occupied distinct but overlapping regions of the feature space defined by these waveform properties: isocortical units were dominated by broad spikes (about 0.4–0.8 ms) with intermediate peak-to-trough ratios, whereas hindbrain units were predominantly narrow (*<*0.3 ms) with widely varying peak-to-trough ratios (Figure 4b). Within each region, however, the diversity was considerable: in the isocortex, the spike widths split into a narrow group (18% of the held-out isocortical units below 0.35 ms) and a broad one (Figure 4b, top), as expected from fast-spiking interneurons and pyramidal neurons^28,29^. The feature distribution at a location is therefore better described by a mixture of phenotypes than by an average phenotype.

**Figure 4.**
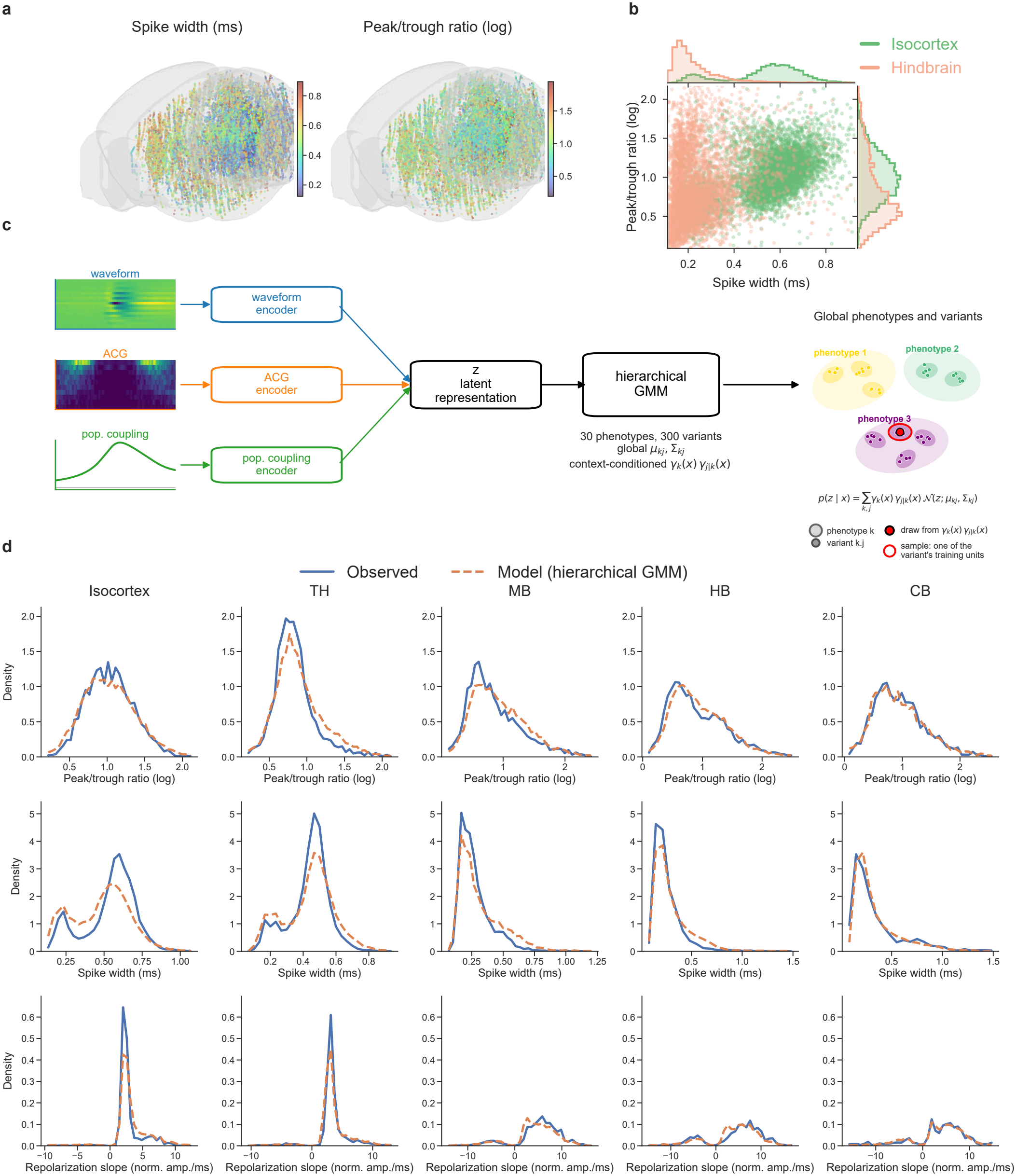
A generative unit-level atlas captures regional diversity in neuronal electrophysiological phenotypes. **(a)** Brain-wide spatial distributions of two waveform properties of spike-sorted neurons: spike width and peak-to-trough ratio (log). Each dot is one unit at its histologically reconstructed position. **(b)** Single units recorded in the isocortex (green) and the hindbrain (red) in the space of spike width and peak-to-trough ratio; top and right, the distribution of each property in each region. **(c)** Generative unit-level atlas. Left, the inputs of one training unit: its mean waveform on the 20 channels around the max amplitude channel; its three-dimensional autocorrelogram (ACG); and its population coupling, from −80 to 80 ms. Waveform, ACG and population-coupling encoders map each unit to a shared 60-dimensional embedding. A hierarchical Gaussian mixture model describes the embeddings by 30 phenotypes, each split into 10 variants (300 in total), with global means µ_kj_ and covariances Σ_kj_; the proportions of the phenotypes, γ_k_ (x), and of the variants within each phenotype, γ_j|k_ (x), are predicted from the molecular and cellular context at the query location x (a position in the brain). Right, illustration in two embedding dimensions: phenotypes (large ellipses) contain their variants (small ellipses); a draw from the model picks a variant with the weights at x (red) and returns one of its training units (members readout). **(d)** Observed and model-predicted distributions of interpretable waveform properties in five major brain structures. Rows show the peak-to-trough ratio (log), spike width and repolarization slope (in normalized amplitude per ms); columns show isocortex, thalamus (TH), midbrain (MB), hindbrain (HB) and cerebellum (CB). Solid lines denote held-out test units; dashed lines denote units drawn from the model (hierarchical GMM with the members readout) at the positions of the same held-out units.

### A generative atlas predicts the distribution of neuronal phenotypes across the brain

To model this diversity, we developed a generative model that predicts a probability distribution over neuronal phenotypes at any brain location (Figure 4c). The model operates in three steps. First, three autoencoders compress the waveform, the ACG and the population coupling of each unit into 20-dimensional codes, which are concatenated into a 60-dimensional embedding, as in recent cell-type classifiers^43,66,68^. The codes retained most of the variance of the waveforms, ACGs and population coupling of held-out neurons (84%, 96% and 99.6%; Figure S6a; Table S4), and variance and covariance penalties^69^ kept all their dimensions in use without changing the performance of the model (STAR Methods).

Second, a hierarchical Gaussian mixture describes the embeddings of the training units by 30 electrophysiological phenotypes, each divided into 10 variants (300 variants in total). The means and covariances of the phenotypes and their variants are shared across the brain, whereas their proportions depend on the location *x*. Small neural networks predict, from the molecular and cellular context at *x* (the representation used by the channel-level model), the proportion of each phenotype, *γ_k_* (*x*), and how this proportion divides among the variants of the phenotype, *γ_j|k_* (*x*), as in a mixture of experts with a context-dependent gate^70,71^. Several phenotypes therefore coexist at one location, rather than collapsing into a single mean prediction (Figure 4c).

The two levels play complementary roles. The phenotypes are defined by electrophysiology, not by location: some are confined to one structure, such as the three recorded mostly in the thalamus (Figure 5a), whereas others are found throughout the brain. The variants capture how the neurons of a phenotype differ between regions. Phenotype T8, for example, the largest (about 9% of the training units), groups neurons that are weakly coupled to the surrounding population and is recorded in most brain structures. This phenotype’s neurons have broad spikes in the isocortex (median spike width 0.60 ms) and narrower ones in the midbrain and hindbrain (0.30 and 0.27 ms), and four broad-spiking variants make up 77% of its held-out neurons in the isocortex but only 11% in the midbrain. The phenotypes provide an interpretable level for comparison with transcriptomic and ground-truth cell types (Figure 5), whereas the variants model the density of the embeddings (STAR Methods).

**Figure 5.**
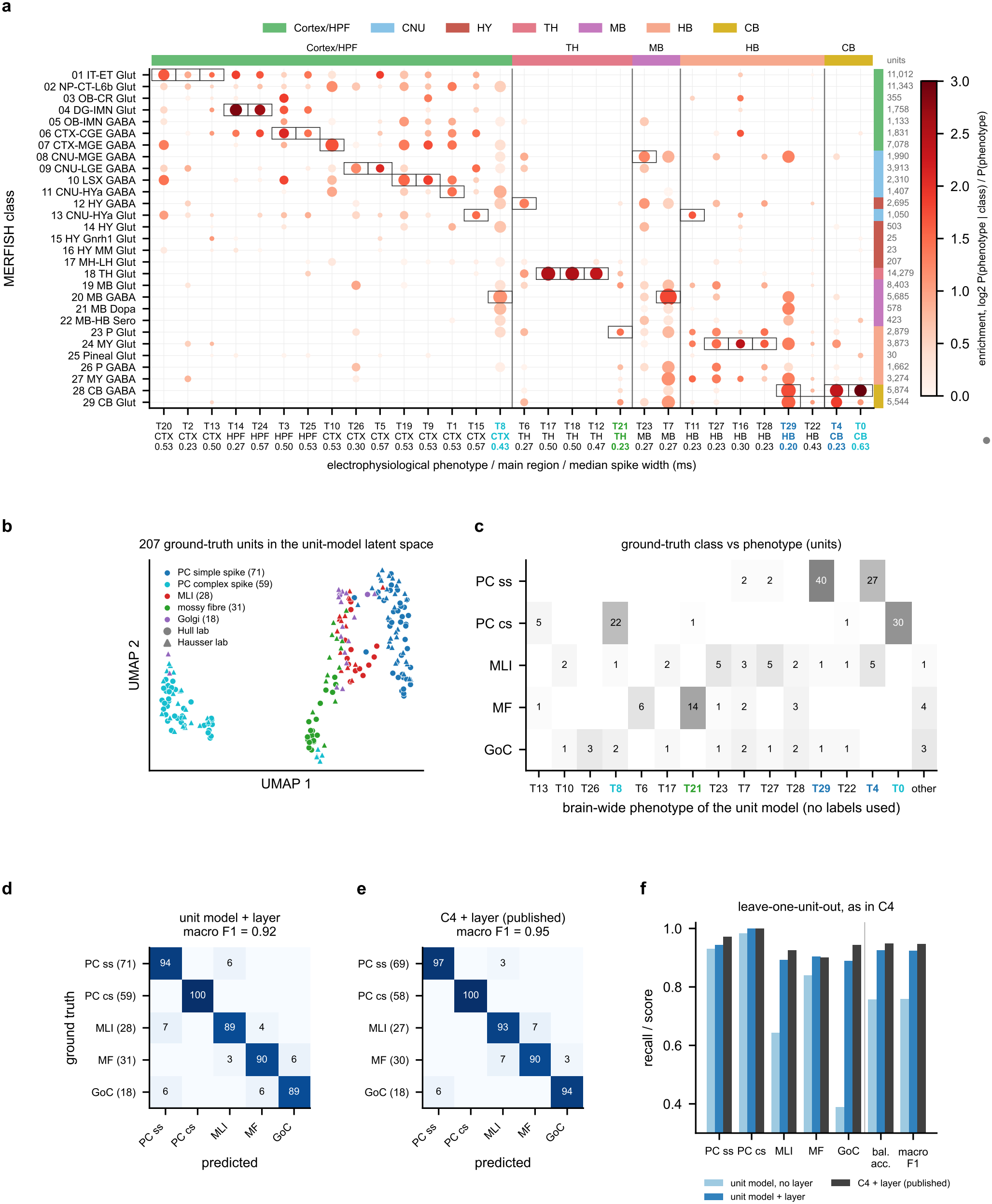
Electrophysiological phenotypes relate to transcriptomic classes and identify ground-truth cerebellar neurons. **(a)** Correspondence between the 29 neuronal cell classes (rows; right, brain division and number of assigned units) and the 30 electrophysiological phenotypes (T0–T29) of the unit-level model. Columns are grouped by the brain region holding most of each phenotype’s units; labels give each phenotype’s median spike width (ms). Bubble area denotes P(phenotype | class); color denotes log_2_ enrichment over the phenotype’s brain-wide frequency (enriched cells only); boxes denote each phenotype’s best-matching class. Each unit’s class was inferred from the Allen Brain Cell Atlas composition and its phenotype, using a latent-class model fitted to the training units. Colored phenotype labels mark the phenotypes that capture at least 25% of a ground-truth class in (c). **(b)** UMAP of 207 ground-truth cerebellar units from the C4 database ^66^: Purkinje-cell simple (PkC ss) and complex (PkC cs) spikes identified by their cross-correlograms, and optogenetically tagged molecular-layer interneurons (MLI), mossy fibers (MF) and Golgi cells (GoC). Circles, Hull lab; triangles, Häusser lab. Units are embedded with the pretrained waveform and ACG encoders of the unit-level model, without retraining. **(c)** Number of ground-truth units of each class assigned to each phenotype: the most likely phenotype of the model, marginalized over the population-coupling dimensions. Phenotypes with fewer than 3 units are pooled under “other”. **(d)** Confusion matrix (% of each class; n in parentheses) of a class-balanced logistic regression on the model embeddings plus the cerebellar layer, leave-one-unit-out, as in C4. **(e)** Published C4 confusion matrix (Beau et al. ^66^, *Fig. 5E*; with layer, no confidence threshold); macro F1 computed from the published values. The published matrix covers 202 units, five fewer than the 207 of (d), so its class sizes (n) differ slightly. **(f)** Per-class recall, balanced accuracy and macro F1 (leave-one-unit-out) for the unit-level model without layer, with layer, and for C4.

Third, to generate realistic neurons at a given location, we sampled from recorded neurons rather than decoding synthetic embeddings. Although the Gaussian mixture models the distribution of embeddings, decoding samples from this distribution does not guarantee realistic waveforms, autocorrelograms or population coupling. Instead, we represented each variant by its training neurons pooled across the brain, weighted by their probability of belonging to that variant (Figure 4c, right; STAR Methods). To sample a neuron at *x*, the model draws a variant with its predicted local proportion and then one of its recorded members. The sampled neurons therefore keep the joint properties of real neurons, while their relative abundance varies across the brain. This sampling scheme assumes that the recorded neurons represent the diversity within each variant, so that regional differences are captured by the proportions of the variants rather than by new phenotypes.

Conditioning the proportions on the molecular and cellular context made the embeddings of held-out neurons about 1.9 times as likely, on average, as the same mixture with brain-wide proportions (20,205 units on 198 held-out insertions; STAR Methods). Neurons sampled from the predicted distributions at the positions of held-out units also reproduced the region-dependent distributions of the peak-to-trough ratio, spike width and repolarization slope in the major brain structures (Figure 4d), including the bimodal spike-width distribution of the cortex^28,29^, although the density model was not trained on these features. The model therefore captures not only the average differences between regions but also the variation within each region. Scored on the waveform features recorded in the 200 *µ*m voxel of each held-out neuron, the predicted distributions outperformed Gaussians fitted per Cosmos or Beryl region and outperformed or matched a spatial kernel density estimate (Figure S6c; Table S5; STAR Methods).

### Electrophysiological phenotypes relate to transcriptomic classes and identify ground-truth cerebellar neurons

Next, we tested whether the electrophysiological phenotypes correspond to transcriptomically defined cell classes. The class of a recorded neuron is unknown, but the cellular atlas provides the proportions of these classes at the neuron’s location. We therefore inferred the correspondence between classes and electrophysiological phenotypes from their spatial co-variation across the brain, while accounting for differences in recording yield between classes (STAR Methods). Inferring the correspondence from spatial co-variation allowed a class to have several phenotypes, for example, a cortical class containing both narrow- and broad-spiking neurons, and a phenotype to be shared by neurons from several classes.

The correspondence was sparse: most phenotypes were enriched in the transcriptomic classes of a single brain division. We fitted the profiles of the 29 neuronal classes (non-neuronal classes were omitted) over the 30 phenotypes and summarized the profiles as a class-by-phenotype matrix (Figure 5a): each entry shows the fraction of the class’s neurons that display a certain phenotype and how much more frequent the phenotype is in the class than brain-wide (its enrichment). With the phenotypes grouped by the region holding most of their units, the matrix is close to block diagonal. For example, the thalamic glutamatergic class was concentrated in three phenotypes recorded mostly in the thalamus (T17, T18 and T12), the dentate-gyrus class in two hippocampal phenotypes (T14 and T24), and the cerebellar GABAergic class in the two cerebellar phenotypes, a narrow-spiking one (T4, median spike width 0.23 ms) and a broad-spiking one (T0, 0.63 ms), and in a narrow-spiking phenotype recorded in the hindbrain and the cerebellum (T29, 0.20 ms). The cerebellar glutamatergic class, in contrast, did not match the broad-spiking cerebellar phenotype: it shared the two narrow-spiking phenotypes, and its third phenotype was recorded mostly in the midbrain (T7). Distinct phenotypes can also coexist within the same anatomical region. In the cerebellum, for example, phenotypes distinguished by spike width were associated with the same broad transcriptomic class of GABAergic neurons.

The unit-level representation also distinguished ground-truth cerebellar cell types. To test whether the phenotypes capture cell identity, we embedded ground-truth cerebellar neurons from the C4 database^66^: 207 units recorded in two laboratories, whose identity was established by optogenetic tagging (molecular-layer interneurons, Golgi cells and mossy fibers) or by the complex-spike pause of Purkinje cells (simple and complex spikes). The units were embedded with the pretrained waveform and ACG encoders of the unit-level model, without retraining (STAR Methods). The ground-truth classes formed largely separate groups in this embedding (Figure 5b), and each class fell mostly into a few of the phenotypes learned from the IBL recordings without labels (Figure 5c). For example, 67 of the 71 Purkinje-cell simple spikes fell into the two narrow-spiking phenotypes matched above to the cerebellar GABAergic class to which Purkinje cells belong (40 into T29 and 27 into T4), and the complex spikes fell mostly (30 of 59) into the broad-spiking cerebellar phenotype T0 and partly (22 of 59) into T8, the largest phenotype, recorded mostly outside the cerebellum.

A class-balanced logistic regression on the embedding and the cerebellar layer, evaluated as in C4 by leave-one-unit-out cross-validation, classified the five cell types with an accuracy of 94.2%, a balanced accuracy of 92.6% and a macro F1 score of 0.92 (Figure 5d,f). The logistic regression performed nearly as well as the C4 classifier, which was designed for this task (accuracy 96.0%, balanced accuracy 94.8% and macro F1 0.95 on the C4 ground-truth units; Figure 5e). The unit-level representation, learned brain-wide without cell-type labels, therefore captures the electrophysiological signatures that distinguish cerebellar cell types.

### Atlas-guided alignment automates probe localization along histological tracks

Accurate probe localization is a critical step in large-scale extracellular electrophysiology experiments, and it usually ends with a manual alignment of the recording to the histology. A common workflow combines fluorescent labeling of the probe track with post hoc histological reconstruction and registration to an anatomical reference atlas^20,46^. Histology constrains the three-dimensional trajectory of the probe, but the correspondence between recording channels and positions along that trajectory must still be determined, since the endpoint of the trajectory is often unclear, and since individual brains may be smaller or larger in scale than the reference atlas. This alignment is completed manually by comparing recorded electrophysiological signatures with expected anatomical landmarks, making the procedure dependent on expert interpretation. During manual alignment, researchers check that their recordings exhibit the expected electrophysiological features of the targeted brain regions, using a limited subset of features known from the literature or from their experience.

Using ElectRA, we developed an alignment method to improve and automate this process. Given a reconstructed histological trace, the channel-level interpolation model predicts the expected electrophysiological feature vector continuously along the trace (Figure 6a). The recorded probe can then be shifted and locally warped along this predicted profile to determine the alignment that produces the strongest agreement between recorded and expected electrical signatures. We formalized this comparison using a pairwise cost matrix between recorded channels and candidate positions along the histological trace. Each matrix element represents the squared Euclidean distance between the standardized recorded feature vector and that predicted by the atlas at a candidate location. Dynamic time warping (DTW)^72^ then identifies a low-cost monotonic path through this matrix, allowing moderate local stretching or compression while preserving channel order (Figure 6b).

**Figure 6.**
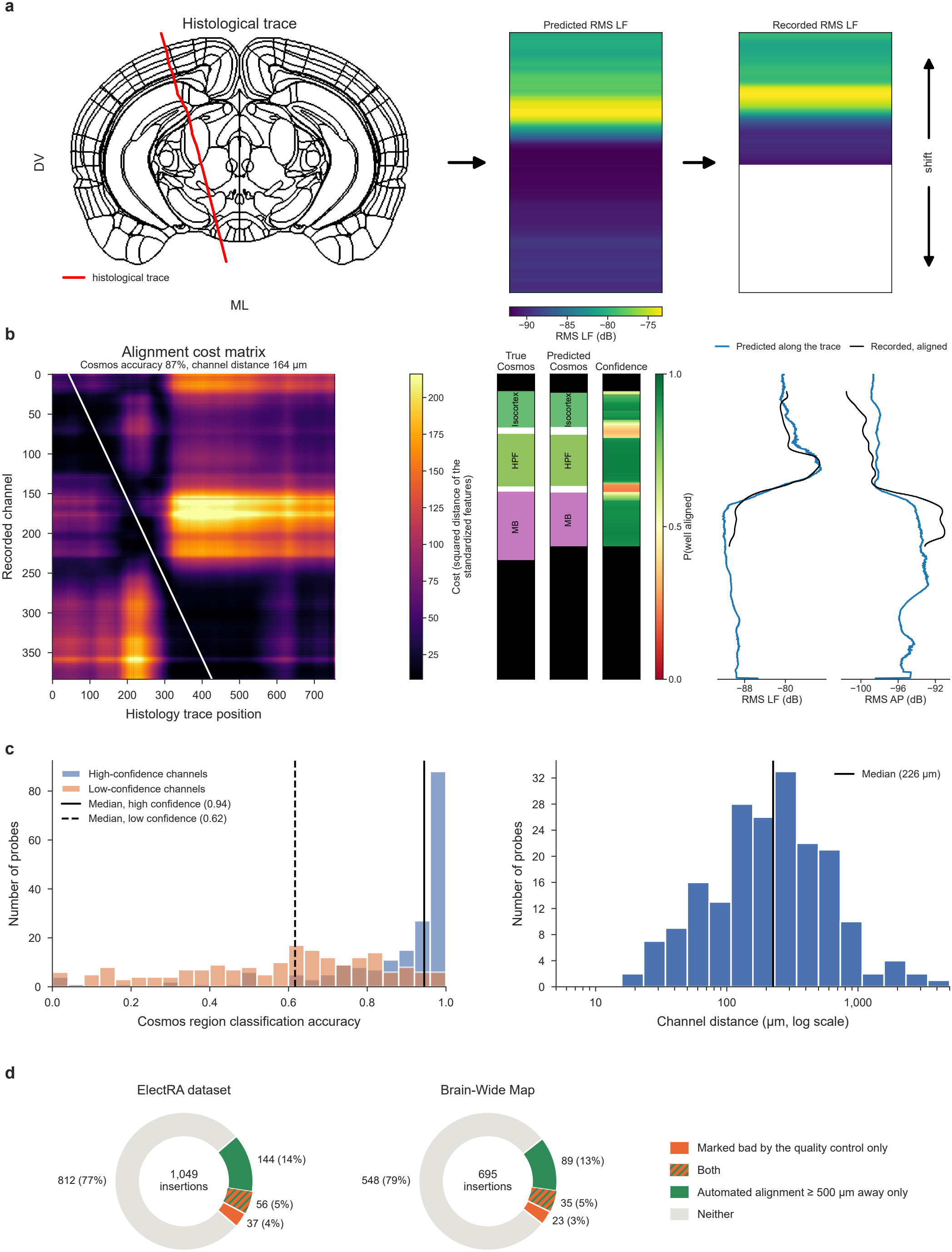
Atlas-guided automated alignment of electrophysiological recordings to histological probe tracks. **(a)** Alignment concept. The channel-level interpolation model predicts the expected electrophysiological profile along the reconstructed histological trajectory (the registered probe track, extended from the top of the atlas to below the brain, as in the IBL alignment GUI). The example shows predicted and recorded RMS LF signals (shared color scale, in dB); the recorded probe is translated and warped along the predicted trace to identify the best correspondence. **(b)** Example automated alignment. Left, the cost matrix between recorded channels (rows) and positions along the histological trace (columns): the squared distance between the standardized recorded and predicted feature vectors, with the dynamic-time-warping path (white). Right, along the same trace positions (rows, from the brain surface down): the Cosmos regions of the manually aligned (true) and of the automatically aligned (predicted) channels, each over its probe extent; the confidence of each aligned channel, the probability of being well aligned given by the alignment-confidence model; and the RMS LF and RMS AP recorded on the aligned channels (black) and predicted by the atlas along the entire trace (blue). **(c)** Performance across all held-out test probes, each aligned along its reconstructed histological track. Alignment quality is summarized by per-probe Cosmos-region agreement and channel distance (the median distance of the probe’s channels from their manually aligned positions); confidence-stratified Cosmos accuracy compares channels classified as high-confidence and low-confidence (suspicious) by the alignment-confidence model. Vertical lines, medians: left, solid for the high-confidence and dashed for the low-confidence channels; right, the channel distance of every probe, on a logarithmic axis. **(d)** The insertions that the quality control of this study marks bad (level L3, any test; orange; Figure S1), those that the automated alignment of the whole dataset places 500 µm or more from their recorded positions (green), both (hatched) and neither (gray): left, all 1,049 insertions of the release; right, the 695 that belong to the Brain-Wide Map release. Of the 124 Brain-Wide Map insertions placed 500 µm or more from their recorded positions, at least one of the two checks of the misplacement estimate (the fit of the quality control and the micromanipulator depth) favors the automated position for 70. These 70 are 10% of all 695 Brain-Wide Map insertions (STAR Methods, Dataset-wide alignment).

An example held-out insertion shows how the alignment works (Figure 6b): the dynamic-time-warping path followed a valley of low cost through the cost matrix, and the automatically aligned channels traverse the same sequence of Cosmos regions as the manually aligned ones (isocortex, hippocampal formation, and midbrain). The recorded RMS LF and RMS AP followed the profiles that the atlas predicted along the trace at the aligned positions, such as the drop of the LF power from the hippocampal formation to the midbrain (Figure 6b).

### Alignment accuracy and confidence on held-out insertions

The automatic alignment placed most channels of held-out insertions in the same brain divisions as their manual alignment. On the 196 held-out test insertions, compared with their manual alignments, the median Cosmos-region accuracy was 84%, the median Beryl-region accuracy 66% and the median channel distance (the median distance of an insertion’s channels from their manually aligned positions) 226 *µ*m (Figure 6c). Of the 10 insertions aligned more than 1 mm from their manual alignment, 4 were failures of the automated alignment: their manual alignments matched the insertion depth recorded by the micromanipulator and fit the recording better, and for 2 of these 4 insertions the automated alignment had moved the probe up, placing 29 and 42% of the channels above the brain surface. For the other 6, the manual alignment itself is in doubt (STAR Methods, Dataset-wide alignment).

Because some parts of an alignment are more ambiguous than others, we also trained a confidence model to identify the channels whose alignment is reliable. The confidence model learned what a misalignment looks like from manually aligned training probes that had been displaced by known amounts (STAR Methods). The high-confidence channels, those more likely to be well aligned than not (66% of the test channels), reached a median Beryl accuracy of 72% and a median Cosmos accuracy of 94%, compared with 50% and 62% for the low-confidence channels (Figure 6c). The confidence estimate therefore indicates which parts of an automatically aligned probe can be trusted. Most of the remaining disagreement concerned where the region boundaries lie. As in the example insertion (Figure 6b), most low-confidence channels lay near region boundaries, where a small shift changes the region: 71% of the low-confidence channels, and 70% of the channels assigned to the wrong Cosmos region, were within 100 *µ*m of a Cosmos boundary. Ultimately, on the channels more than 100 *µ*m from any Cosmos boundary the median Cosmos accuracy was 97%.

Adding the likelihood of the spike-sorted units under the unit-level model to the alignment cost modestly improved the alignment (median channel distance 190 vs 226 *µ*m; 95% confidence interval of the difference −64 to −2 *µ*m; Figure S7; STAR Methods, Unit-level evidence). Aligning with the units alone, without the channel-level features, was about as accurate as aligning with the channel-level features alone (median channel distance 216 vs 226 *µ*m on the 195 test insertions with spike-sorted units; STAR Methods), suggesting that along a histological track the units and the channel-level features carry largely overlapping information about where each channel lies.

### Detecting and correcting misaligned probe annotations

The automated alignment disagreed most with the insertions that the quality control had marked bad. Across all 1,049 insertions in our dataset, the automated alignment agreed much less with the recorded positions (the manually aligned positions of the release) of the 93 insertions marked bad by our quality control than with those of the other insertions (median channel distance 656 vs 175 *µ*m, a difference of 481 *µ*m with a 95% confidence interval of 343 to 633 *µ*m; Figure S8), as expected if many of their recordings or channel positions are in error.

A disagreement with the manual alignment was not always a failure of the automated alignment: in some insertions, the manual alignment itself may have been incorrect. In the example of Figure S9, the recorded electrical signatures matched the atlas predictions at the automatically aligned positions but not at the manually assigned ones. Moreover, the automated alignment agreed with the insertion depth recorded by the micromanipulator, whereas the manual alignment did not. Together, these observations suggest an error in the manual annotation rather than in the reconstructed histological track (the insertion was marked bad by our quality control and was therefore excluded from atlas training).

The same pattern held across the dataset. To measure how well a recording matches a set of channel positions, we used the fit of the quality control: the correlation, along the probe, between the recorded features and the profiles that other insertions show in the regions crossed, averaged over features (median 0.36 at the recorded positions; STAR Methods, Automatic quality control). For the 200 of the 1,049 insertions that the automated alignment placed 500 *µ*m or more from their recorded positions (19%; Figure 6d), moving the channels to the automatically aligned positions raised the correlation coefficient by a median of 0.06 (a sixth of the typical fit), against 0.01 for the other 849 insertions (Figure S8g). The gain was largest for the 33 of the 200 insertions that the quality control marks bad for their channel positions (0.26, almost three quarters of the typical correlation), and smallest for the held-out insertions that pass the quality control (0.03), among which most large disagreements are failures of the automated alignment.

A disagreement of 500 *µ*m or more marks a candidate misplacement rather than proof of one, because the automated alignment can itself be wrong. To tell a misplaced recording from a failed automated alignment, we used two checks that do not depend on the atlas model. First, the fit of the quality control: moving the channels to the automatically aligned positions should raise its correlation coefficient by more than 0.19 (more than half the typical fit of 0.36), a gain exceeded by only 5% of the held-out insertions that pass the quality control. Second, the insertion depth that the micromanipulator recorded during the experiment, a mechanical measurement that does not involve the recordings: the tip of the automatically aligned probe should lie closer to that depth than the tip of the manually aligned probe, by at least 300 *µ*m. At least one check favored the automated position for 110 of the 200 candidates (10% of all 1,049 insertions; Brain-Wide Map insertions in Figure 6d). Misplacements of 500 *µ*m or more therefore affect roughly 10% of the insertions, and for these insertions the automated alignment provides a candidate correction.

Smaller misplacements are probably more common but harder to identify one insertion at a time. Below 500 *µ*m, a disagreement is within the range of the errors of the automated alignment (median channel distance 226 *µ*m on the test insertions), and the quality control marks only 20% of insertions shifted by 500 *µ*m (Figure S1d). Taken together, however, the insertions that the automated alignment placed 250 to 500 *µ*m away carry a signal: the same two checks favored the automated position for 77 of these 238 insertions.

The quality control and the automated alignment flag partly different insertions (Figure 6d). The quality control, introduced in this study (STAR Methods, Automatic quality control), marked 93 of the 1,049 insertions (9%; Brain-Wide Map insertions in Figure 6d); 50 of the 93 insertions failed a test of their channel positions, and the automated alignment placed the channels of these 50 insertions a median of 829 *µ*m from their recorded positions. Of the 200 insertions that the automated alignment placed 500 *µ*m or more from their recorded positions, 56 were also marked bad by the quality control (hatched in Figure 6d) and 144 were flagged by the automated alignment alone. The two procedures therefore complement each other: the quality control marks recordings that are unusual for their regions, fit another position better, or have many dead or noisy channels, whereas the automated alignment proposes a corrected position for each insertion.

The curation of the Brain-Wide Map release relied on manual review of the alignments and of the recording quality^24^, without a comparison of each insertion with the other insertions recorded in the same brain regions; the Brain-Wide Map insertions that our quality control marks bad (58; Figure 6d) therefore remain in that release, as do the manual alignments of the 70 Brain-Wide Map insertions with a supported misplacement.

### The atlas localizes probes from their electrophysiology alone

Histology-based alignment still depends on recovering the probe track after the experiment, a process that can be labor-intensive, costly, and prone to reconstruction errors. We therefore asked whether the atlas could localize probes without histology, accepting a trade-off between experimental complexity and localization accuracy. Such an approach could provide useful localization when histology is unavailable or ambiguous and could ultimately enable real-time estimates of probe position during an experiment.

The localization compares the recorded probe with the atlas predictions throughout the brain. Single stretches of a probe are ambiguous, because similar electrophysiological signatures occur in several brain regions (Figure 7a), but the sequence of signatures along a physically plausible probe is far more constraining. We therefore averaged the recorded features in 100 *µ*m depth bins along the probe, which reduces the noise of single channels, scored each bin against the atlas predictions at every candidate position, with a likelihood that limits the influence of bins the atlas predicts poorly, and searched for the probe trajectory that best explains all bins jointly. The search starts from the planned trajectory of the insertion and penalizes large deviations from the planned trajectory (STAR Methods).

**Figure 7.**
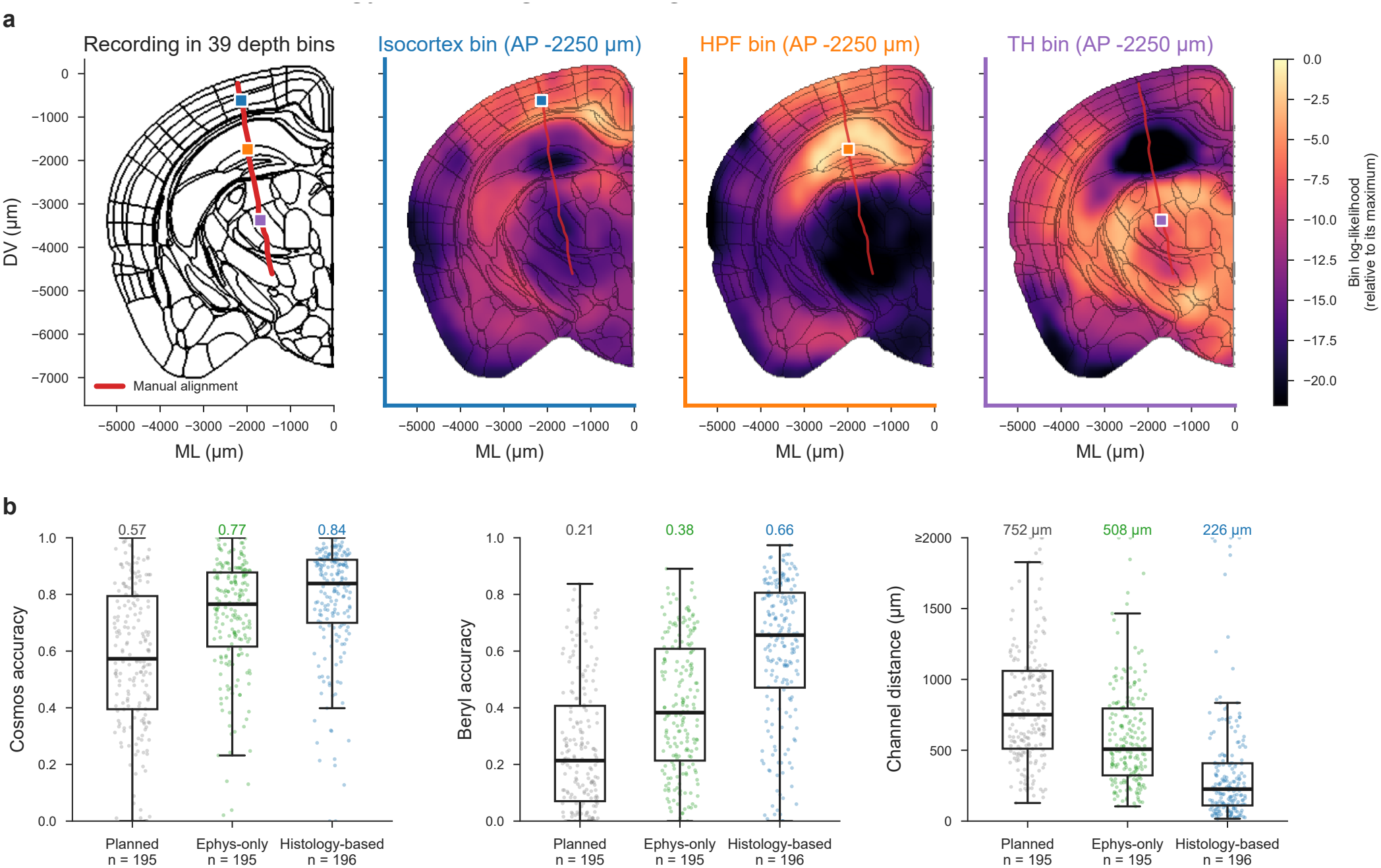
Electrophysiology-only probe localization. **(a)** An example held-out insertion through the isocortex, the hippocampal formation (HPF) and the thalamus (TH). Left, the manually aligned probe (red) on a coronal section; its recorded channel features are averaged in 100 µm depth bins, of which one in each of the three regions is marked. Right, the Student-t log-likelihood of each marked bin over the 200 µm atlas grid in the coronal plane of the bin, relative to the bin’s maximum over the brain (interpolated between grid voxels and smoothed with a 75 µm Gaussian for display; black lines, region boundaries; red, the manually aligned probe). A single bin matches several brain regions; the localization searches for the trajectory that best explains all bins jointly, starting from and constrained by the planned trajectory (STAR Methods). Of the held-out insertions through these three regions, the example is the one whose ephys-only Cosmos accuracy (73%) and channel distance (717 µm) are closest to the medians. **(b)** Per-insertion Cosmos accuracy, Beryl accuracy and channel distance to the manual alignment of the planned trajectory and the ephys-only localization, on the 195 held-out test insertions with a usable planned trajectory, and of the histology-based alignment along the reconstructed histological track (channel-level cost), on all 196 (numbers below the labels). Points, insertions; boxes, medians and quartiles; whiskers, 1.5 times the interquartile range; numbers above, medians; distances above 2 mm are drawn at 2 mm. On all three measures, the ephys-only localization is closer to the manual alignment than the plan and farther than the histology-based alignment (95% bootstrap confidence intervals of the differences of the medians exclude zero; STAR Methods).

The electrophysiology brought most probes closer to their manual alignment than their planned trajectory. We measured how much the electrophysiology adds to what is known about a probe’s position before any histology: its planned trajectory, the stereotaxic target and angles chosen before the experiment. On the 195 held-out test insertions with a usable plan, the ephys-only localization brought three quarters of the insertions closer to their manual alignment than the plan. The localization raised the median Cosmos accuracy from 57% to 77% and the median Beryl accuracy from 21% to 38%, and reduced the median channel distance from 752 to 508 *µ*m (Figure 7b; STAR Methods); on its high-confidence channels, the median Cosmos accuracy reached 93%. Ephys-only localization therefore provides a histology-free estimate of probe location that can guide or check the histological reconstruction, and a starting point for insertions whose histology is missing or damaged.

## DISCUSSION

Systematic reference atlases have transformed neuroscience by providing common coordinate systems for gene expression, cellular composition, morphology, and connectivity^6,11,12,16,20^. Here, we present a brain-wide electrophysiological atlas, the Electrophysiological Reference Atlas (ElectRA), providing a complementary functional reference describing how extracellular electrophysiological signatures vary throughout the adult mouse brain. By integrating hundreds of Neuropixels recordings, including 289 recordings not previously published, with molecular and cellular reference atlases, we generated dense predictions of electrophysiological properties across the entire brain despite the inherently sparse sampling of extracellular recordings. The resulting volume recapitulates anatomical structures and reveals electrophysiological landmarks at region boundaries.

Beyond serving as a descriptive resource, the atlas provides a framework for interpreting electrophysiological recordings. We demonstrate applications including characterization of neuronal diversity, identification of cell types, and automatic localization of recording sites. The latter builds on a history of electrophysiologists painstakingly learning distinctive features of individual brain regions. Extending prior demonstrations that electrophysiological signatures alone contain sufficient information to classify certain brain regions^42,43,66,73^, our automatic brain-wide localization will substantially reduce manual effort during post hoc localization, reveal errors in existing alignments, and localize probes approximately even without histology.

ElectRA also provides a bridge between functional electrophysiology and anatomy. Conditioning interpolation on molecular and cellular context consistently improved predictive performance over spatial interpolation alone, suggesting that much of the spatial organization of extracellular physiology reflects underlying molecular and cellular architecture. At the level of single neurons, the unit-level model captured this relationship explicitly: the molecular and cellular context at a location set the proportions of a fixed, hierarchically organized set of electrophysiological phenotypes, each represented by recorded neurons from across the brain. Although these phenotypes are learned without cell-type labels, the phenotypes relate to transcriptomic cell classes and distinguish ground-truth cerebellar cell types as well as a classifier designed for this task^66^. Datasets with Patch-seq^40,41^ or opto-tagging^74^ to identify cell types of electrophysiologically recorded neurons would allow testing the correspondence between extracellular signatures and transcriptomic identity directly. Future work may exploit this relationship to better understand how genetic programs shape electrophysiological diversity across brain regions.

ElectRA describes a defined and deliberately standardized setting: healthy adult mice recorded with Neuropixels 1.0 probes after training on a decision-making task, with common surgical, recording and processing procedures^24,75^. This standardization ensured reproducibility^37^ and therefore facilitated pooling these recordings into one reference. Accordingly, the atlas already combines data collected at different rigs, by different experimenters, and from different animals in 12 laboratories. While the atlas reproduces canonical electrophysiological signatures known from the literature (Figure 3), and the unit-level encoders, trained only on IBL recordings, distinguished cerebellar cell types recorded for a different study (Figure 5), we have not yet tested whether the atlas’s feature predictions or ability to localize recordings hold for data collected outside the IBL. Nevertheless, because the atlas operates on features computed directly from raw data, recordings from other laboratories and mouse cohorts can be added as they become available, and the released pipeline already computes the same features from Neuropixels 2.0 recordings^33^, so the atlas can grow to include newer probes as such recordings accumulate. The atlas has several other limitations. The spatial resolution of the predictions is bounded by the 200 *µ*m resolution of the molecular and cellular context volumes, and the predictions are least certain where few recordings exist, although this is where the context gave the largest gain over spatial smoothing (Figure S3e,f). The unit-level model shares its phenotypes and variants across the brain, which makes them comparable between regions; variation within a variant that depends on location is not modeled and is a promising direction for future models. The training positions come from manual alignments, so residual errors of a few hundred micrometers, which the quality control detects only rarely (Figure S1d), may reflect errors in the training data.

Finally, ElectRA establishes a foundation for future brain-wide electrophysiological resources. As larger public datasets become available, the atlas can be continually refined and extended. For developmental, aging, and disease models, the current atlas provides the healthy adult baseline against which changes can be measured. We anticipate that ElectRA will become a common reference for interpreting extracellular recordings and for integrating electrophysiology with the growing ecosystem of molecular, cellular, and anatomical brain atlases.

## RESOURCE AVAILABILITY

### Lead contact

Further information and requests for resources should be directed to and will be fulfilled by the lead contact, Alon Saguy.

### Materials availability

This study did not generate new materials.

### Data and code availability

- This paper analyzes existing, publicly available data: the Neuropixels recordings and probe alignments of the Brain-Wide Map and repeated-site data releases of the International Brain Laboratory^37,76^, the Allen Gene Expression Atlas^6,7^, the Allen Brain Cell Atlas^11,12^, the Lipid Brain Atlas^62,77^ (CC-BY 4.0; shown on the website only), and the C4 ground-truth database^66^. The access links are listed in the key resources table.
- The electrophysiological features and channel positions of all 1,049 insertions, including the 289 that have not been published before (STAR Methods, Datasets), the spike-sorted units and the predicted electrophysiological volumes are publicly available in the IBL bucket of the Registry of Open Data on AWS (https://registry.opendata.aws/ibl-brain-wide-map/, folder `aggregates/atlas`), from which `ibleatools` downloads them.
- The trained models (version 1.0.0, Hugging Face Hub commits e9f50250 and 257deec1, with their data splits) are publicly available on the Hugging Face Hub; accession links are listed in the key resources table.
- All original code is publicly available on GitHub (accession links in the key resources table): the model, alignment and localization code in `ibleatools` ^78^, the atlas utilities in `iblatlas` ^79^, the alignment interface in `ibl-alignment-gui` ^80^, and the training, evaluation and figure scripts in `paper-ephys-atlas` ^81^. The releases of `ibleatools`, `iblatlas` and `paper-ephys-atlas` used here are archived at Zenodo. The automatic quality control of the insertions is part of `ibleatools` (`ephysatlas.qc`), and its labels of the release are provided as `ephysatlas.fixtures.pid_qc_filter`.
- Any additional information required to reanalyze the data reported in this paper is available from the lead contact upon request.

## ACKNOWLEDGMENTS

This work was supported by grants from the Wellcome Trust (209558 and 216324; PRF 201225 and 224688), the Simons Collaboration on the Global Brain (552341 and NC-GB-IBL-00002672-16), the Simons Foundation (SFI-AN-NCSCN-00007276-10), the National Institutes of Health (NIH U19NS123716 and R00NS128075), the National Science Foundation and DoD OUSD (R&E) under Cooperative Agreement PHY-2229929 (the NSF AI Institute for Artificial and Natural Intelligence), the Gatsby Charitable Foundation (GAT3708), the European Research Council (AdG 695709), the Alfred P. Sloan Foundation (Sloan Research Fellowship), the Brain & Behavior Research Foundation (NARSAD Young Investigator Grant) and Protocol Labs Neuro.

## AUTHOR CONTRIBUTIONS

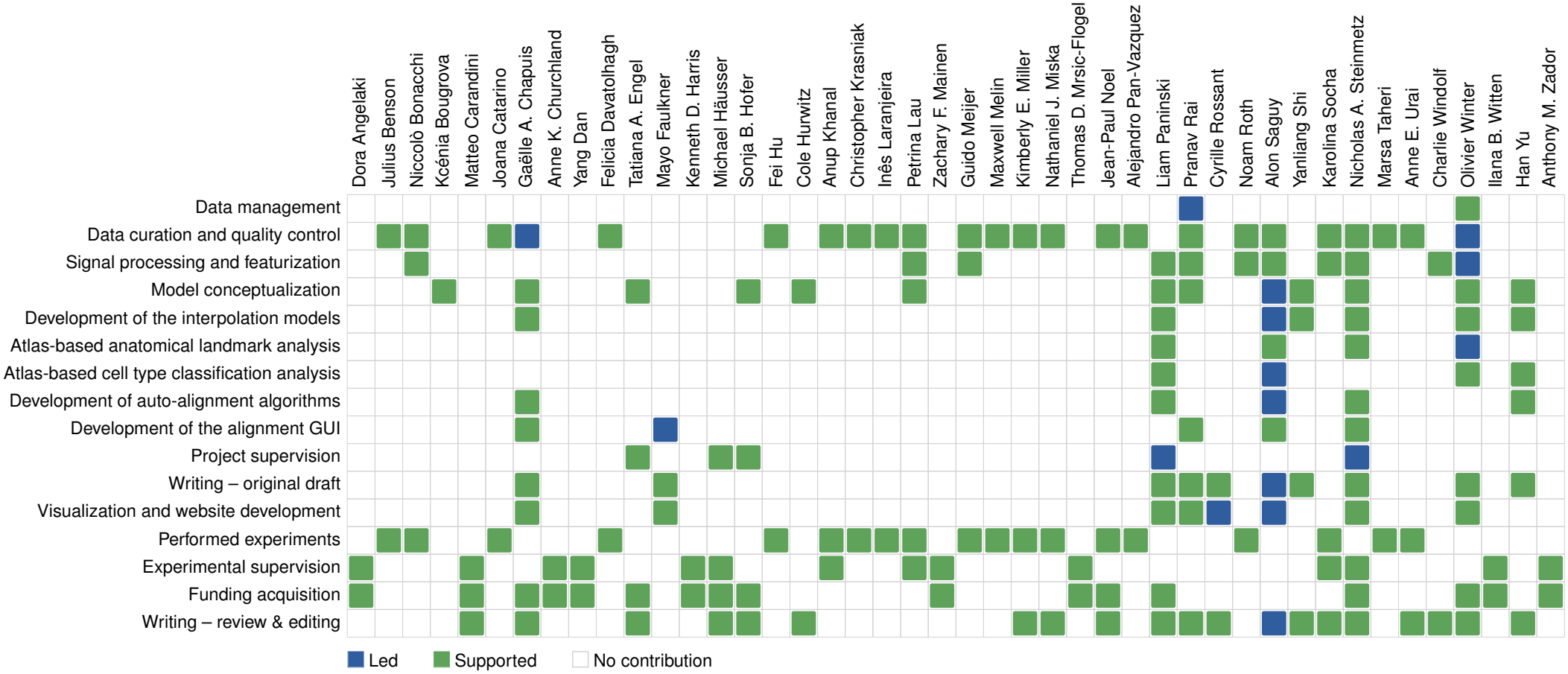

The International Brain Laboratory contributed data collection and storage and open-source code.

## DECLARATION OF INTERESTS

The authors declare no competing interests.

## DECLARATION OF GENERATIVE AI AND AI-ASSISTED TECHNOLOGIES

During the preparation of this work, the authors used Claude (Anthropic) to edit and draft parts of the text and of the analysis code. After using this tool, the authors reviewed and edited the content as needed and take full responsibility for the content of the publication.

## SUPPLEMENTAL INFORMATION INDEX

Document S1. Figures S1–S9 and Tables S1–S7.

## STAR METHODS

### Key resources table

| **REAGENT or RESOURCE** | **SOURCE** | **IDENTIFIER** |
|---|---|---|
| *Deposited data* |  |  |
| Neuropixels recordings and probe align-ments (IBL brain-wide dataset) | International Brain Labo-ratory<sup>76</sup> | https://doi.org/10.6084/m9.figshare.21400815 |
| Electrophysiological features, channel po-sitions, spike-sorted units and predicted volumes (ElectRA) | This paper | https://registry.opendata.aws/ibl-brain-wide-map/ (aggregates/atlas) |
| Allen Gene Expression Atlas | Lein et al.<sup>6</sup>; Ng et al.<sup>7</sup> | https://mouse.brain-map.org |
| Whole-brain MERFISH cell-type atlas (Allen Brain Cell Atlas) | Yao et al.<sup>11</sup>; Zhang et al.<sup>12</sup> | https://brain-map.org/bkp/explore/abc-atlas |
| Allen Mouse Brain Common Coordinate Framework (CCFv3) | Wang et al.<sup>20</sup> | https://alleninstitute.github.io/abc_atlas_access/descriptions/Allen-CCF-2020.html |
| Lipid Brain Atlas (MALDI mass spectrom-etry imaging) | Fusar Bassini et al.<sup>62</sup> | https://doi.org/10.5281/zenodo.15379565 |
| C4 ground-truth cerebellar units | Beau et al.<sup>66</sup> | https://www.c4-database.com/apps/about |
| Channel-level interpolation model, version 1.0.0 (commit e9f50250) | This paper | https://huggingface.co/int-brain-lab/ea-encoder-channel |
| Unit-level model, version 1.0.0 (commit 257deec1) | This paper | https://huggingface.co/int-brain-lab/ea-encoder-unit |
| *Experimental models: organisms/strains* |  |  |
| Mouse: C57BL/6J | International Brain Labo-ratory<sup>24,75</sup> | STAR Methods, Mice |
| *Software and algorithms* |  |  |
| ibleatools 1.1.1 (models, alignment, local-ization) | This paper; IBL<sup>78</sup> | https://doi.org/10.5281/zenodo.25132439 |
| iblatlas 1.3.2 | IBL<sup>79</sup> | https://doi.org/10.5281/zenodo.25129860 |
| IBL alignment GUI | IBL<sup>80</sup> | https://github.com/int-brain-lab/ibl-alignment-gui |
| paper-ephys-atlas 1.0.0 (training and fig-ure scripts) | This paper<sup>81</sup> | https://doi.org/10.5281/zenodo.25132345 |
| DARTsort | Boussard et al.<sup>50</sup> | https://doi.org/10.1101/2023.08.11.553023 |
| specparam | Donoghue et al.<sup>52</sup> | https://github.com/fooof-tools/fooof |
| SpikeInterface | Buccino et al.<sup>82</sup> | https://github.com/SpikeInterface/spikeinterface |
| scikit-learn | Pedregosa et al.<sup>83</sup> | https://scikit-learn.org |
| UMAP | McInnes et al.<sup>84</sup> | https://github.com/lmcinnes/umap |
| PyTorch | PyTorch Foundation | https://pytorch.org |

### Experimental model and study participant details

#### Mice

All recordings analyzed here were made in adult C57BL/6J mice of the International Brain Laboratory brain-wide dataset, under the surgical, housing and recording procedures and the institutional approvals described previously^24,37,75^. Data were obtained from 162 mice (112 male, 50 female) recorded in 12 laboratories, aged 13–66 weeks (median 26) at the time of recording. All mice were C57BL/6J, obtained from The Jackson Laboratory or Charles River. Sex was not a factor in model training. On held-out data (the 94 test mice of the unit-level model, 22 female, which include the 92 test mice of the channel-level models), sex had no detectable effect on the interpolation model performance, also after adjusting for laboratory, or on alignment accuracy. Because the cohort is male-biased and sex is partly confounded with laboratory, small sex effects could not be excluded. The ground-truth cerebellar units were recorded in mice by the Hull and Häusser laboratories, as described in the C4 study^66^.

### Method details

#### Datasets

We used the electrophysiological feature release `2026_W50` of ElectRA, which combines Neuropixels 1.0 recordings from the IBL Reproducibility and Brain-Wide Map datasets^24,37^ with additional IBL recording sessions acquired using the same experimental infrastructure^75^. Recordings were obtained using Neuropixels 1.0 probes (versions 3A and 3B2) across 12 laboratories. Of the 956 insertions used by the models, 289 (216 sessions, 105 mice) are in neither the Brain-Wide Map^24^ nor the repeated-site^37^ public data releases of the IBL and have not been published before.

Recording sites were localized by tracing fluorescent probe tracks in cleared or sectioned brains, registering the reconstructed tracks to the Allen Common Coordinate Framework (CCFv3)^20^, and aligning recording channels along the tracks using the IBL alignment tool^46^. Of the 1,049 insertions of the release, the automatic quality control described below marks 93 bad (9%): 50 for their channel positions and 43 for their LF, AP or waveform signals. The channel-level models were trained and evaluated on the other 956 insertions. The unit-level model leaves out only the 71 insertions marked bad for their channel positions, their AP band or their waveforms, since a problem confined to the LF band does not affect the spike-sorted units.

The resulting channel-level dataset comprises 956 insertions from 653 sessions (367,104 channels; up to 384 channels per insertion). The website shows the channels of all 1,049 insertions of the release (402,816 channels), including those marked bad. Positions are represented in the IBL coordinate system (CCFv3 rotated and centered on bregma, in meters) and were mirrored onto the left hemisphere for all models, about the midline of the Allen CCF (its plane of symmetry, 44 *µ*m to the left of bregma^79^).

#### Data split

All 1,049 insertions of the release were partitioned by recording session into training (734 insertions), validation (105) and test (210) sets. The sessions were shuffled (NumPy default random generator, seed 2026) and taken in turn: each session went to the test set if the test set stayed within 20% of the insertions, otherwise to the validation set if the validation set stayed within 10%, and otherwise to the training set. The split was made before and independently of the quality control; all channels, and all units, of an insertion belong to the set of its session, so no test insertion was recorded in the same session as a training insertion. The insertions marked bad were then removed from each set: 663 training, 97 validation and 196 test insertions remain for the channel-level model, and 681, 98 and 199 for the unit-level model, which keeps the insertions marked bad only for their LF band. The 14 test insertions marked bad were kept aside for the post hoc evaluations (Figure S8; Choice of the level, below). The same versioned split (`split.json`, released with the models) was used by the channel-level model, the unit-level model, the baselines and all evaluations. Test insertions were never used for fitting, early stopping, or hyperparameter selection. Table S6 lists the insertions used by each analysis and why their number differs from the full test set.

#### Automatic quality control

##### Principle

The atlas is meant to represent the average features at each brain location, so we left out of the training data the insertions whose recordings are outliers for the regions to which the insertions are assigned. The automatic quality control labels every insertion of the release, and each of its four components (its channel positions, its LF band, its AP band and its waveforms), as good, to review, or bad (`ephysatlas.qc`; `scripts/build_pid_qc_filter.py` in `ibleatools`). An insertion’s recording, at its recorded channel positions, is compared with the recordings of the other insertions in the same brain regions, which amounts to comparing the recording with a region-average atlas built without that insertion (Regional reference and residuals, below). Beyond this outlier criterion, the tests look for two problems of specific concern: dead or noisy channels, and channel positions in error, such as a probe traced on the wrong track or two probes of one mouse swapped, which make a recording more typical of another position than of its own. The quality control was applied to all 1,049 insertions of the release.

##### Regional reference and residuals

The channels of an insertion were reduced to 100 *µ*m depth bins (10 channels): the median of each feature over the channels of the bin that have a signal, at least half of the bin’s channels being required. Each bin takes its brain region from its position, in the finest parcellation that at least eight other insertions cover: the Allen regions, which include cortical layers and hippocampal strata, else Beryl, else Cosmos. For an insertion and a region with at least two bins, the median of each feature over those bins is one value of that region. The reference of a region is the median of these values over the other insertions, the insertion itself always being left out, and the spread of the reference is the median absolute deviation of these values (MAD, multiplied by 1.4826), floored at half of the typical spread of the feature over the regions. The residual of a bin is its distance from the reference of its region, in units of that spread, so that an insertion is judged by how much recordings of the same region differ from one another.

##### Tests

We evaluated insertions with eleven tests in three groups (Figure S1a,b). Each test reduces the whole insertion to one number, which is compared with a limit (Scores and levels, below); no channel or bin is tested alone.

###### Unusual for its regions

For each of the LF, AP and waveform bands (Table S1) we measure the median of the absolute residuals over the band’s features across the insertion’s bins, and a shape measure, the same median after removing each feature’s offset over the whole insertion, which sees what changes along the probe, such as a band broken on part of the probe, rather than a probe-wide offset.

###### More typical elsewhere

These tests share one measure of fit, how well the recording follows, along the probe, the profile expected from the regions the probe crosses: the correlation over the bins of each feature between the recording and the references of its regions, averaged over all features. The depth test is the largest gain in fit with the whole insertion moved along its axis by up to ±2 mm (in 250 *µ*m steps), and the sideways test the same with the insertion moved by 0.5 or 1 mm along the left–right or the front–back axis; a move counts only if at least half of the bins stay scored. The track test is the share of the tracks of the other insertions on which the recording fits at least as well as on its own (median 2.5%); the track test needs no calibration, because a track that changes little along the probe fits no better than the others. The swap test asks, for two insertions of the same mouse at least 1 mm apart, whether both fit better on each other’s track; the test statistic is the sum of the two gains, and a swap is flagged when the sum is above 0.4 and both gains are positive.

###### Dead or noisy channels

More than a fifth of the channels are labeled dead or noisy by the pre-processing.

##### Scores and levels

The band, depth and sideways tests were converted to robust z-scores, (*x* − median)*/*(1.4826 MAD) over all insertions. Five nested levels define a bad insertion: at L1 to L5, a band test beyond 7, 6, 5, 4.5 or 4 standard deviations, a position test (depth or sideways) beyond 5, 4, 3.5, 3 or 2.5, or a track rank beyond 0.9, 0.8, 0.65, 0.55 or 0.45. The position tests have their own limits because their z-scores have short tails. An insertion is labeled for review at a level when the insertion is bad only at the next level. The released filter uses L3 (Choice of the level, below), which labels 93 insertions bad (44, 65, 93, 130 and 176 at L1–L5; Figure S1c) and 37 for review. Of the 93, 49 fail a test of the “unusual for its regions” group, 50 of the “more typical elsewhere” and 4 of the “dead or noisy channels” group (Figure S1b); 71 are bad for their channel positions, AP band or waveforms, and 22 for their LF band only.

##### Calibration with planted problems

Problems were planted in 150 insertions drawn at random from the release, regardless of any label, and scored like real insertions, one problem of each kind per insertion. The recorded positions were moved 500 *µ*m, 1 mm or 2 mm deeper or shallower along the probe, or 1 mm laterally, as for a probe traced on a neighboring track. The LF band, or the AP and waveform bands, were replaced by those of another insertion, on all channels or on the deeper or shallower half of the probe; the donor was more than 2 mm away and shared less than a quarter of the Cosmos composition of the source. Depth-correlated Gaussian noise (standard deviation between 0.25 and 1.5 robust standard deviations of each feature, correlated over about 100 *µ*m) was added to the LF or to the spike bands. The share marked bad is compared with the share marked bad among the same insertions as recorded (Figure S1d). At L3, 9% of the insertions as recorded were marked bad, against 20% with a 500 *µ*m shift, 48% with a 1 mm shift, 74% with a 2 mm shift, 37% with a 1 mm lateral displacement, 42% with a band replaced on the whole probe, 27% with a band replaced on half of the probe, and 45% with added noise.

##### Choice of the level

The channel-level model was retrained once per level, and once without quality control (released architecture and settings, one seed), on the training insertions of the split that were not bad at that level (from 734 without quality control to 607 at L5), and scored, with the nearest context and the nearest neighbors, on the 174 test insertions that pass every level, so that all levels are compared on the same insertions (Table S7). The 95% intervals of the change in *R*^2^ relative to the model trained without quality control combine a paired bootstrap over test insertions with the variability of the mean *R*^2^ between trainings (standard deviation 0.0038, pooled over four trainings with different random seeds of the model without quality control and of the model at L3). Every interval includes zero (Table S7).

Post hoc, the model trained without quality control predicted the test insertions marked bad much less accurately than the others at every level (at L3, *R*^2^ of −0.06 on 14 insertions vs 0.38 on 196), and the histology-based automated alignment of this model landed farther from the recorded positions of the bad insertions (median channel distance 716 vs 218 *µ*m at L3; Table S7).

We chose L3, the most sensitive level that marks fewer than a tenth of the non-perturbed insertions (9%, against 13% at L4), and which catches more of every kind of planted problem than L2 (for example 48 vs 35% of the 1 mm shifts and 45 vs 30% of the added noise) with no measurable loss of accuracy. The choice of level did not select a model by its test accuracy, and the released models were trained only after the level was chosen.

#### Pre-processing

The local field potential band went through the following pre-processing steps:

1. Band-pass filter (0.5–300 Hz, Butterworth order 3, applied forward and backward).
2. Correction for the “sample shift” along the length of the probe, by aligning the samples with a frequency-domain approach.
3. Automatic detection, rejection and interpolation of failing channels.
4. Common median referencing.

The AP band recording went through the following pre-processing steps:

1. High-pass filter (300 Hz corner, Butterworth order 3, applied forward and backward).
2. Correction for the “sample shift” along the length of the probe, by aligning the samples with a frequency-domain approach.
3. Automatic detection, rejection and interpolation of failing channels.
4. Common median referencing.

Each step is detailed in the IBL spike sorting white paper^48^.

#### Channel features

Each recording channel was described by the 43 features listed in Table S1. Features were computed on about five 5-s snippets per insertion at the start times of 300, 600, 900, 1200 and 1500 s (wherever available) from the beginning of the recording. Features were computed separately on each snippet, for each of the 384 channels, and then aggregated per channel by the median across snippets, and denoised along the probe by total-variation regularization. The group scores (Figure S3a; Table S3) use the grouping of Table S1, except that `cor_ratio`, although computed on the AP-band signal, is counted with the LF features.

##### Aggregation and denoising

For each channel, feature values were aggregated across snippets using the median, ignoring missing values. Spike rate was the only exception and was averaged across snippets, with snippets containing no spikes assigned a rate of zero. RMS features were then transformed to decibels (20 log_10_) and spike rate was log_2_ transformed, with zero rates treated as missing values. Each insertion was subsequently denoised independently for each feature. Values of *α* mean or standard deviation at least 1,000 times the insertion’s own median were first set to missing. Channels labeled as dead, noisy or outside the brain, as well as channels with missing feature values, were excluded and their values re-estimated by linear interpolation over the probe’s lateral-by-axial grid, using nearest-neighbor values at its grid boundaries. The resulting feature map was smoothed using total-variation denoising with the Chambolle algorithm, with a weight equal to the median absolute value of the feature times 0.1 for LF and AP features and times 3 for waveform features, so that features with large absolute values, such as power spectral densities near −90 dB, are smoothed more strongly; features with fewer than five valid channels on an insertion were left unsmoothed. Finally, values of *α* mean or standard deviation exceeding 1,000 times their dataset median were replaced by that median, and any remaining missing values were imputed with the dataset median for the corresponding feature.

Four waveform features were derived after denoising from the denoised channel values of the waveform landmarks (defined below): spike_width_secs (trough time minus peak time), predepolarisation_width_secs (peak time minus tip time), spike_amplitude (trough value minus peak value) and peak_to_trough_ratio_log (ln|peak value / trough value|, natural logarithm).

##### LFP band features

LFP features were computed from the LFP band (0.5–300 Hz after pre-processing), with power spectral densities (PSD) estimated by `scipy.signal.periodogram`. A band power is 10 log_10_ of the PSD averaged with raised-cosine weights centered on the band: the weight is 1 at the center of the band, 0.5 at its nominal edges and 0 at one band width from its center, so that every band power also includes frequencies outside its nominal band (the alpha weight covers 4–16 Hz, for example). Spectral parameterization (aperiodic component fitting) was performed with the `specparam` library^52^ on a Welch estimate of the PSD (2,048-sample segments), configured with peak width limits of [10, 15] Hz, a maximum of 4 peaks, and a minimum peak height of 0.1, fit over 1–90 Hz (`specparam` leaves out 0 Hz).

##### RMS LF

`rms_lf`: Root-mean-square voltage of the LFP band (0.5–300 Hz), expressed in decibels relative to 1 V: 20 log_10_(RMS) [dB re. V].

##### Band power

`psd_lfp`: Mean power spectral density over the full LFP band (0–90 Hz) [dB re. V^2^/Hz]. `psd_delta`, `psd_theta`, `psd_alpha`, `psd_beta`, `psd_gamma`: Band-averaged PSD in the delta (0–4 Hz), theta (4–10 Hz), alpha (8–12 Hz), beta (15–30 Hz), and gamma (30–90 Hz) bands [dB re. V^2^/Hz]. The theta and alpha bands overlap (8–10 Hz), and the raised-cosine weights widen every band further.

##### Bipolar re-referenced LFP

`rms_lf_bpr`, `psd_{band}_bpr`: RMS and band-averaged PSD, as above, of the first spatial difference of the LFP between neighboring channels along the probe (bipolar re-referencing). Before the difference, the LFP was decimated tenfold to 250 Hz and denoised with the Cadzow rank-reduction filter of `ibl-neuropixel` 1.14 (rank 5, windows of 64 channels overlapping by 32, singular-value shrinkage on the full lateral-by-depth grid of the probe), and the difference was scaled by the tissue conductivity and the inter-contact distance to a current density [dB re. A/m^2^; PSD, dB re. (A/m^2^)^2^/Hz]. The feature tables also contain the same RMS and band powers of the second spatial difference (`rms_lf_csd`, `psd_{band}_csd`), which are not used by the encoding models.

##### Aperiodic component

`aperiodic_offset`: Intercept of the aperiodic (1*/f*) component fit in log–log spectral space [log_10_(V^2^/Hz)]. `aperiodic_exponent`: Slope (exponent *β*) of the aperiodic component, characterizing the steepness of the 1*/f ^β^* power-law decay [dimensionless].

##### Spectral model quality

`decay_fit_error`: Mean absolute error of the `specparam` model fit [log_10_(V^2^/Hz)]. `decay_fit_r_squared`: Coefficient of determination (*R*^2^) of the `specparam` model fit (aperiodic component and peaks) [dimensionless]. `decay_n_peaks`: Number of periodic peaks detected above the fitted aperiodic background [count].

##### Residual band power

`psd`^_^`residual_{band}`: Band-averaged power of the periodic (residual) component relative to the fitted aperiodic curve, 10 log_10_⟨*S/Ŝ* _ap_⟩_band_, where *S* is the periodogram, *Ŝ* _ap_ the aperiodic fit to the Welch estimate and ⟨·⟩_band_ the raised-cosine weighted mean over the band, computed for each of the six bands above [dB re. aperiodic fit; 0 dB: no power above the aperiodic background].

#### AP band features

AP band features characterize the broadband activity of the AP band, its spatial coherence, the rate of detected spikes and the amplitude of their sources.

##### RMS AP

`rms_ap`: Root-mean-square voltage of the AP-band signal, expressed as 20 log_10_(RMS) [dB re. V].

##### Spatial coherence ratio

`cor_ratio`: Mean zero-lag covariance of a channel with itself and with the 8 channels on either side in channel order (about ±80 *µ*m), divided by the channel’s variance, computed from the channel-covariance matrix with mirrored boundary conditions (12 mirrored channels at each end of the probe) [dimensionless]. Values near 1 indicate high spatial coherence; near 0 indicate noise-like or isolated activity. In the group scores, `cor_ratio` is counted with the LF features (Channel features).

The spatial relationship between channels is captured by the covariance matrix *C*:

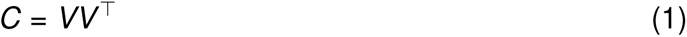

where *V* is the voltage matrix. The spatial coherence ratio *ρ_i_* for each channel is defined as the normalized mean cross-covariance over the neighborhood *N*(*i*):

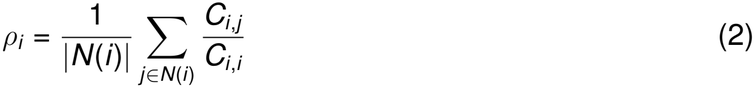

The neighborhood *N*(*i*) is channel *i* and the 8 channels on either side of channel *i* (|*N*(*i*)| = 17).

##### Spike count

spike_count: Spike rate on the channel (spikes detected per second of snippet; detection as described in Waveform features, below), averaged over snippets and log_2_-transformed; channels with no spike in any snippet are re-estimated from their neighbors during denoising [log_2_ (spikes/s)].

##### Spike localization amplitude

`alpha_mean`: Mean amplitude scaling parameter (*α*) from the point-source localization model (Waveform features, below), representing the average spike “brightness” [RMS× *µ*m]. `alpha_std`: Standard deviation of *α* across spikes on a given channel [RMS× *µ*m].

#### Waveform features

Spikes were detected, localized and denoised with DARTsort^50^ on data divided by each channel’s RMS, with a detection threshold of 4 (four times the channel’s RMS). The denoised waveforms were then multiplied back by the same RMS, so waveform values are in volts. A point-source localization model with *r* = 150 *µ*m radius was applied. The amplitude *α* of the fitted point source (a spike of amplitude *α/d* at distance *d*) is therefore in multiples of the channel noise RMS times *µ*m; *α* cannot be converted to volts, because the channels of one fit have different RMS.

Each spike was represented by its denoised waveform on the channels within *r* = 150 *µ*m of its detection channel: 121 samples (4 ms at 30 kHz), aligned on its main deflection at sample 42. Before the landmarks were located, every waveform was multiplied by a cosine taper that rises from 0 to 1 over its first five samples and falls back to 0 over its last five. All landmarks were measured on the peak channel, the channel holding the largest absolute amplitude.

Waveform features were computed on the denoised waveforms and then aggregated per channel as the mean (or standard deviation) across the spikes whose detection channel it is (the channel of the threshold crossing kept after the 150 *µ*m de-duplication); each spike counts on one channel only, whereas its landmarks are measured on its peak channel, which can differ. Timing features are expressed relative to the alignment sample (offset: 42 samples at *f_s_* = 30,000 Hz = 1.4 ms).

##### Polarity

`polarity`: Mean polarity of detected spikes, defined as the mean over the spikes of the channel of the sign of the peak value (−1 for a negative peak, +1 for a positive peak); −1 indicates that all spikes are negative-going (canonical), +1 that all are positive-going [dimensionless]. Spikes whose positive peak was exchanged with the following trough (see Peak point) count as negative-going.

#### Waveform landmarks

##### Spike and waveform nomenclature

A single spike is captured on several electrode channels. The data of one spike therefore form an *N_c_* × *T* matrix, where *N_c_* is the number of channels and *T* the number of time samples (typically *N_c_* = 40 and *T* = 121 at a sampling frequency of *f_s_*= 30,000 Hz, corresponding to a time window of about 4 ms). The voltage trace on a single electrode channel is called a waveform.

##### Peak channel

The peak channel is selected as the channel containing the waveform with the maximum absolute value across channels (whether negative or positive). Waveforms with a positive peak were sign-inverted for the landmark search, and values were reported with their original sign.

##### Peak point

The peak point is computed as the minimum value of a single channel waveform (as such, the peak value is commonly negative). Note that the peak point value can therefore vary from the value used to select the peak channel. The overall peak point of a spike is the peak point of its peak channel waveform.

##### Trough point

The trough point is computed on a portion of a single channel (sign-inverted) waveform, specifically the portion after the peak point. The trough point is defined as the maximum value on this waveform portion. The overall trough point of a spike is the trough point of its peak channel waveform. Without a rebound, the trough point falls on the slow return or at the end of the window.

##### Tip point

The tip point is computed on a portion of a single channel (sign-inverted) waveform, specifically the portion before the peak point. The tip point is the maximum value on this waveform portion. The overall tip point of a spike is the tip point of its peak channel waveform.

##### Recovery point

The recovery point is taken on a single channel waveform using a fixed increment from the trough point (typically *N* = 5 samples at a sampling frequency of 30,000 Hz) or the last sample of the window if the incremented point lies beyond the window.

##### Peak-to-trough duration and ratio

The peak-to-trough duration is defined as the time difference (in seconds) between the trough and the peak (sign convention: trough minus peak). The peak-to-trough ratio is defined as the natural logarithm of the absolute value of the peak value divided by the trough value.

##### Depolarization, repolarization and recovery slopes

The depolarization slope is the slope of the line crossing the tip and peak points, the repolarization slope that of the line crossing the peak and trough points, and the recovery slope that of the line crossing the trough and recovery points, all in V/s. A recovery point at the same sample as the trough gives no recovery slope for that spike, and such recovery slopes are ignored in the channel mean.

##### Spatial spread

The spatial extent of a spike on the probe depends on the size and morphology of the neuron and on its distance from the probe, and may therefore differ between cell types and regions. We quantified it with a threshold-free metric,

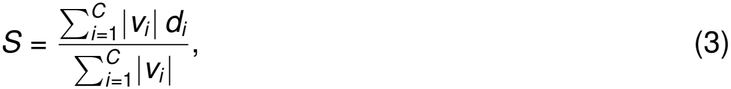

where *v_i_* is the peak value of channel *i* and *d_i_* the Euclidean distance between channel *i* and the channel with the largest |*v_i_* |. This metric is independent of the amplitude of the spike and is larger when the spike has a larger spatial spread.

##### Slowness

High-density recordings make it possible to investigate the direction of propagation of the action potentials as projected onto the probe (usually with an orientation close to vertical). We estimated a single signed slowness (inverse apparent velocity, s/m) for each detected spike. Within a ±0.5 ms Hann window centered on the peak, the relative arrival time on each channel was obtained by cross-correlating the channel’s waveform with the waveform of its axial neighbor. We then fitted Δ*t* = *s_x_* Δ*x* + *s_y_* Δ*y* + *t*_0_ by weighted least squares, weighting each channel by the strength of its cross-correlation, and kept *s_y_*. Positive values mean the spike arrives later on channels farther from the probe tip (going upward). We report slowness rather than velocity because for propagation orthogonal to the probe axis, the events are simultaneous and the apparent velocity would be infinite. Jia et al.^55^ reported propagation velocities as a discriminative feature for the purpose of cell type identification.

#### Molecular atlas (gene expression)

Voxel-wise gene expression volumes were obtained from the Allen Gene Expression Atlas (AGEA), which provides in situ hybridization (ISH) measurements for thousands of genes on a 200 *µ*m grid registered to the Allen Common Coordinate Framework^6,7^. We scraped the original volumes from the Allen API at http://api.brain-map.org/grid_data/download and concatenated the 4,345 expression volumes into a single 4-D array. The following pre-processing steps were applied to produce the gene expression array used in all subsequent analyses.

##### Imputation via probabilistic PCA

Missing voxels were imputed using Probabilistic Principal Component Analysis (PPCA) which handles missing data under the expectation–maximization (EM) framework. All *N* brain voxels were arranged in a matrix *G* ∈ ℝ*^N×P^* (voxels × genes), with missing entries set to `NaN`. PPCA was fit with *d* = 50 latent components, and the reconstructed values replaced missing entries while observed values were left unchanged.

##### Hemisphere merging

The mouse brain displays approximate bilateral symmetry in gene expression. To exploit this symmetry and reduce the fraction of missing data, each gene expression volume was made bilaterally symmetric by averaging the original volume with its left–right mirror. Missing values were excluded from the mean, so a voxel observed on only one hemisphere retained that side’s value.

##### Curtaining correction

ISH data are collected in coronal sections, and section-to-section variability in staining or imaging intensity introduces a “curtaining” artifact visible as coronal-plane stripes in the volumetric data. For each gene independently, a set of multiplicative per-slice weights 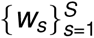 was estimated to minimize the coronal slice-to-slice amplitude variation within each Cosmos-level brain region^20^:

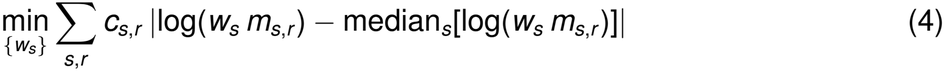

where *m_s_*_,*r*_ is the median expression in coronal slice *s* within Cosmos region *r*, and *c_s_*_,*r*_ is the corresponding voxel count used as a reliability weight. Optimization was performed with the L-BFGS-B algorithm; weights were constrained to [0.5, 2] to prevent overcorrection. Each gene volume was then multiplied by the resulting per-coronal-slice weight map.

##### Quality assessment

To compare pre-processing variants and verify that biologically meaningful structure was preserved, a 50-component PCA embedding was computed for each candidate volume using brain voxels with fewer than 60% missing genes. A multilayer perceptron (MLP; one hidden layer of 50 units) was trained to predict brain region labels at the Allen fine-structure level (accuracy ≈73%) and at the coarser Cosmos level (accuracy ≈93%). The variant maximizing region-prediction accuracy at both hierarchical levels was selected as the final volume: PPCA imputation → hemisphere merging → curtaining correction.

#### Cellular atlas (cell-type densities)

Spatially resolved transcriptomic data were obtained from the Allen Brain Cell Atlas datasets^11,12^, which provide single-cell positions and cell-type annotations for approximately 8.9 million cells. Each cell carries coordinates registered to the Allen Common Coordinate Framework (CCF) and a hierarchical cell-type label spanning clusters (5,322), supertypes (1,201), subclasses (338), and classes (34). CCF coordinates were converted to the IBL atlas coordinate system and voxelized onto the 200 *µ*m AGEA grid.

##### Slice-wise aggregation

Because cell-type atlas data are acquired in discrete physical sections, cells were first counted within their physical section rather than directly binned into 3-D voxels. Coronal and sagittal sections were handled separately. For coronal sections the in-plane axes are mediolateral (*x*) and dorsoventral (*z*); for each section, the mean dorsoventral coordinate (continuous) was computed per (*x*, *z*) voxel bin and converted to a voxel index *i_y_*, yielding sparse counts at positions (*i_x_*, *i_y_*, *i_z_*). Sagittal sections were processed analogously with the anteroposterior axis providing the out-of-plane coordinate. The two sets of sparse volumes were concatenated and summed at coincident voxels. Where coronal and sagittal sections overlapped in the same voxel, counts were averaged by dividing by the accumulated number of contributing sections (*n*_slices_), preventing double-counting.

##### Bilateral symmetry and 3-D interpolation

The observed data are restricted to the right hemisphere (positive mediolateral coordinates). To exploit bilateral symmetry, all point coordinates were reflected to positive mediolateral values before interpolation. For each cell-type label, a continuous 3-D density field was estimated by linear scattered-data interpolation (`scipy.interpolate.griddata`) from the sparse voxel counts onto the full right-hemisphere AGEA grid; unsampled voxels received a value of zero. The left hemisphere was then obtained by mirroring the interpolated right-hemisphere volume.

##### Output

The procedure was applied independently for each taxonomic level (class, subclass, neurotransmitter). Results were stored as memory-mapped float16 arrays of shape (*N*_labels_, *N_x_*, *N_y_*, *N_z_*), where the spatial dimensions match the AGEA 200 *µ*m atlas volume.

The code and datasets of the molecular and cellular atlases are part of the iblatlas package^79^.

#### Molecular and cellular context used by the models

For the models, the cell subclass density volumes (338 subclasses, including non-neuronal subclasses; cells of the Allen and Zhuang-lab datasets of the Allen Brain Cell Atlas)^11,12^ were denoised on the 200 *µ*m grid: in-brain voxels without any source cell were filled with random compositions, each subclass volume was smoothed with a Gaussian kernel (*σ* = 0.5 voxel), the volumes were masked to the brain and each voxel was normalized to a composition that sums to one (`iblatlas.genomics.merfish.denoise_volume`)^79^. The denoised cell density volume and the preprocessed gene expression volume were each standardized over all voxels of the grid (159,326 voxels, 60% of them outside the brain) and reduced to their first 50 principal components, giving a 100-dimensional context vector per voxel; voxels outside the brain were set to zero. The context at an arbitrary location is the context of the nearest 200 *µ*m voxel after mirroring the location onto the left hemisphere about the midline of the atlas; at prediction, the channel-level model instead interpolates the context between the eight surrounding voxels, leaving out voxels without context and renormalizing the weights, so that the edge of the brain is not pulled toward zero. The same frozen context volumes are shipped with, and shared by, the channel-level and unit-level models.

#### Interpolation baselines

To estimate the atlas of electrophysiological features at high spatial resolution (voxels of 200 *µ*m side), we compared our interpolation model with other models:

1. Brain region average: we compute the average value of features per brain region based on the training data, at two levels of the IBL groupings of the Allen CCF regions: Cosmos, of 10 major brain structures, and the finer Beryl (279 of its regions contain training channels). For each spatial location, the predicted value of the feature is given by the average value in the channels associated with the same region (for the 0.3% of test channels whose Beryl region contains no training channel, the average of all training channels).
2. Spatial smoothing: for each spatial location, the predicted value of the feature is a weighted average of the training channels within 3*σ* of the location (Nadaraya–Watson kernel regression), with Gaussian weights *w* = exp(−*d* ^2^*/*2*σ*^2^) of their distance *d* to the location and a length scale *σ* between 25 *µ*m and 2 mm (Figure S3c); locations without any training channel within 3*σ* take the value of the nearest one. We compared the performance of all Gaussian smoothers on the validation insertions and found that a length scale of 300 *µ*m performed best. Finally, we developed an adaptive smoother that uses, at each location, the narrowest of these widths whose radius *σ* holds at least *m* training channels, with *m* (100) chosen on the validation insertions among 3 to 10,000.
3. Linear model: a ridge regression^61^ (penalty *α* = 10) from the standardized 100-dimensional molecular and cellular context vector, averaged over the voxel and its mirror image across the midline, and the coordinates of a location to its electrophysiological features (the context of the nearest voxel for training channels, interpolated trilinearly for test channels).

All baselines were fitted on the training insertions only and evaluated on the same held-out test insertions as the interpolation model.

##### Comparison of the methods

Methods were compared by the paired difference in held-out *R*^2^, with 95% intervals over resamples of the test mice (Intervals, below; Table S3). The context-conditioned neural network was ahead of every method: by 0.15 and 0.10 over the Cosmos- and Beryl-region averages, 0.03 over ridge regression, 0.02 over the 300 *µ*m Gaussian smoother (*R*^2^ of 0.37) and 0.011 (0.003 to 0.020) over the adaptive smoother, the closest method. The network’s lead over the adaptive smoother was 0.019 (−0.004 to 0.040) for AP-band features, 0.022 (0.009 to 0.034) for waveform features and 0.005 (−0.006 to 0.016) for LFP features. Choosing the kernel width per feature, or combining several widths, did not improve on the 300 *µ*m smoother (Figure S3c,d). Because the release split is a single draw of test mice, the comparison was repeated in a five-fold cross-validation by session, in which each of the 956 insertions (162 mice) was predicted by a model that had not seen that insertion during training: the model was again ahead of the adaptive smoother, by 0.010 (0.005 to 0.015), and of ridge regression, by 0.021 (0.016 to 0.026) (Figure S3e). In the five folds, where each context was trained identically, a model conditioned on the molecular atlas alone was at least as accurate as the complete model (its *R*^2^ minus the *R*^2^ of the complete model, +0.003; 0.001 to 0.006), whereas a model conditioned on the cellular atlas alone was less accurate by 0.009 (0.006 to 0.012; Figure S3e; Table S3).

#### Channel-level model: context-conditioned neural network

##### Predicting electrophysiological signatures at arbitrary brain voxels

The objective of the electrophysiological atlas is to estimate the expected value of electrophysiological features throughout the mouse brain volume despite the sparse sampling provided by individual Neuropixels insertions. Let *x_i_* ∈ ℝ^3^ denote the anatomical location of a recording site and *y_i_* ∈ ℝ*^D^* the associated electrophysiological feature vector (*D* = 43). The goal of the interpolation model is to learn a mapping *x* → *y* that predicts the expected electrophysiological properties at arbitrary anatomical locations.

##### Anatomical context representation

Directly learning a mapping from Cartesian coordinates to electrophysiological measurements is challenging because neighboring locations can belong to distinct anatomical structures with substantially different physiology. Instead, each anatomical location was represented by its 100-dimensional molecular and cellular context (Molecular and cellular context used by the models, above), which served as the primary input to the model.

##### Neighborhood-aware architecture

Electrophysiological properties vary smoothly over anatomical space while remaining influenced by local anatomical structure. To exploit this observation, predictions were conditioned not only on the target location but also on recordings of neighboring training insertions: for a query location, the neighborhood N consists of up to *M* = 8 training channels within 500 *µ*m. The candidates are the 64 nearest training channels within 500 *µ*m, of which those of the query’s own insertion are then removed: for a training query, its own insertion fills a median of 34 of the 64 slots, which leaves a median of 30 candidates (none for 4.3% of the training queries and fewer than eight for 7%), whereas held-out queries keep all 64. During training, the 8 neighbors were drawn at random among the candidates, which acts as a regularizer; at inference, the prediction is the mean over four such random draws, from a fixed seed, so that predictions are reproducible. This averaging and the interpolated context raised the held-out *R*^2^ in every feature group (from 0.374 to 0.387 over all channels).

For each query location, the anatomical context vector, consisting of features derived from the molecular and cellular densities, is embedded by a dedicated query encoder into a query latent token (a three-layer perceptron with GELU activations and dropout, model dimension *d* = 128).

Neighboring examples are represented differently: each neighbor token is embedded from the observed (standardized) electrophysiological feature vector at that neighboring site by a second three-layer perceptron. Thus, the neighbors provide local electrophysiological evidence rather than anatomical context. Neither the query nor the neighbor tokens receive coordinates.

The model then applies two cross-attention blocks^59,60^ in which the query token attends to the set of neighboring electrophysiological tokens (8 heads, padding masks for missing neighbors), each followed by a feed-forward sublayer, with residual connections and layer normalization^85^. The final query representation therefore combines the anatomical identity of the target location with spatially nearby electrophysiological measurements from other probes. This representation is passed to a prediction head (a perceptron with two hidden layers of 256 units) to estimate the 43 electrophysiological features at the query location. The released model has 1.12 million parameters.

##### Training

Training examples were extracted from all recording channels of the training insertions. Each example consisted of

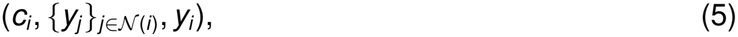

where *c_i_* denotes the anatomical context representation at the location *x_i_* of channel *i*, N (*i*) its neighboring training channels on other insertions (within 500 *µ*m of *x_i_*), and *y_i_* denotes the observed electrophysiological features.

Data were partitioned by session into training, validation, and test sets to prevent information leakage between nearby channels recorded on the same probe. The bank of neighbors contains only the channels of the training insertions, both during training and at evaluation, so that the features of a held-out insertion never inform its own prediction. Each feature was clipped to the 0.5th and 99.5th percentiles of the training channels and standardized with the training mean and standard deviation. The anatomical context was sampled at the nearest 200 *µ*m voxel of the (mirrored) location and, at the model input, standardized again, over the 36,546 brain voxels of the grid that contain no recording of any set (the two hemispheres folded onto the left, so that most voxels count twice).

The model was trained using a mean-squared-error objective 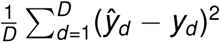 on the standardized features of the training channels. In addition, the training batches contained query tokens at the 36,546 unrecorded 200 *µ*m grid locations, whose query embeddings were regularized by a multi-positive contrastive (InfoNCE) loss that treats locations within 500 *µ*m of each other as positives (temperature 0.2, weight 0.1), encouraging smooth embeddings between recordings. Optimization used AdamW^86^ (learning rate 10*^−^*^4^, weight decay 10*^−^*^2^, batch size 1024, gradient clipping at norm 1, dropout 0.15) for up to 50 epochs, in mixed precision, with early stopping on the validation loss (patience 5 epochs); training stopped after epoch 8 and kept the weights of epoch 3.

##### Evaluation

Performance was assessed on the 75,264 channels of the 196 held-out test insertions. For each electrophysiological feature, the coefficient of determination *R*^2^ was computed between observed and predicted values over all test channels, in feature units; test values were clipped to the same training percentiles as the training data, and all methods were scored against the same clipped values. Group scores are unweighted means of the per-feature *R*^2^ values. The ablated models (cellular-only and molecular-only context) were retrained with the other modality set to zero, and all baselines were fitted on the training channels. All neural models were scored as the released model predicts (interpolated context, mean over the same four neighbor draws). Ridge regression, and the cellular-only and molecular-only networks of the release split, received the context averaged over each voxel and its mirror image across the midline (Table S3).

#### Electrophysiological volume and landmarks

The dense atlas was generated by predicting every voxel of a 50 *µ*m grid (4,048,869 voxels, both hemispheres) at its own mirrored position, as the model predicts: interpolated context and the mean over four draws of 8 training neighbors (`scripts/generate_dense_ephys_atlas_50um.py`). The effective resolution of the dense atlas is the 200 *µ*m resolution of the context volumes. For the ternary maps (Figure 3a), the 43 predicted features were standardized with the statistics of the model, whitened, and reduced by principal component analysis; the first three components (36%, 26% and 15% of the variance) were mapped to the vertices of a ternary colormap. Ephys boundaries are the median over the whitened components of their local gradient magnitude (per 50 *µ*m step), after Gaussian smoothing of the volume (*σ* = 2 voxels). For the comparison with the recordings (Figure 3b), the recorded channels were projected onto the same components and compared with the volume at their positions; the correlation and the root-mean-square error are pooled over the three components. For the landmarks (Figure 3c,d), the probes passing closest to the chosen boundary in the displayed sagittal slice were selected, and their recorded channel features were plotted against the distance of each channel to the boundary along the probe, as recorded and without interpolation.

#### Unit-level model

##### Unit data

We used the spike-sorted units from the same IBL datasets as in the channel-level model^48^ that passed the IBL single-unit quality criteria, excluding the 71 insertions that the quality control marks bad for their channel positions, their AP band or their waveforms (the 22 bad only for their LF band, which the unit-level model does not use, were kept): 101,135 units on 971 insertions (69,878 training units, 11,052 validation units, and 20,205 test units). Each unit was described by:

1. Its mean spike waveform on the 20 central channels of its stored waveform, which is centered on its peak channel (128 samples at 30 kHz), normalized by its maximum absolute value.
2. Its three-dimensional autocorrelogram^66^: autocorrelograms computed separately for 10 bins of the instantaneous firing rate, over 201 logarithmically spaced time lags.
3. Its population coupling: the summed activity of the other sorted units within 500 *µ*m on the probe around the unit’s spikes, normalized by their summed firing rate, low-pass filtered at 20 Hz, centered by subtracting its mean over the lags and divided by the unit’s own firing rate^47,67^, within ±80 ms (161 samples).

##### Learning unit representations

Single-neuron electrophysiological signatures are substantially higher-dimensional and more variable than channel-level summary features. To construct a unit-level atlas, we first learned a compact latent representation of each modality with a separate autoencoder. Each encoder is a multilayer perceptron (input → 512 units with layer normalization^85^ and GELU^87^ → 256 → 20) and each decoder mirrors its encoder, without layer normalization. For a minibatch, the loss is

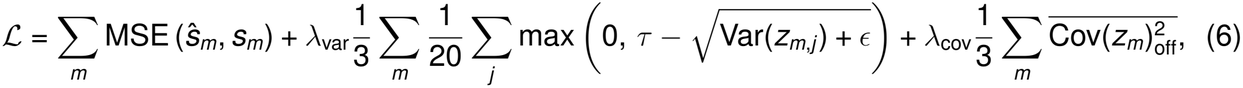

where *s_m_* and *ŝ_m_* are the observed and reconstructed signals of modality *m* (waveform, ACG or coupling), *z_m_* its 20-dimensional code, the second term is the variance term of VICReg^69^ with target standard deviation *τ* = 0.5, and the third term is the mean, over all 20^2^ entries, of the squared covariance matrix of the codes with its diagonal set to zero (*λ*_var_ = 0.05, *λ*_cov_ = 0.002). The autoencoders were trained jointly on the training units with AdamW^86^ (learning rate 2×10*^−^*^4^, weight decay 10*^−^*^4^, batch size 512, gradient clipping at norm 5) for up to 60 epochs, keeping the weights with the lowest validation loss (patience 8 epochs).

After training, each unit *i* was represented by the concatenation of its three codes, standardized with the mean and standard deviation of the training units, *z_i_* ∈ ℝ^60^. To test the variance and covariance terms, the whole unit-level model (autoencoders, mixture, context networks and readout) was trained again on the same split without the two terms (*λ*_var_ = *λ*_cov_ = 0) and with both terms, with three seeds each, the released model being one of the latter. Medians over the seeds, without vs with the terms: the effective number of dimensions (participation ratio of the eigenvalues of the code covariance) was 9.6 vs 12.4, 3.0 vs 4.3 and 1.6 vs 2.8 for the waveform, ACG and coupling codes; the fraction of variance explained of held-out waveforms, ACGs and coupling 0.84 vs 0.84, 0.97 vs 0.96 and 0.99 vs 0.99; the gain in held-out embedding log-likelihood from the context 0.66 vs 0.65 nats per unit; the voxel-conditional NLL of the three waveform features 1.125 vs 1.127; and the macro F1 of the classification of the cerebellar ground-truth neurons from their waveform and ACG codes (leave-one-session-out, without the cerebellar layer; Figure 5 uses leave-one-unit-out with the layer) 0.76 vs 0.74.

##### Hierarchical Gaussian mixture

We model the embedding of a unit recorded at location *x* as a mixture of electrophysiological phenotypes *k* and their variants *j*,

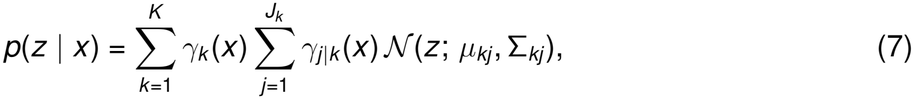

where the means *µ_kj_* and full covariances Σ*_kj_* of the variants are shared across the brain and only the weights depend on location, through the standardized 100-dimensional molecular and cellular context *c*(*x*). The mixture was fitted to the training embeddings in two stages by expectation maximization^88^ (scikit-learn^83^; k-means initialization, covariance regularization 10*^−^*^4^). First, a mixture of *K* = 30 full-covariance Gaussians, the phenotypes, was fitted to all training units. Second, each training unit was assigned to its most likely phenotype, and the *n_k_* units of each phenotype *k* were fitted with a mixture of *J_k_* = min(10, ⌊*n_k_/*20⌋) full-covariance Gaussians, the variants of *k* (three initializations). Every phenotype held enough units for ten variants, giving 300 variants. The brain-wide weight of variant *kj* is *π_k_ π_j|k_*, the weight of phenotype *k* in the first mixture times the weight of variant *j* in the mixture of its phenotype.

Units are assigned to phenotypes and variants top-down. The posterior probability of phenotype *k* is given by the phenotype mixture, *P*(*k* | *z*) ∝ *π_k_*N (*z*; *µ_k_*, Σ*_k_*), and the probability of a variant is computed among the variants of its own phenotype only,

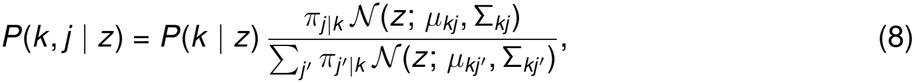

so that the probabilities of the variants of a phenotype sum to the probability of the phenotype, and a variant never takes probability from another phenotype. A unit is labeled with its most likely phenotype and, within that phenotype, its most likely variant.

The weights at a location are predicted from the molecular and cellular context by two gating networks *f_θ_* and *g_ϕ_*, each with one hidden layer of 128 units with layer normalization, GELU and dropout 0.1:

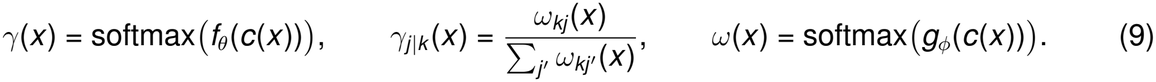

The phenotype network *f_θ_* was trained to predict the phenotype posteriors *r_ik_* = *P*(*k* | *z_i_*) of the training units from their context, and the variant network *g_ϕ_*, over all 300 variants, to predict their top-down variant posteriors *r_ikj_* = *P*(*k*, *j* | *z_i_*); only the shares of the variants within each phenotype are used from the second network. Each network minimized a class-weighted soft cross-entropy,

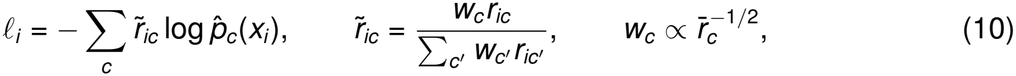

where *c* runs over the phenotypes (or variants), *p̂_c_* is the network’s output, *r̅_c_* is the mean posterior of *c* over the training units, and the weights *w_c_*, normalized to a mass-weighted mean of one and capped at 10, prevent rare classes from being ignored. Without the weights, minimizing this cross-entropy is the gating update of a mixture of experts with fixed experts^70^. The networks were trained with AdamW (learning rate 3 × 10*^−^*^4^, weight decay 10*^−^*^4^, batch size 2048, gradient clipping at norm 5) for up to 80 epochs, keeping the weights with the lowest validation loss (patience 10 epochs).

In a flat mixture, Gaussian components primarily approximate the density of the electrophysiological embeddings and need not represent distinct neuronal populations. We observed substantial overlap between components, with variability within components often exceeding the differences between components. Adding components therefore improves the flexibility of the density model without necessarily producing more interpretable neuronal groups. To separate these two objectives, we used a hierarchical mixture: broad electrophysiological phenotypes are defined independently of anatomy and may span multiple brain regions, while finer variants capture diversity within each phenotype, including differences associated with anatomical location. This hierarchy also allows the anatomical prevalence of each phenotype to be learned from hundreds to thousands of neurons, while a separate network predicts the relative proportions of its variants. The phenotype-level Gaussians determine the top-down assignment of units, whereas the variant-level Gaussians model the finer structure of the embedding distribution.

##### Members readout

To express the predicted distribution in interpretable waveform features, each variant is represented by the training units, from anywhere in the brain, weighted by their posterior probability of belonging to the variant. With *f_i_* the interpretable waveform features of training unit *i*, the expected features of variant *kj* are the weighted mean of its members, and the expected features at *x* mix these variant means with the weights at *x*:

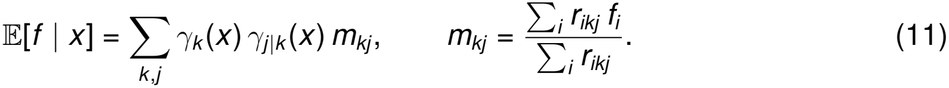

Samples are drawn consistently with this expectation: a variant from the weights at *x*, then one of the training units with probability proportional to its posterior *r_ikj_* of that variant. A variant is represented by the same neurons everywhere: the molecular and cellular context changes only the proportions of the variants, not which neurons represent each variant.

##### Baselines

We compared the model with three alternatives in the same standardized embedding space, all fitted on the training units: (i, ii) a diagonal Gaussian per Cosmos or Beryl region (variance floor 10*^−^*^3^; regions with fewer than two training units use the training mean); and (iii) a spatial kernel density estimate that mixes Gaussian kernels (bandwidth 0.55) centered on the 128 training units nearest to the query, weighted by a Gaussian of their spatial distance (350 *µ*m). Samples of these baselines are embeddings, decoded through the waveform decoder; each decoded waveform is rescaled to a maximum absolute value of one, as the recorded waveforms are, before its waveform features are extracted. As a location-agnostic reference, we also scored training units drawn at random, irrespective of their position.

##### Evaluation

All evaluations used the 20,205 units of the 198 held-out test insertions (one of the 199 test insertions has no spike-sorted units). Reconstruction quality was measured by the mean squared error of each modality. The value of the molecular and cellular context was measured by the held-out negative log-likelihood of the test embeddings under the hierarchical mixture with its context-dependent weights and with its brain-wide weights *π_k_ π_j|k_*. The mean negative log-likelihood of the test embeddings was −30.18 nats per unit with the context-dependent weights and −29.52 with the brain-wide weights, a likelihood ratio of about 1.9 per unit.

Predictions in interpretable units were scored with a voxel-conditional feature likelihood: test units were pooled in 200 *µ*m voxels (cubes centered on multiples of 200 *µ*m), and in every voxel with at least five test units, each method drew 16 samples at the position of each of its units; the pooled samples defined a one-dimensional Gaussian kernel density per feature (Silverman bandwidth^89^, floored at 0.02 training standard deviations), under which the observed features of the same units were scored. Spike widths are multiples of the sampling interval (33 *µ*s, 0.16 training standard deviations), much coarser than the bandwidth floor, so the kernel density would reward or penalize a method for placing its samples on the same grid as the observations; we therefore added uniform jitter of one sampling interval to the observed and to the predicted spike widths. Each unit’s negative log-likelihood was averaged over five independent repetitions of the sampling and the jitter. Because each voxel is scored against predictions made for that voxel, a method is rewarded only for predicting the units recorded in each voxel; a score pooled over the whole test set would instead only compare marginal distributions. We report the mean negative log-likelihood (a proper scoring rule)^90^ over units, with standard errors clustered by insertion^91,92^.

Maps (Figure S6b) show the expected features predicted on a 200 *µ*m grid in a sagittal slice, together with the means of the observed test units in each 200 *µ*m voxel (voxels with at least 15 test units, whose means are reliable enough to show the spatial signal rather than the sampling noise of a few units).

##### Intervals

Intervals are 95% percentile intervals over 10,000 resamples of the test mice (insertions of one mouse are not independent, and the split is by session, so most test mice also have sessions in the training set), recomputing the *R*^2^ of every feature on the channels of the resampled mice; differences between methods are computed on the same resamples, so that the intervals of the differences account for the pairing.

##### Cross-validation

For five-fold cross-validation, the 956 insertions were divided into five folds by session (seed 2026); in each fold, 10% of the other sessions formed the validation set and the rest the training set, all statistics were refitted on the training set, and the model and its cellular-only and molecular-only variants were retrained with the released settings and predicted as the released model predicts. For the comparison, the folds were pooled: every insertion is predicted by the fold in which that insertion was held out, and intervals resample the mice of all folds.

##### Replicability ceiling

For each test channel, the training channels of other mice within 50 *µ*m (at most the 30 nearest) give half the mean squared difference of each feature; the mean of this quantity over the test channels with at least one such channel, divided by the variance of the feature over these channels, is one minus the ceiling *R*^2^.

##### Sparse sampling

Sparsely sampled test channels have at most two training insertions with a channel within 500 *µ*m (the neighborhood the model reads), counted in the training set of their split. These analyses are `scripts/interpolation_evaluation` of `paper-ephys-atlas`.

#### Electrophysiological phenotypes, transcriptomic classes and ground-truth neurons

##### Correspondence with transcriptomic classes

We asked how the electrophysiological phenotypes of the unit-level model relate to the transcriptomic classes of the cellular atlas. The two labels are never observed for the same cell: the class of a recorded unit is unknown, and the atlas only gives the class composition around the unit. We therefore inferred the correspondence from how the frequencies of the phenotypes change across the brain as the local class composition changes. We denote the embedding of unit *i* as *z_i_* and the position as *x_i_*. The released model has *K* = 30 phenotypes *k*, and the phenotype posterior of unit *i* is denoted as *r_ik_* = *P*(*k* | *z_i_*). The cellular atlas gives, for each of the *T* = 29 neuronal classes *t*, its share *m_t_* (*x*) of the cells in the 200 *µ*m voxel containing *x* (class-level composition volumes, denoised in the same way as the context volumes). Non-neuronal classes were excluded because non-neuronal cells produce no units.

We modeled the phenotype of a unit at *x* as drawn in two steps. First, the unit’s class is drawn from the local composition reweighted by a class-specific recording yield *w_t_*, which allows some classes to produce more sorted units per cell than others: 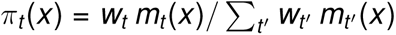. Second, its phenotype is drawn from a class-specific distribution *A_tk_*, the probability that a unit of class *t* is of phenotype 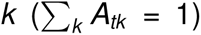. The predicted phenotype distribution at *x* is then 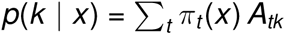, with 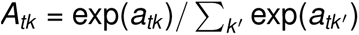.

We fitted the logits *a* and the log-yields log *w* on the *N* training units by minimizing 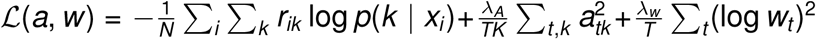. The first term is the cross-entropy between each unit’s phenotype posterior and the phenotype distribution predicted from its position alone. The penalties pull each class’s phenotype distribution toward uniform and the yields toward one. We used Adam^93^ (full batch, 1,500 steps, learning rate 0.05, starting from uniform *A* and unit yields) for *λ_A_* ∈ {0.003, 0.01} and *λ_w_* ∈ {0.01, 0.1, 1}. We kept the pair with the lowest negative log-likelihood of the validation embeddings, 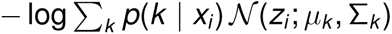, where *µ_k_* and Σ*_k_* are the mean and covariance of phenotype *k*; the selected pair was *λ_A_* = 0.003, *λ_w_* = 0.01. For every unit (training, validation and test), the posterior probability of each class combines the prior from its position with the evidence from its phenotype: 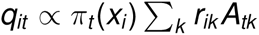. The expected number of units of class *t* in phenotype *k* is 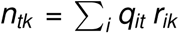, and the expected number of units of class *t* is 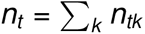.

The correspondence matrix (Figure 5a) is *P̂* (*k* | *t*) = (*n_tk_* + *λ p_k_*)*/*(*n_t_* + *λ*), where *p_k_* is the mean of *r_ik_* over all units (the brain-wide frequency of phenotype *k*), and *λ* = 1,000 pseudo-units shrinks classes with few units toward the brain-wide frequency. The enrichment of phenotype *k* in class *t* is log_2_ *P̂* (*k* | *t*)*/p_k_*. In the figure, each phenotype is placed under the Cosmos region that holds most of its units (hard phenotype assignments), and Cosmos regions are mapped to the transcriptomically defined cell class divisions.

##### Ground-truth cerebellar neurons

We used the ground-truth units of the C4 database^66^ recorded with Neuropixels probes in the Hull and Häusser laboratories, excluding granule cells as in C4: Purkinje-cell simple and complex spikes, identified by the pause of simple spikes after complex spikes, and molecular-layer interneurons, Golgi cells and mossy fibers, identified by optogenetic tagging (207 units). Each unit was converted to the inputs of the unit-level model with the conventions of the IBL units: its mean preprocessed waveform on the 20 channels around its peak channel, ordered by depth, with its extremum at sample 42 of 128, normalized by its maximum absolute value; and its three-dimensional ACG, computed from all its spikes with the parameters used for the IBL units (SpikeInterface^82^; 2-s window, 1-ms bins, 10 firing-rate quantiles, 250-ms smoothing, resampled to 201 log-spaced lags). Population coupling was not used, because most ground-truth recordings lack a sufficient simultaneously recorded population.

The units were encoded by the frozen waveform and ACG encoders of the released model (40 of the 60 embedding dimensions), without retraining. The phenotype of a unit (Figure 5c) is its most likely phenotype under the released phenotype mixture, marginalized over the population-coupling dimensions. For classification (Figure 5d,f), a logistic regression (scikit-learn; standardized inputs, inverse regularization strength 0.5, class-balanced weights) was trained on the 40-dimensional codes, with or without a one-hot encoding of the cerebellar layer of the unit given by C4, and evaluated by leave-one-unit-out cross-validation, as in C4. Macro F1 is the unweighted mean of the per-class F1 scores; for C4 the macro F1 was computed from the published confusion matrix (C4 Figure 5E: with layer, no confidence threshold) and the class sizes. For display only, the 40-dimensional codes were embedded in two dimensions with UMAP^84^ (15 neighbors, minimum distance 0.3; Figure 5b).

#### Automated histology-based alignment

##### Overview

Histological reconstruction provides an estimate of the trajectory followed by a Neuropixels probe through the brain but often contains uncertainty in the correspondence between electrophysiological recording sites and positions along the reconstructed trajectory. Tissue deformation, shrinkage, and reconstruction inaccuracies as well as human decision-making can cause the depth assigned to a recording channel to differ from its true anatomical location^46^. To address this problem, we developed an automated alignment algorithm that refines the mapping between recorded channels and positions along the histologically reconstructed probe track using electrophysiological information from ElectRA.

##### Electrophysiological cost matrix

Given a histological probe reconstruction consisting of a sequence of anatomical locations *T* = *x*_1_, …, *x_N_*, the channel-level interpolation model is used to predict the expected electrophysiological feature vector at every position along the trajectory,

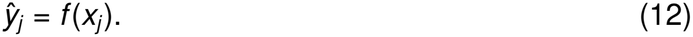

These predictions form a continuous electrophysiological profile along the histological track, sampled every 10 *µ*m. As for every prediction of the released model, the context is interpolated between the voxels of the 200 *µ*m grid (Molecular and cellular context used by the models), so the profile has no 200 *µ*m steps, and a sharp region boundary appears in the profile as a gradual transition. The recorded probe is represented by a sequence of observed electrophysiological feature vectors *Y* = *y*_1_, …, *y_M_*, where *M* is the number of recording channels. To quantify agreement between recorded and predicted electrophysiology, a pairwise cost matrix is constructed,

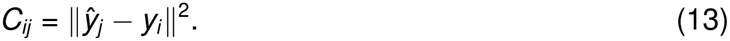

Each matrix entry represents the mismatch between a recorded channel and a candidate location along the histological trajectory. The resulting matrix defines a channel-to-trajectory alignment problem analogous to sequence alignment.

##### Dynamic time warping and channel locations

The optimal alignment is computed using dynamic time warping (DTW)^72^. DTW identifies the lowest-cost monotonic path through the cost matrix while preserving the ordering of recording channels along the probe. Additional penalties discourage excessive stretching or compression of the depth axis; they regularize the alignment and favor smooth mappings between electrophysiological and anatomical depth. In the released implementation, the path has open ends, diagonal steps are free, and vertical and horizontal steps cost 0.5 and 0.1 times the median of the cost matrix. The optimization produces a mapping *i* → *j* (*i*) that assigns each recorded channel *i* to a location *j* along the histological trajectory, and each recording channel receives the coordinates of its matched location, *x_j_*_(*i*)_. This procedure yields a corrected anatomical position for every recording channel while remaining constrained to the original histological trajectory. When the matched span covers less than 90% of the channels, a rigid alignment is used instead, which translates the recorded feature sequence along the trajectory without local warping (11 of the 196 test insertions and 53 of the 1,049 insertions of the release).

##### Confidence estimation

To estimate the reliability of an alignment, a separate confidence model was trained on synthetic misalignments of manually aligned probes: the 663 training insertions, each perturbed eight times, with the 97 validation insertions for early stopping. A perturbation shifted the whole probe along the trace by up to ±64 trace samples (±640 *µ*m, uniformly) and, with probability 0.15, added a smooth three-dimensional deformation of 150 to 500 *µ*m. A channel was labeled well aligned when its perturbed and its manually aligned positions lay in the same Cosmos region, both inside the brain; there is no distance criterion. For each channel, the model received 272 values: the recorded features, the features predicted by the atlas, their difference, the absolute value of the difference, and the molecular and cellular context. These inputs pass through layer normalization and a two-layer perceptron to 64 dimensions, then through two pre-norm transformer blocks (4 heads, no positional encoding) along the probe, which give for each channel the probability that the channel is well aligned. The model was trained with a class-weighted cross-entropy with label smoothing 0.05 and AdamW (learning rate 3 × 10*^−^*^4^, weight decay 10*^−^*^3^, batch size 16) for up to 50 epochs, with early stopping (patience 4 epochs); its accuracy on the synthetic validation samples was 74.6%. Because the label is agreement at the Cosmos level, the Cosmos accuracy of the high-confidence channels measures what the model was trained to predict, and their Beryl accuracy is the more independent check (Figure 6c).

##### Unit-level evidence

The channel-level cost matrix compares channel-averaged features. The spike-sorted units of a recording carry additional evidence about where each channel lies, which the unit-level model can score. For every recorded channel and every position *x_j_* along the histological trace, we took the units whose spike-sorting position lies within ±100 *µ*m of the channel along the probe and computed the mean negative log-likelihood, per latent dimension, of their 60-dimensional embeddings under the unit-level model at *x_j_*: the mixture of its 300 variants with the weights *γ_k_* (*x_j_*) *γ_j|k_* (*x_j_*) set by the molecular and cellular context at *x_j_*. Channels without units within reach contributed no unit cost.

The two costs have different scales and only their variation along the trace matters, so both were made relative to each row’s minimum: the channel cost was expressed as a Gaussian negative log-likelihood per feature (0.5× squared standardized error divided by the number of features), and the unit cost was rescaled by one factor per insertion so that the median row contrast of the unit cost (90th minus 10th percentile along the trace) matched the median row contrast of the channel cost (factor bounded to [0.25, 20]). The fused cost is the equally weighted sum of the two. Dynamic time warping then used vertical and horizontal step penalties of half the spread of the fused cost matrix (90th minus 10th percentile of its entries); when the fused path covered less than 75% of the valid channels, the channel-only alignment was kept. The unit-only alignment warped the unit cost alone, with the same step penalties and no channel-level cost (channels without units contribute nothing to the unit cost); none of its paths fell back to a rigid shift.

On the 196 test insertions (the one insertion without spike-sorted units keeps its channel-level alignment), adding the unit cost changed the median channel distance from 226 to 190 *µ*m (95% confidence interval of the difference −64 to −2 *µ*m) and the median Beryl accuracy from 66% to 69% (0.2 to 7.8 percentage points). On the high-confidence channels of the 194 insertions that have high-confidence channels under both alignments, the median channel distances were 224 and 193 *µ*m and the Beryl accuracies 72% and 74% (Figure S7b). On the 195 test insertions with spike-sorted units, the unit-only alignment reached a median channel distance of 216 *µ*m, a Cosmos accuracy of 84% and a Beryl accuracy of 64%, against 226 *µ*m, 84% and 65% for the channel-level alignment of the same insertions; the 95% confidence intervals of the three differences include zero.

##### Evaluation

Alignment accuracy was evaluated on the 196 held-out test insertions of the model split, against their manual alignments. For each channel, the region of its estimated position was compared with the region of its manually aligned position, at the Cosmos and Beryl levels^20^; accuracies are fractions of the channels whose manual position lies in the brain, and an estimate outside the brain counts as an error. The channel distance of an insertion is the median Euclidean distance between the estimated and the manually aligned positions of its channels, and every alignment and localization score is summarized by its median over insertions. Each method was scored on every test insertion that the method could process: the histology-based alignment on all 196, and the ephys-only localization and the planned trajectory on the 195 with a usable planned trajectory (the other has only a placeholder plan). High-confidence channels are those with a confidence-model probability of good alignment of at least 0.5.

The distance of a channel to a region boundary is the distance from its automatically aligned position to the nearest voxel of another Cosmos region in the 25 *µ*m annotation volume of the Allen CCF (fiber tracts and ventricles, which Cosmos groups as root, and the outside of the brain count as regions); the shares of channels near a boundary are pooled over the channels of the test insertions, and the accuracy away from boundaries is the median over insertions of the accuracy on their channels farther than 100 *µ*m from a boundary.

The histological trace is the reconstructed track of each insertion as the IBL alignment GUI draws the track (lines fitted to the first and last quarters of its registered track points extend the track to the top of the atlas and to 200 *µ*m deeper than the brain; sampled every 10 *µ*m)^46^, as available to an experimenter before manual alignment; the manually aligned channel positions are used only as the reference.

The alignment and localization results (Figures 6, 7 and S7) were computed with `ibleatools` 1.1.0 and its offline evaluation scripts (`scripts/run_alignment_heldout.py`), which also run on the entire dataset (`scripts/run_alignment_dataset.py`). These scripts compute the held-out and dataset-wide alignment scores, with one definition of each measure.

##### Dataset-wide alignment

The channel-level alignment of the released model was also run on all 1,049 insertions of the dataset (`scripts/run_alignment_dataset.py`), including the insertions marked bad, and its agreement with the recorded positions was compared between the insertions that pass and fail the quality control (Figure S8a–f); the alignments of the training insertions that pass the quality control are in-sample. Figure S8g compares the gain in the fit to the regions (Automatic quality control) at the automatically aligned positions between the insertions that the automated alignment places 500 *µ*m or more from their recorded positions and the other insertions; the comparison is not part of the quality control. For the held-out insertions aligned more than 1 mm from their manual alignment (Figure 6c), the same fit to the regions was compared between the automatically and the manually aligned positions, and the channels that each alignment placed outside the annotated brain were counted.

For the estimate of misplaced insertions, a disagreement of 500 *µ*m or more counted as supported when the fit improved at the automatically aligned positions by more than for 95% of the held-out insertions that pass the quality control (0.19), or when the insertion depth favored the automated alignment. The insertion depth of an alignment was the depth of its deepest channel below the brain surface along the histology track, plus 195 *µ*m (the tip below the first row of sites). Manual alignments lay a median of 397 *µ*m deeper than the micromanipulator depth (robust standard deviation 449 *µ*m, held-out insertions that pass the quality control); after subtracting this median, the depth favored the automated alignment when the automated depth was at least 300 *µ*m closer to the micromanipulator depth than the manual alignment’s (1,026 insertions have a micromanipulator depth). The same checks were applied to the insertions placed 250 to 500 *µ*m from their recorded positions.

#### Electrophysiology-only localization

##### Depth bins and likelihood

We developed the ephys-only localization tool with a specific application in mind: real-time probe localization. Ephys-only localization uses the 30 LFP and AP features of the channel-level model (Table S1). Channels with a signal were grouped in 100 *µ*m depth bins along the probe (bins with fewer than two such channels were dropped; 39 bins for a full Neuropixels 1.0 probe), and the features were averaged within each bin, giving the bin vectors *x_b_*. The channel-level model predicted the standardized features *µ*(*v*) at every voxel *v* of a 200 *µ*m grid covering the left hemisphere of the brain (all positions are mirrored to the left hemisphere, as for the model), interpolated trilinearly between voxels. For a candidate position *p_b_* of bin *b*, the whitened residual *r_b_* = *W* (*x_b_* − *µ_r_*− *µ*(*p_b_*)) was scored by a multivariate Student-t negative log-likelihood^94^, which limits the influence of bins that the model predicts poorly,

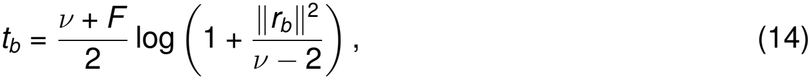

with *F* = 30 features. The residual location *µ_r_* and covariance Σ (Ledoit–Wolf shrinkage)^95^ were estimated from the bin residuals of the training insertions at their manually aligned positions, each training insertion being predicted without its own channels among the neighbors of the model (leave-probe-out). The degrees of freedom (*ν* = 15) were chosen by maximum likelihood, and *W* = (*κ*^2^Σ)*^−^*^1^*^/^*^2^ includes a scale factor *κ*^2^ = 1.02, the ratio of the mean validation to the mean training Mahalanobis norm, which accounts for the larger residuals of insertions that are not in the neighbor bank. A bin farther than 300 *µ*m from the nearest grid voxel, at a distance *d*, added a penalty out*_b_* = 20 ((*d* − 300 *µ*m)*/*500 *µ*m)^2^ (out*_b_* = 0 otherwise).

##### Trajectory model and prior

A candidate probe was parameterized as four linear sections of equal length: the position of its center, the inclination (10–30*^◦^* from vertical) and azimuth of its first section, its length (3.5–4.5 mm) and three bends between consecutive sections (each at most 10*^◦^*). The bin positions *p_b_* follow from the bin depths along this trajectory. A prior Π penalized deviations from the planned trajectory of the insertion: Student-t terms on the offset between the centers of the candidate and of the planned trajectory (per axis, with a location that absorbs the previously reported systematic offset of the plans^37^), on the angle between their axes and on the three bends, and a Gaussian term on the ratio of their lengths. The parameters of the prior were fitted on the offsets between the planned and manually aligned trajectories of the training insertions. For planned trajectories shorter than 1 mm, the prior is five times wider.

##### Search

The score of a trajectory is

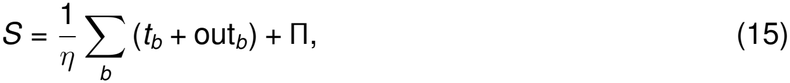

where the likelihood temperature *η* = 20 balances the likelihood against the prior and was chosen among {5, 10, 20, 40, 80} to minimize the mean channel distance on the 96 validation insertions with a planned trajectory. *S* was minimized by simulated annealing^96^ over the trajectory parameters, starting from the planned trajectory: 400 iterations per run with an exponentially decreasing annealing temperature (0.02 to 10*^−^*^4^) and proposal widths, one reheating after 80 iterations without improvement and early stopping after 100, and ten runs with different random streams, of which the best-scoring was kept. To make the fixed annealing schedule equally greedy for every insertion, *S* was multiplied by an insertion-specific constant, *c/*MAD(*S*), computed over 64 trajectories sampled around the plan, where *c* = 0.167 was carried over from earlier work on ephys-only localization and sets how greedy the annealing is; this rescaling does not change the minimum. The channels were then placed along the inferred trajectory at their depths, and the predicted features and alignment confidence were computed at these positions as for the histology-based alignment. All other parameters were fitted on the training and validation insertions of the model split; the test insertions were used only for evaluation. Localizing one insertion took a median of 1.9 s on a CPU in the evaluation run.

##### Comparison with the plan

On the 195 held-out test insertions with a usable planned trajectory, the 95% bootstrap confidence intervals of the differences of the medians between the ephys-only localization and the planned trajectory were 9.1 to 20.1 percentage points for the Cosmos accuracy, 10.2 to 19.5 percentage points for the Beryl accuracy and −329 to −143 *µ*m for the channel distance. On the high-confidence channels of the ephys-only localization, the median Cosmos accuracy was 90% and the median Beryl accuracy 39%.

## Additional resources

Channel-level interpolation model on the Hugging Face Hub (version 1.0.0, commit e9f50250, trained on feature release 2026_W50): https://huggingface.co/int-brain-lab/ea-encoder-channel

Unit-level model on the Hugging Face Hub (version 1.0.0, commit 257deec1, trained on the units of IBL release 2026_W50 with the split and context volumes of the channel-level release): https://huggingface.co/int-brain-lab/ea-encoder-unit

Channel-level region decoders on the Hugging Face Hub, which the alignment GUI loads by default (version 1.0.0, trained on feature release 2026_W50): XGBoost (commit a78c7a5f), https://huggingface.co/int-brain-lab/ea-decoder-channel-xgboost; transformer (commit db35d4b9), https://huggingface.co/int-brain-lab/ea-decoder-channel-transformer

IBL alignment GUI with the automated alignment: https://github.com/int-brain-lab/ibl-alignment-gui

## Notes

### Competing Interest Statement

The authors have declared no competing interest.

## References

1. Buzsáki, G., Anastassiou, C.A., and Koch, C. (2012). The origin of extracellular fields and currents — EEG, ECoG, LFP and spikes. Nature Reviews Neuroscience 13, 407–420. doi: 10.1038/nrn3241.

2. Einevoll, G.T., Kayser, C., Logothetis, N.K., and Panzeri, S. (2013). Modelling and analysis of local field potentials for studying the function of cortical circuits. Nature Reviews Neuroscience 14, 770–785. doi: 10.1038/nrn3599.

3. Buzsáki, G., and Draguhn, A. (2004). Neuronal oscillations in cortical networks. Science 304, 1926–1929. doi: 10.1126/science.1099745.

4. Yuste, R. (2015). From the neuron doctrine to neural networks. Nature Reviews Neuroscience 16, 487–497. doi: 10.1038/nrn3962.

5. Saxena, S., and Cunningham, J.P. (2019). Towards the neural population doctrine. Current Opinion in Neurobiology 55, 103–111. doi: 10.1016/j.conb.2019.02.002.

6. Lein, E.S., Hawrylycz, M.J., Ao, N., Ayres, M., Bensinger, A., Bernard, A., Boe, A.F., Boguski, M.S., Brockway, K.S., Byrnes, E.J. et al. (2007). Genome-wide atlas of gene expression in the adult mouse brain. Nature 445, 168–176. doi: 10.1038/nature05453.

7. Ng, L., Bernard, A., Lau, C., Overly, C.C., Dong, H.W., Kuan, C., Pathak, S., Sunkin, S.M., Dang, C., Bohland, J.W., Bokil, H., Mitra, P.P., Puelles, L., Hohmann, J., Anderson, D.J., Lein, E.S., Jones, A.R., and Hawrylycz, M. (2009). An anatomic gene expression atlas of the adult mouse brain. Nature Neuroscience 12, 356–362. doi: 10.1038/nn.2281.

8. Hawrylycz, M.J., Lein, E.S., Guillozet-Bongaarts, A.L., Shen, E.H., Ng, L., Miller, J.A., van de Lagemaat, L.N., Smith, K.A., Ebbert, A., Riley, Z.L., et al. (2012). An anatomically comprehensive atlas of the adult human brain transcriptome. Nature 489, 391–399. doi: 10.1038/nature11405.

9. Tasic, B., Yao, Z., Graybuck, L.T., Smith, K.A., Nguyen, T.N., Bertagnolli, D., Goldy, J., Garren, E., Economo, M.N., Viswanathan, S. et al. (2018). Shared and distinct transcriptomic cell types across neocortical areas. Nature 563, 72–78. doi: 10.1038/s41586-018-0654-5.

10. BRAIN Initiative Cell Census Network (BICCN) (2021). A multimodal cell census and atlas of the mammalian primary motor cortex. Nature 598, 86–102. doi: 10.1038/s41586-021-03950-0.

11. Yao, Z., van Velthoven, C.T.J., Kunst, M., Zhang, M., McMillen, D., Lee, C., Jung, W., Goldy, J., Abdelhak, A., Aitken, M., et al. (2023). A high-resolution transcriptomic and spatial atlas of cell types in the whole mouse brain. Nature 624, 317–332. doi: 10.1038/s41586-023-06812-z.

12. Zhang, M., Pan, X., Jung, W., Halpern, A.R., Eichhorn, S.W., Lei, Z., Cohen, L., Smith, K.A., Tasic, B., Yao, Z., Zeng, H., and Zhuang, X. (2023). Molecularly defined and spatially resolved cell atlas of the whole mouse brain. Nature 624, 343–354. doi: 10.1038/s41586-023-06808-9.

13. Hodge, R.D., Bakken, T.E., Miller, J.A., Smith, K.A., Barkan, E.R., Graybuck, L.T., Close, J.L., Long, B., Johansen, N., Penn, O. et al. (2019). Conserved cell types with divergent features in human versus mouse cortex. Nature 573, 61–68. doi: 10.1038/s41586-019-1506-7.

14. Siletti, K., Hodge, R., Mossi Albiach, A., Lee, K.W., Ding, S.L., Hu, L., Lönnerberg, P., Bakken, T., Casper, T., Clark, M., Dee, N., Gloe, J., Hirschstein, D., Shapovalova, N.V., Keene, C.D., Nyhus, J., Tung, H., Yanny, A.M., Arenas, E., Lein, E.S., and Linnarsson, S. (2023). Transcriptomic diversity of cell types across the adult human brain. Science 382, eadd7046. doi: 10.1126/science.add7046.

15. Chen, A., Sun, Y., Lei, Y., Li, C., Liao, S., Meng, J., Bai, Y., Liu, Z., Liang, Z., Zhu, Z. et al. (2023). Single-cell spatial transcriptome reveals cell-type organization in the macaque cortex. Cell 186, 3726–3743.e24. doi: 10.1016/j.cell.2023.06.009.

16. Oh, S.W., Harris, J.A., Ng, L., Winslow, B., Cain, N., Mihalas, S., Wang, Q., Lau, C., Kuan, L., Henry, A.M. et al. (2014). A mesoscale connectome of the mouse brain. Nature 508, 207–214. doi: 10.1038/nature13186.

17. The MICrONS Consortium (2025). Functional connectomics spanning multiple areas of mouse visual cortex. Nature 640, 435–447. doi: 10.1038/s41586-025-08790-w.

18. Scheffer, L.K., Xu, C.S., Januszewski, M., Lu, Z., Takemura, S.y., Hayworth, K.J., Huang, G.B., Shinomiya, K., Maitlin-Shepard, J., Berg, S., et al. (2020). A connectome and analysis of the adult Drosophila central brain. eLife 9, e57443. doi: 10.7554/eLife.57443.

19. Dorkenwald, S., Matsliah, A., Sterling, A.R., Schlegel, P., Yu, S.c., McKellar, C.E., Lin, A., Costa, M., Eichler, K., Yin, Y., et al. (2024). Neuronal wiring diagram of an adult brain. Nature 634, 124–138. doi: 10.1038/s41586-024-07558-y.

20. Wang, Q., Ding, S.L., Li, Y., Royall, J., Feng, D., Lesnar, P., Graddis, N., Naeemi, M., Facer, B., Ho, A., Dolbeare, T., Blanchard, B., Dee, N., Wakeman, W., Hirokawa, K.E., Szafer, A., Sunkin, S.M., Oh, S.W., Bernard, A., Phillips, J.W., Hawrylycz, M., Koch, C., Zeng, H., Harris, J.A., and Ng, L. (2020). The Allen Mouse Brain Common Coordinate Framework: A 3D reference atlas. Cell 181, 936–953.e20. doi: 10.1016/j.cell.2020.04.007.

21. Amunts, K., Lepage, C., Borgeat, L., Mohlberg, H., Dickscheid, T., Rousseau, M.É., Bludau, S., Bazin, P.L., Lewis, L.B., Oros-Peusquens, A.M., Shah, N.J., Lippert, T., Zilles, K., and Evans, A.C. (2013). BigBrain: An ultrahigh-resolution 3D human brain model. Science 340, 1472–1475. doi: 10.1126/science.1235381.

22. Glasser, M.F., Coalson, T.S., Robinson, E.C., Hacker, C.D., Harwell, J., Yacoub, E., Ugurbil, K., Andersson, J., Beckmann, C.F., Jenkinson, M., Smith, S.M., and Van Essen, D.C. (2016). A multi-modal parcellation of human cerebral cortex. Nature 536, 171–178. doi: 10.1038/nature18933.

23. Randlett, O., Wee, C.L., Naumann, E.A., Nnaemeka, O., Schoppik, D., Fitzgerald, J.E., Portugues, R., Lacoste, A.M.B., Riegler, C., Engert, F., and Schier, A.F. (2015). Whole-brain activity mapping onto a zebrafish brain atlas. Nature Methods 12, 1039–1046. doi: 10.1038/nmeth.3581.

24. International Brain Laboratory, Angelaki, D., Benson, B., Benson, J., Birman, D., Bonacchi, N., Bougrova, K., Bruijns, S.A., Carandini, M., Catarino, J.A. et al. (2025). A brain-wide map of neural activity during complex behaviour. Nature 645, 177–191. doi: 10.1038/s41586-025-09235-0.

25. Frauscher, B., von Ellenrieder, N., Zelmann, R., Doležalová, I., Minotti, L., Olivier, A., Hall, J., Hoffmann, D., Nguyen, D.K., Kahane, P., Dubeau, F., and Gotman, J. (2018). Atlas of the normal intracranial electroencephalogram: neurophysiological awake activity in different cortical areas. Brain 141, 1130–1144. doi: 10.1093/brain/awy035.

26. von Ellenrieder, N., Gotman, J., Zelmann, R., Rogers, C., Nguyen, D.K., Kahane, P., Dubeau, F., and Frauscher, B. (2020). How the human brain sleeps: direct cortical recordings of normal brain activity. Annals of Neurology 87, 289–301. doi: 10.1002/ana.25651.

27. Hoffman, S.J., Dotson, N.M., Lima, V., and Gray, C.M. (2024). The primate cortical LFP exhibits multiple spectral and temporal gradients and widespread task dependence during visual short-term memory. Journal of Neurophysiology 132, 206–225. doi: 10.1152/jn.00264.2023.

28. McCormick, D.A., Connors, B.W., Lighthall, J.W., and Prince, D.A. (1985). Comparative electrophysiology of pyramidal and sparsely spiny stellate neurons of the neocortex. Journal of Neurophysiology 54, 782–806. doi: 10.1152/jn.1985.54.4.782.

29. Barthó, P., Hirase, H., Monconduit, L., Zugaro, M., Harris, K.D., and Buzsáki, G. (2004). Characterization of neocortical principal cells and interneurons by network interactions and extracellular features. Journal of Neurophysiology 92, 600–608. doi: 10.1152/jn.01170.2003.

30. Vanderwolf, C.H. (1969). Hippocampal electrical activity and voluntary movement in the rat. Electroencephalography and Clinical Neurophysiology 26, 407–418. doi: 10.1016/0013-4694(69)90092-3.

31. Buzsáki, G. (2002). Theta oscillations in the hippocampus. Neuron 33, 325–340. doi: 10.1016/S0896-6273(02)00586-X.

32. Jun, J.J., Steinmetz, N.A., Siegle, J.H., Denman, D.J., Bauza, M., Barbarits, B., Lee, A.K., Anastassiou, C.A., Andrei, A., Aydın, Ç. et al. (2017). Fully integrated silicon probes for high-density recording of neural activity. Nature 551, 232–236. doi: 10.1038/nature24636.

33. Steinmetz, N.A., Aydin, C., Lebedeva, A., Okun, M., Pachitariu, M., Bauza, M., Beau, M., Bhagat, J., Böhm, C., Broux, M. et al. (2021). Neuropixels 2.0: A miniaturized high-density probe for stable, long-term brain recordings. Science 372, eabf4588. doi: 10.1126/science.abf4588.

34. Siegle, J.H., and Steinmetz, N.A. (2026). Large-scale electrophysiology at single-spike resolution. Nature Reviews Neuroscience 27, 395–415. doi: 10.1038/s41583-026-01042-4.

35. Steinmetz, N.A., Zatka-Haas, P., Carandini, M., and Harris, K.D. (2019). Distributed coding of choice, action and engagement across the mouse brain. Nature 576, 266–273. doi: 10.1038/s41586-019-1787-x.

36. Siegle, J.H., Jia, X., Durand, S., Gale, S., Bennett, C., Graddis, N., Heller, G., Ramirez, T.K., Choi, H., Luviano, J.A. et al. (2021). Survey of spiking in the mouse visual system reveals functional hierarchy. Nature 592, 86–92. doi: 10.1038/s41586-020-03171-x.

37. International Brain Laboratory, Banga, K., Benson, J., Bhagat, J., Biderman, D., Birman, D., Bonacchi, N., Bruijns, S.A., Buchanan, K., Campbell, R.A.A. et al. (2025). Reproducibility of in vivo electrophysiological measurements in mice. eLife 13, RP100840. doi: 10.7554/eLife.100840.

38. Chen, S., Liu, Y., Wang, Z.A., Colonell, J., Liu, L.D., Hou, H., Tien, N.W., Wang, T., Harris, T., Druckmann, S., Li, N., and Svoboda, K. (2024). Brain-wide neural activity underlying memory-guided movement. Cell 187, 676–691.e16. doi: 10.1016/j.cell.2023.12.035.

39. Gouwens, N.W., Sorensen, S.A., Berg, J., Lee, C., Jarsky, T., Ting, J., Sunkin, S.M., Feng, D., Anastassiou, C.A., Barkan, E. et al. (2019). Classification of electrophysiological and morphological neuron types in the mouse visual cortex. Nature Neuroscience 22, 1182– 1195. doi: 10.1038/s41593-019-0417-0.

40. Gouwens, N.W., Sorensen, S.A., Baftizadeh, F., Budzillo, A., Lee, B.R., Jarsky, T., Alfiler, L., Baker, K., Barkan, E., Berry, K. et al. (2020). Integrated morphoelectric and transcriptomic classification of cortical GABAergic cells. Cell 183, 935–953.e19. doi: 10.1016/j.cell.2020.09.057.

41. Scala, F., Kobak, D., Bernabucci, M., Bernaerts, Y., Cadwell, C.R., Castro, J.R., Hartmanis, L., Jiang, X., Laturnus, S., Miranda, E., Mulherkar, S., Tan, Z.H., Yao, Z., Zeng, H., Sandberg, R., Berens, P., and Tolias, A.S. (2021). Phenotypic variation of transcriptomic cell types in mouse motor cortex. Nature 598, 144–150. doi: 10.1038/s41586-020-2907-3.

42. Tolossa, G.B., Schneider, A.M., Dyer, E., and Hengen, K.B. (2025). Neurons throughout the brain embed robust signatures of their anatomical location into spike trains. eLife 13, RP101506. doi: 10.7554/eLife.101506.

43. Yu, H., Lyu, H., Xu, Y., Windolf, C., Lee, E.K., Yang, F., Shelton, A.M., Winter, O., International Brain Laboratory, Dyer, E.L., Chandrasekaran, C., Steinmetz, N.A., Paninski, L., and Hurwitz, C.L. (2025). In vivo cell-type and brain region classification via multimodal contrastive learning. In The Thirteenth International Conference on Learning Representations (ICLR). URL: https://openreview.net/forum?id=10JOlFIPjt.

44. Gonzalez-Ferrer, J., Moreno-Ochando, A., Minnick, J.R., Schneider, A., Teodorescu, M., Haussler, D., and Mostajo-Radji, M.A. (2026). Decoding brain anatomy from neuronal neighborhoods with MYCEL. bioRxiv. URL: 10.64898/2026.09.26.754562. doi: 10.64898/2026.09.26.754562.

45. He, T., Patel, M., Li, C., Maslarova, A., Vöröslakos, M., Ramanathan, N., Hung, W.L., Buzsáki, G., and Varol, E. (2025). Self supervised learning for in vivo localization of microelectrode arrays using raw local field potential. In Advances in Neural Information Processing Systems vol. 38. Curran Associates, Inc. pp. 137778–137801. doi: 10.52202/085713-4142.

46. Liu, L.D., Chen, S., Hou, H., West, S.J., Faulkner, M., The International Brain Laboratory, Economo, M.N., Li, N., and Svoboda, K. (2021). Accurate localization of linear probe electrode arrays across multiple brains. eNeuro 8, ENEURO.0241–21.2021. doi: 10.1523/ENEURO.0241-21.2021.

47. Bimbard, C., Harris, K.D., and Carandini, M. (2025). Invariant activity sequences across the mouse brain. bioRxiv. URL: 10.64898/2025.12.20.695676. doi: 10.64898/2025.12.20.695676.

48. International Brain Laboratory (2024). Spike sorting pipeline for the International Brain Laboratory. figshare (version 4). figshare. URL: https://figshare.com/articles/online_resource/Spike_sorting_pipeline_for_the_International_Brain_Laboratory/19705522/4. doi: 10.6084/m9.figshare.19705522.v4.

49. Boussard, J., Varol, E., Lee, H.D., Dethe, N., and Paninski, L. (2021). Three-dimensional spike localization and improved motion correction for Neuropixels recordings. In Advances in Neural Information Processing Systems vol. 34. Curran Associates, Inc. pp. 22095– 22105. URL: https://proceedings.neurips.cc/paper_files/paper/2021/hash/b950ea26ca12daae142bd74dba4427c8-Abstract.html.

50. Boussard, J., Windolf, C., Hurwitz, C., Lee, H.D., Yu, H., Winter, O., and Paninski, L. (2023). DARTsort: A modular drift tracking spike sorter for high-density multi-electrode probes. bioRxiv. URL: 10.1101/2023.08.11.553023. doi: 10.1101/2023.08.11.553023.

51. Mitzdorf, U. (1985). Current source-density method and application in cat cerebral cortex: investigation of evoked potentials and EEG phenomena. Physiological Reviews 65, 37–100. doi: 10.1152/physrev.1985.65.1.37.

52. Donoghue, T., Haller, M., Peterson, E.J., Varma, P., Sebastian, P., Gao, R., Noto, T., Lara, A.H., Wallis, J.D., Knight, R.T., Shestyuk, A., and Voytek, B. (2020). Parameterizing neural power spectra into periodic and aperiodic components. Nature Neuroscience 23, 1655– 1665. doi: 10.1038/s41593-020-00744-x.

53. Henze, D.A., Borhegyi, Z., Csicsvari, J., Mamiya, A., Harris, K.D., and Buzsáki, G. (2000). Intracellular features predicted by extracellular recordings in the hippocampus in vivo. Journal of Neurophysiology 84, 390–400. doi: 10.1152/jn.2000.84.1.390.

54. Gold, C., Henze, D.A., Koch, C., and Buzsáki, G. (2006). On the origin of the extracellular action potential waveform: A modeling study. Journal of Neurophysiology 95, 3113–3128. doi: 10.1152/jn.00979.2005.

55. Jia, X., Siegle, J.H., Bennett, C., Gale, S.D., Denman, D.J., Koch, C., and Olsen, S.R. (2019). High-density extracellular probes reveal dendritic backpropagation and facilitate neuron classification. Journal of Neurophysiology 121, 1831–1847. doi: 10.1152/jn.00680.2018.

56. Trainito, C., von Nicolai, C., Miller, E.K., and Siegel, M. (2019). Extracellular spike waveform dissociates four functionally distinct cell classes in primate cortex. Current Biology 29, 2973–2982.e5. doi: 10.1016/j.cub.2019.07.051.

57. Lee, E.K., Balasubramanian, H., Tsolias, A., Anakwe, S.U., Medalla, M., Shenoy, K.V., and Chandrasekaran, C. (2021). Non-linear dimensionality reduction on extracellular waveforms reveals cell type diversity in premotor cortex. eLife 10, e67490. doi: 10.7554/eLife.67490.

58. Chen, X., Fischer, S., Rue, M.C.P., Zhang, A., Mukherjee, D., Kanold, P.O., Gillis, J., and Zador, A.M. (2025). Whole-cortex in situ sequencing reveals input-dependent area identity. Nature 647, 203–212. doi: 10.1038/s41586-024-07221-6.

59. Vaswani, A., Shazeer, N., Parmar, N., Uszkoreit, J., Jones, L., Gomez, A.N., Kaiser, Ł., and Polosukhin, I. (2017). Attention is all you need. In Advances in Neural Information Processing Systems vol. 30. Curran Associates, Inc. URL: https://proceedings.neurips.cc/paper_files/paper/2017/hash/3f5ee243547dee91fbd053c1c4a845aa-Abstract.html.

60. Jaegle, A., Gimeno, F., Brock, A., Vinyals, O., Zisserman, A., and Carreira, J. (2021). Perceiver: General perception with iterative attention. In Proceedings of the 38th International Conference on Machine Learning vol. 139 of Proceedings of Machine Learning Research. PMLR pp. 4651–4664. URL: https://proceedings.mlr.press/v139/jaegle21a.html.

61. Hoerl, A.E., and Kennard, R.W. (1970). Ridge regression: Biased estimation for nonorthogonal problems. Technometrics 12, 55–67. doi: 10.1080/00401706.1970.10488634.

62. Fusar Bassini, L., Schede, H.H., Capolupo, L., Haj Abdullah Alieh, L., Kaysudu, I., Venturi, F., Hochgerner, H., Valente, A., Droin, C., Trejo Banos, D., Khven, I., Maillat, J.A., Mahul-Mellier, A.L., Asaro, A., Ülgen, D.H., Barahtjan, P., Asirim, E.Z., Nasrallah, A., Sandi, C., Krymova, E., D’Angelo, G., and La Manno, G. (2026). The lipidomic architecture of the mouse brain. Nature 658, 205–217. doi: 10.1038/s41586-026-11050-0.

63. DeLong, M.R. (1971). Activity of pallidal neurons during movement. Journal of Neurophysiology 34, 414–427. doi: 10.1152/jn.1971.34.3.414.

64. Mallet, N., Micklem, B.R., Henny, P., Brown, M.T., Williams, C., Bolam, J.P., Nakamura, K.C., and Magill, P.J. (2012). Dichotomous organization of the external globus pallidus. Neuron 74, 1075–1086. doi: 10.1016/j.neuron.2012.04.027.

65. Pachitariu, M., Sridhar, S., Pennington, J., and Stringer, C. (2024). Spike sorting with Kilosort4. Nature Methods 21, 914–921. doi: 10.1038/s41592-024-02232-7.

66. Beau, M., Herzfeld, D.J., Naveros, F., Hemelt, M.E., D’Agostino, F., Oostland, M., Sánchez-López, A., Chung, Y.Y., Maibach, M., Kyranakis, S., Stabb, H.N., Martínez Lopera, M.G., Lajko, A., Zedler, M., Ohmae, S., Hall, N.J., Clark, B.A., Cohen, D., Lisberger, S.G., Kostadinov, D., Hull, C., Häusser, M., and Medina, J.F. (2025). A deep learning strategy to identify cell types across species from high-density extracellular recordings. Cell 188, 2218– 2234.e22. doi: 10.1016/j.cell.2025.01.041.

67. Okun, M., Steinmetz, N.A., Cossell, L., Iacaruso, M.F., Ko, H., Barthó, P., Moore, T., Hofer, S.B., Mrsic-Flogel, T.D., Carandini, M., and Harris, K.D. (2015). Diverse coupling of neurons to populations in sensory cortex. Nature 521, 511–515. doi: 10.1038/nature14273.

68. Gonzalez-Ferrer, J., Lehrer, J., Alvarez-Esteban, B., Moreno-Ochando, A., Schweiger, H.E., Geng, J., Eugenio dos Santos, L.F.S., Hernandez, S., Reyes, F., Sevetson, J.L., Schneider, A., Salama, S.R., Teodorescu, M., Haussler, D., and Mostajo-Radji, M.A. (2026). HIPPIE: a generative model for electrophysiological analysis across species, technologies, and modalities. Nature Communications 17, 10007. doi: 10.1038/s41467-026-76939-w.

69. Bardes, A., Ponce, J., and LeCun, Y. (2022). VICReg: Variance-invariance-covariance regularization for self-supervised learning. In International Conference on Learning Representations (ICLR). URL: https://openreview.net/forum?id=xm6YD62D1Ub.

70. Jacobs, R.A., Jordan, M.I., Nowlan, S.J., and Hinton, G.E. (1991). Adaptive mixtures of local experts. Neural Computation 3, 79–87. doi: 10.1162/neco.1991.3.1.79.

71. Bishop, C.M. Mixture density networks. Technical Report NCRG/94/004 Aston University Birmingham (1994). URL: https://publications.aston.ac.uk/id/eprint/373/.

72. Sakoe, H., and Chiba, S. (1978). Dynamic programming algorithm optimization for spoken word recognition. IEEE Transactions on Acoustics, Speech, and Signal Processing 26, 43–49. doi: 10.1109/TASSP.1978.1163055.

73. Arora, V., Lachi, D., Knight, I.J., Azabou, M., Richards, B., Hurwitz, C.L., Siegle, J.H., and Dyer, E.L. (2025). Know thyself by knowing others: Learning neuron identity from population context. In Advances in Neural Information Processing Systems vol. 38. Curran Associates, Inc. pp. 110311–110340. doi: 10.52202/085713-3325.

74. Lima, S.Q., Hromádka, T., Znamenskiy, P., and Zador, A.M. (2009). PINP: a new method of tagging neuronal populations for identification during in vivo electrophysiological recording. PLoS ONE 4, e6099. doi: 10.1371/journal.pone.0006099.

75. The International Brain Laboratory, Aguillon-Rodriguez, V., Angelaki, D., Bayer, H., Bonacchi, N., Carandini, M., Cazettes, F., Chapuis, G., Churchland, A.K., Dan, Y., et al. (2021). Standardized and reproducible measurement of decision-making in mice. eLife 10, e63711. doi: 10.7554/eLife.63711.

76. International Brain Laboratory (2024). Data release - Brainwide map - Q4 2022. figshare. figshare. URL: https://figshare.com/articles/preprint/Data_release_-_Brainwide_map_-_Q4_2022/21400815. doi: 10.6084/m9.figshare.21400815.

77. Fusar Bassini, L. (2025). Lipid brain atlas: Other data files bundle. Zenodo. doi: 10.5281/zenodo.15379565.

78. International Brain Laboratory (2026). ibleatools: Tools for electrophysiology analysis, version 1.1.1. Zenodo.. doi: 10.5281/zenodo.25132439.

79. International Brain Laboratory (2026). iblatlas: IBL atlas module, version 1.3.2. Zenodo.. doi: 10.5281/zenodo.25129860.

80. International Brain Laboratory (2026). ibl-alignment-gui: Graphical user interface for aligning electrophysiology recordings to histology. GitHub repository.. URL: https://github.com/int-brain-lab/ibl-alignment-gui accessed 2026.

81. International Brain Laboratory (2026). paper-ephys-atlas: Training, evaluation and figure scripts of the electrophysiological atlas, version 1.0.0. Zenodo.. doi: 10.5281/zenodo.25132345.

82. Buccino, A.P., Hurwitz, C.L., Garcia, S., Magland, J., Siegle, J.H., Hurwitz, R., and Hennig, M.H. (2020). SpikeInterface, a unified framework for spike sorting. eLife 9, e61834. doi: 10.7554/eLife.61834.

83. Pedregosa, F., Varoquaux, G., Gramfort, A., Michel, V., Thirion, B., Grisel, O., Blondel, M., Prettenhofer, P., Weiss, R., Dubourg, V., Vanderplas, J., Passos, A., Cournapeau, D., Brucher, M., Perrot, M., and Duchesnay, É. (2011). Scikit-learn: Machine learning in Python. Journal of Machine Learning Research 12, 2825–2830. URL: https://jmlr.org/papers/v12/pedregosa11a.html.

84. McInnes, L., Healy, J., and Melville, J. (2018). UMAP: Uniform manifold approximation and projection for dimension reduction. arXiv preprint arXiv:1802.03426.

85. Ba, J.L., Kiros, J.R., and Hinton, G.E. (2016). Layer normalization. arXiv preprint arXiv:1607.06450. URL: https://arxiv.org/abs/1607.06450.

86. Loshchilov, I., and Hutter, F. (2019). Decoupled weight decay regularization. In International Conference on Learning Representations (ICLR). URL: https://openreview.net/forum?id=Bkg6RiCqY7.

87. Hendrycks, D., and Gimpel, K. (2016). Gaussian error linear units (GELUs). arXiv preprint arXiv:1606.08415. URL: https://arxiv.org/abs/1606.08415.

88. Dempster, A.P., Laird, N.M., and Rubin, D.B. (1977). Maximum likelihood from incomplete data via the EM algorithm. Journal of the Royal Statistical Society: Series B (Methodological) 39, 1–22. doi: 10.1111/j.2517-6161.1977.tb01600.x.

89. Silverman, B.W. (1986). Density Estimation for Statistics and Data Analysis. Chapman and Hall. ISBN 0412246201.

90. Gneiting, T., and Raftery, A.E. (2007). Strictly proper scoring rules, prediction, and estimation. Journal of the American Statistical Association 102, 359–378. doi: 10.1198/016214506000001437.

91. Liang, K.Y., and Zeger, S.L. (1986). Longitudinal data analysis using generalized linear models. Biometrika 73, 13–22. doi: 10.1093/biomet/73.1.13.

92. Cameron, A.C., Gelbach, J.B., and Miller, D.L. (2011). Robust inference with multiway clustering. Journal of Business & Economic Statistics 29, 238–249. doi: 10.1198/jbes.2010.07136.

93. Kingma, D.P., and Ba, J. (2015). Adam: A method for stochastic optimization. In 3rd International Conference on Learning Representations (ICLR). URL: https://arxiv.org/abs/1412.6980.

94. Lange, K.L., Little, R.J.A., and Taylor, J.M.G. (1989). Robust statistical modeling using the t distribution. Journal of the American Statistical Association 84, 881–896. doi: 10.1080/01621459.1989.10478852.

95. Ledoit, O., and Wolf, M. (2004). A well-conditioned estimator for large-dimensional covariance matrices. Journal of Multivariate Analysis 88, 365–411. doi: 10.1016/S0047-259X(03)00096-4.

96. Kirkpatrick, S., Gelatt, C.D., and Vecchi, M.P. (1983). Optimization by simulated annealing. Science 220, 671–680. doi: 10.1126/science.220.4598.671.

