## Supplementary information for "An electrophysiological atlas of the mouse brain"

Supplemental information

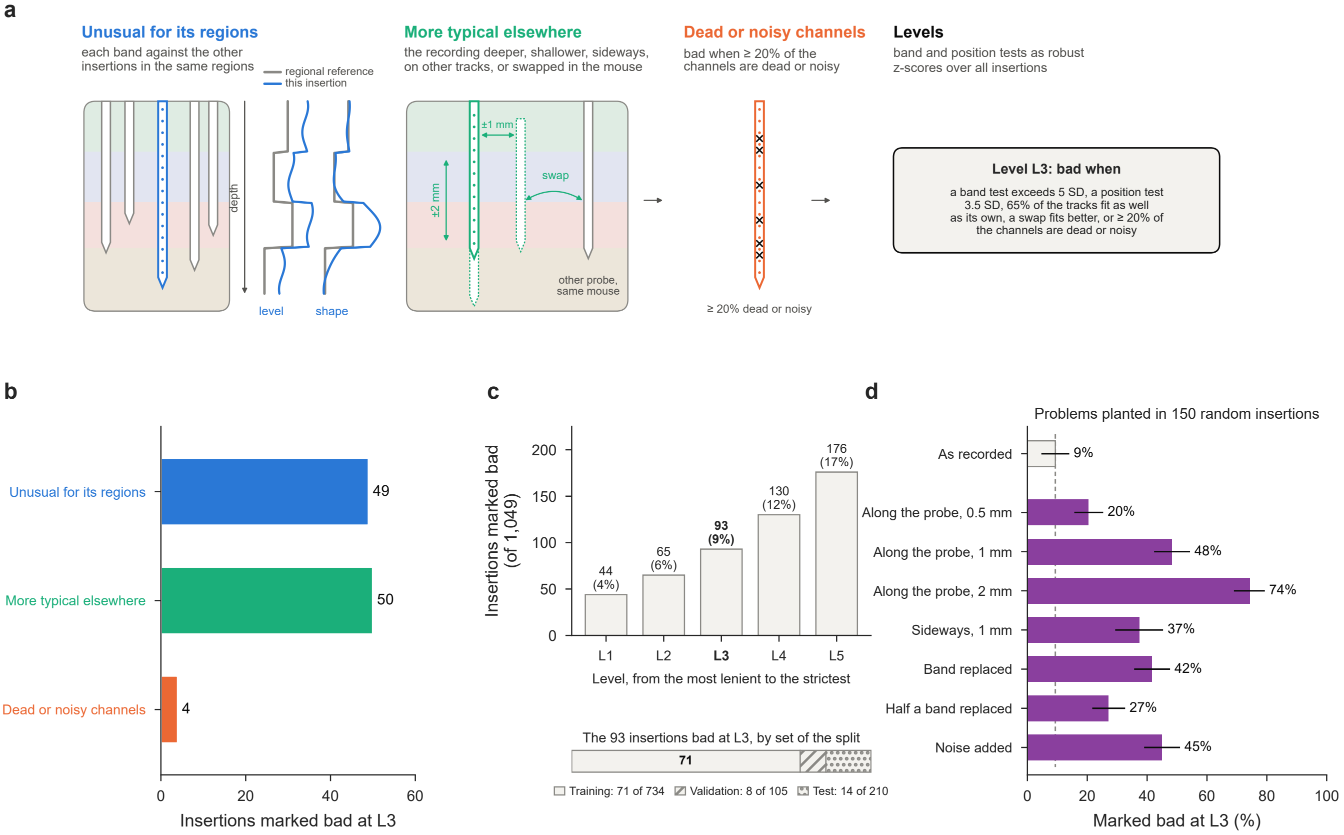


***Figure S1. Automatic quality control of the insertions, related to Figure 1.*** ***(a)*** *Schematic of the quality control. Each insertion’s recording, reduced to 100 $\mu$m depth bins, is compared with those of the other insertions in the same brain regions, and each test reduces the whole insertion to one number (STAR Methods, Automatic quality control). Eleven tests form three groups: 1) Unusual for its regions (blue): how far each band (LF, AP, waveforms) lies from the reference of the regions the insertion crosses (gray; blue, the insertion), as a level test, the typical distance over the whole probe, which catches a band offset everywhere, and a shape test, the same after removing each feature’s offset over the probe, which catches a deviation on part of the probe, such as a band broken over a few regions; 2) More typical elsewhere (green): the recording fits better with the insertion moved deeper or shallower (up to $\pm$2 mm) or sideways, placed on the track of another insertion, or swapped with another insertion of the same mouse (a sum of the two gains above 0.4, both gains positive); 3) Dead or noisy channels (orange): the insertion is marked bad when more than a fifth of its channels are labeled dead or noisy by the preprocessing. The box gives the rule of the released level (L3).* ***(b)*** *Insertions bad at L3 that fail a test of each group, of 1,049; an insertion can fail tests of several groups.* ***(c)*** *Top, the insertions marked bad at each of five nested levels, from the most lenient (L1) to the strictest (L5), each a set of limits for the tests (STAR Methods, Scores and levels); numbers above the bars, insertions and their percentage of the 1,049. A stricter level marks every insertion that a more lenient one marks. The released filter uses L3. Bottom, the 93 insertions bad at L3 by the set of the automatic split to which the insertions belonged (drawn by session before the quality control): 71 of the 734 training, 8 of the 105 validation and 14 of the 210 test insertions, all left out of training and evaluation.* ***(d)*** *Share marked bad at L3 of 150 insertions drawn at random, as recorded (gray) and with a planted problem (plum, the mean over the kinds of each family): positions moved along the probe or sideways, a band replaced by the same band of a distant insertion, or noise added. Lines, 95% bootstrap intervals over the insertions. Dashed, the same insertions as recorded.*

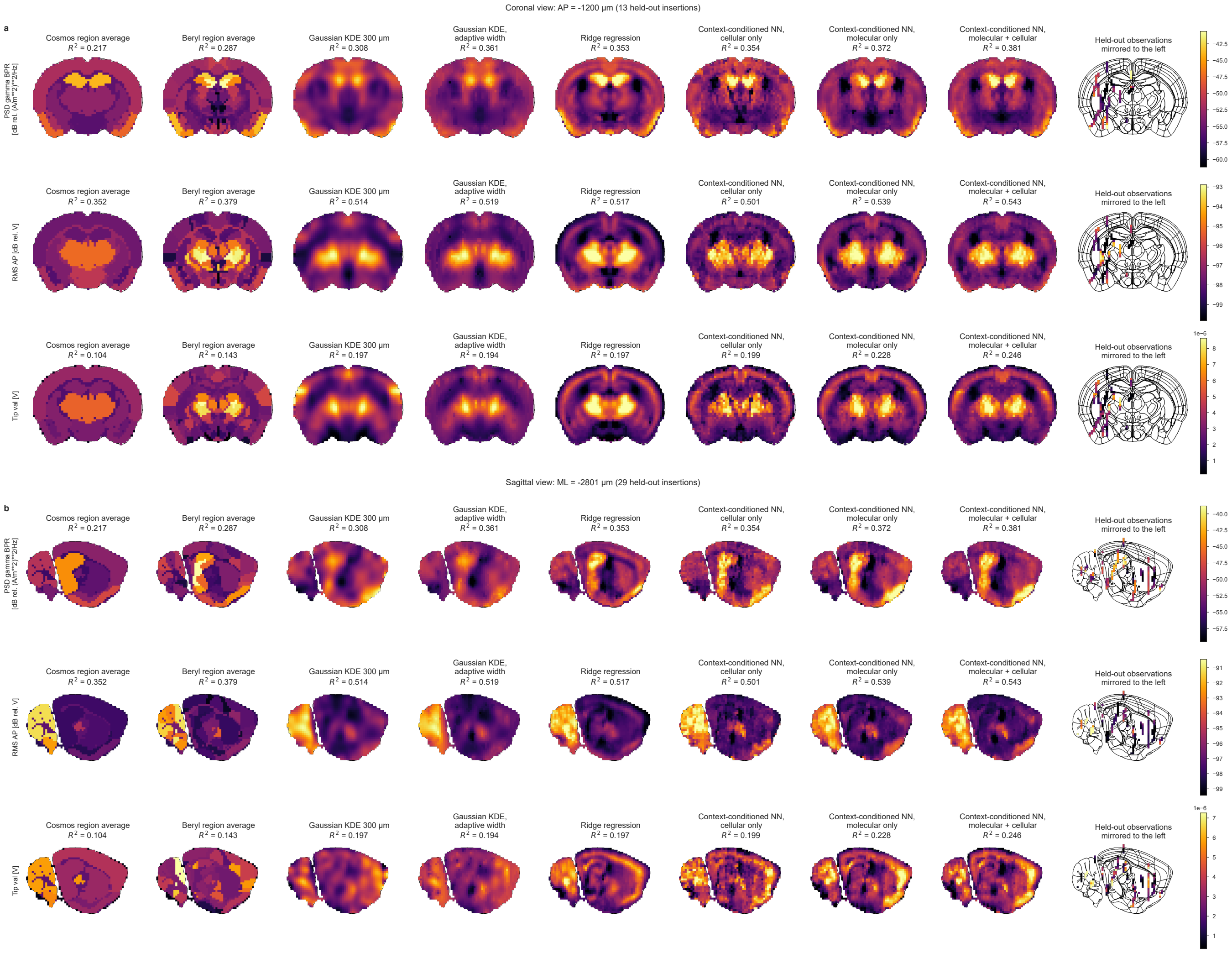


***Figure S2. Interpolation methods in a coronal and a sagittal section, related to Figure 2.*** *A comparison between interpolation methods in **(a)** a coronal section (AP = $-1.2$ mm, containing 13 test insertions) and **(b)** a sagittal section (ML = $-2.8$ mm, containing 29 test insertions), on a 200 $\mu$m grid. Each row contains one feature per group: the periodic power of the LFP after removal of its aperiodic component (`psd_residual_lfp`; LF), the standard deviation of the spike localization amplitude (`alpha_std`; AP), and the tip voltage of the waveform (`tip_val`; waveform). The columns show different interpolation methods, each titled with its held-out $R^2$ for that feature (left to right): Cosmos and Beryl region averages, Gaussian smoothing with the 300 $\mu$m kernel chosen on the validation insertions, Gaussian smoothing with an adaptive width (STAR Methods), ridge regression on the anatomical context, the context-conditioned neural network with the cellular atlas (MERFISH) only, with the molecular atlas (AGEA) only, and with both; the last column shows the recorded held-out samples near the section, mirrored onto one hemisphere. The displayed features are, for each group, the feature with the largest held-out $R^2$ margin of the combined model over the best other method, and therefore illustrate where the anatomical context helps most rather than typical features (averages in Table S3). The neural models are scored as released (interpolated context, mean over four neighbor draws); the maps use the nearest context and neighbors.*

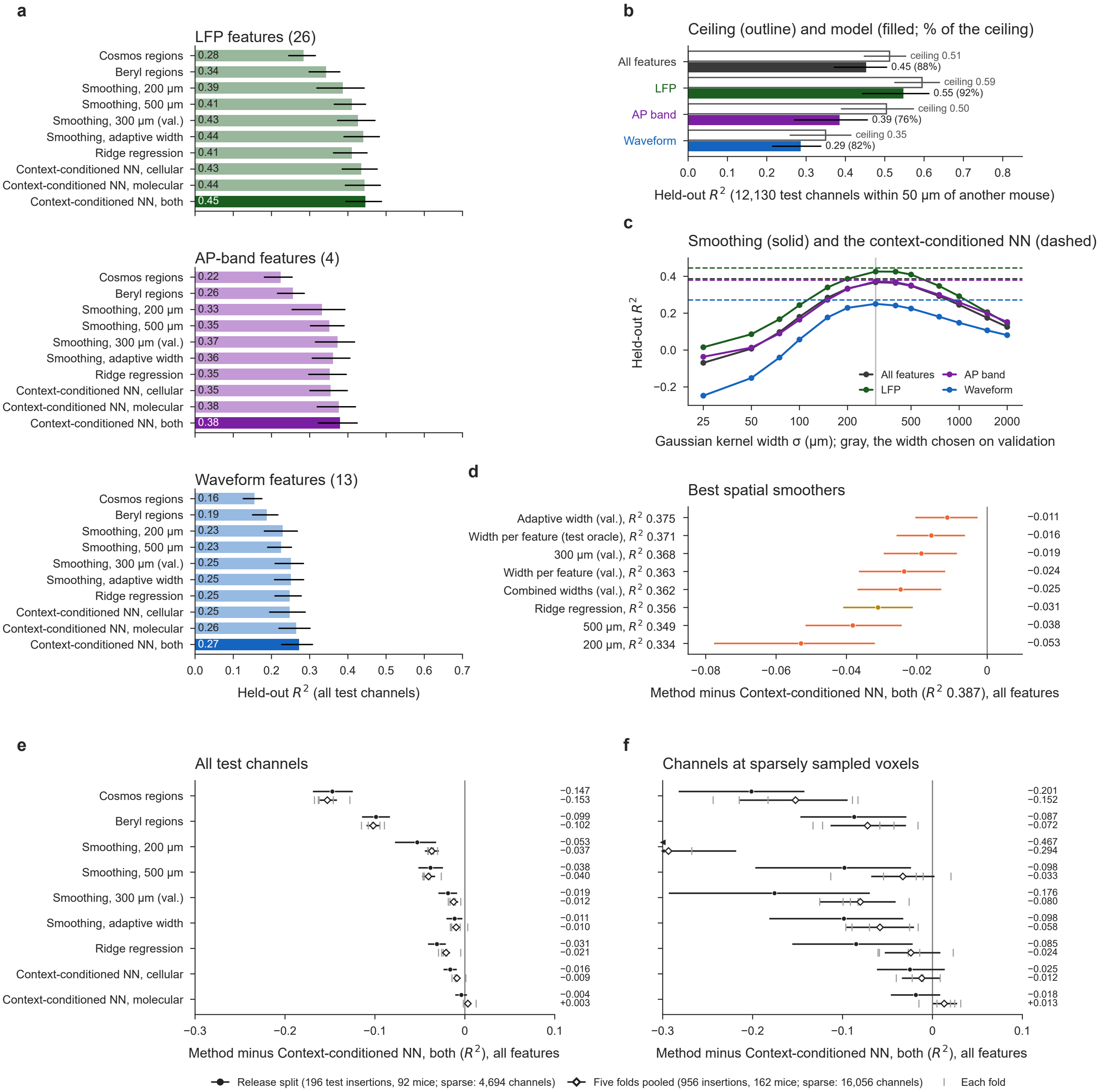


***Figure S3. Accuracy of the channel-level interpolation, related to Figure 2.*** ***(a)*** *All interpolation methods on the 196 held-out test insertions (92 mice), one row per feature group (LFP, AP band, waveform): Cosmos- and Beryl-region averages; Gaussian spatial smoothing with a 200 or 500 $\mu$m kernel, the 300 $\mu$m kernel chosen on the validation insertions, or an adaptive width; ridge regression on the anatomical context; and the context-conditioned neural network with the cellular context, the molecular context or both (the released model). Held-out $R^2$ on all 75,264 test channels.* ***(b)*** *The replicability ceiling (outlined) and the released model (filled; in parentheses, its share of the ceiling), per feature group (LFP, 0.55 of 0.59; AP band, 0.39 of 0.50; waveform, 0.29 of 0.35), on the 12,130 test channels with a training channel of another mouse within 50 $\mu$m, the only channels on which the ceiling can be estimated (STAR Methods); lines, 95% intervals over resamples of the test insertions.* ***(c)*** *Held-out $R^2$ of Gaussian smoothing against its kernel width, per feature group (solid), and of the released model (dashed); gray line, the width chosen on the validation insertions (300 $\mu$m).* ***(d)*** *The best spatial smoothers and ridge regression, each minus the released model (all features, all test channels; each method's own $R^2$ in its label): one width, one width per feature, or a combination of all widths per feature, chosen on the validation insertions; the adaptive width; and each feature's best width on the test insertions themselves (test oracle, an optimistic*

*bound). **(e, f)** Replication over other splits, each method minus the released model, all features, on all test channels **(e)** and on the 4,694 test channels at sparsely sampled voxels (f; at most two training insertions within 500 $\mu$m); arrowheads, values beyond the axis. Circles, the release split; diamonds, a five-fold cross-validation by session (956 insertions, 162 mice); gray ticks, each fold alone (the folds share most of their training data, so their spread shows robustness, not a variance). In **(a)** and **(d–f)**, every method is scored on the same test channels as the released model; lines, 95% intervals over resamples of the test mice.*

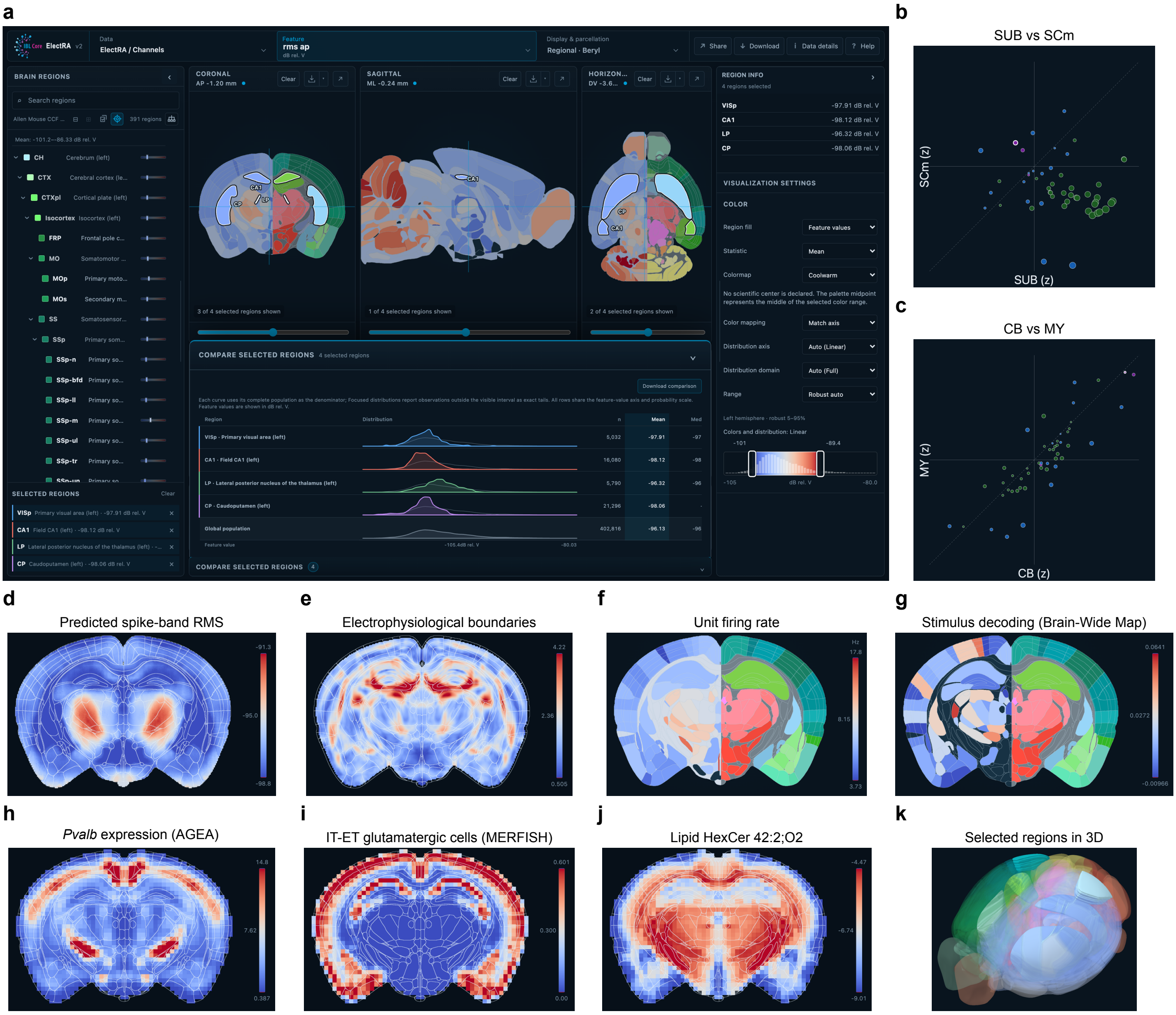


***Figure S4. The atlas website, related to Figure 2.*** *Snapshots of the website (`https://electra.iblcore.org`). All feature values are shown with the same color scale. Each panel has its own color range: the 5th to 95th percentiles of the dataset's values (of all channels in **(a)**, of the brain voxels in **(d)** and **(h–j)**, of the regions in **(g)**), except in **(e)** and **(f)**, which use the default range of their release. **(a)** The interface. The RMS AP of the recorded channels (in dB), averaged per Beryl region, is shown in coronal, sagittal and horizontal sections, the left hemisphere colored by the values and the right hemisphere by the Allen anatomy. Four selected regions (VISp, CA1, LP and CP) are outlined in the sections and listed with their means (top right), and their distributions are compared with the distribution of all channels (bottom). The website shows the channels of all 1,049 insertions of the release, before the quality control of the atlas (402,816 channels). Left, the tree of brain regions; right, the display settings and the color scale over the distribution of the values. **(b, c)** Crossplots of all 51 channel features for two selected regions: each marker is one feature, placed at the mean of the channels of each region, z-scored against all channels; bars, $\pm 1$ SEM, treating the channels as independent; marker area, the absolute Cohen's d between the two regions (pooled within-region standard deviation); color, the feature family (green, LFP; purple, AP; blue, waveform); white outline, the feature shown in **(a)** (RMS AP). **(b)** Subiculum (SUB, $x$) and the motor layers of the superior colliculus (SCm, $y$), the sharp interface of Figure S5a: the LFP features are much lower in SCm ($|d|$ up to 2.6), so most features lie far below the diagonal (Figure S5b shows the same crossplot over 43 features, with errors across insertions rather than channels). **(c)** Cerebellum (CB, $x$) and medulla (MY, $y$), each pooling all its subregions: the two regions differ little ($|d| \leq 0.81$, largest for spike width), and the features lie close to the diagonal even when features are highly distinctive relative to*

*the rest of the brain. **(d–j)** The same coronal section (AP = $-2.0$ mm) in seven datasets: **(d)** the RMS AP predicted by the channel-level model (dB); **(e)** the electrophysiological boundaries of the predicted volume (as in Figure 3a, bottom row); **(f)** the mean firing rate of the spike-sorted units per Beryl region (Hz); **(g)** the stimulus decoding effect of the Brain-Wide Map per Beryl region; **(h)** the expression of Pvalb (Allen Gene Expression Atlas); **(i)** the density of the intratelencephalic and extratelencephalic glutamatergic cell class 01 IT-ET Glut (Allen Brain Cell Atlas, MERFISH); **(j)** the lipid HexCer 42:2;O2 from the Lipid Brain Atlas. In **(f)** and **(g)**, the right hemisphere shows the Allen anatomy. **(k)** The four regions selected in **(a)**, in 3D, in the colors of their mean RMS AP within the translucent brain.*

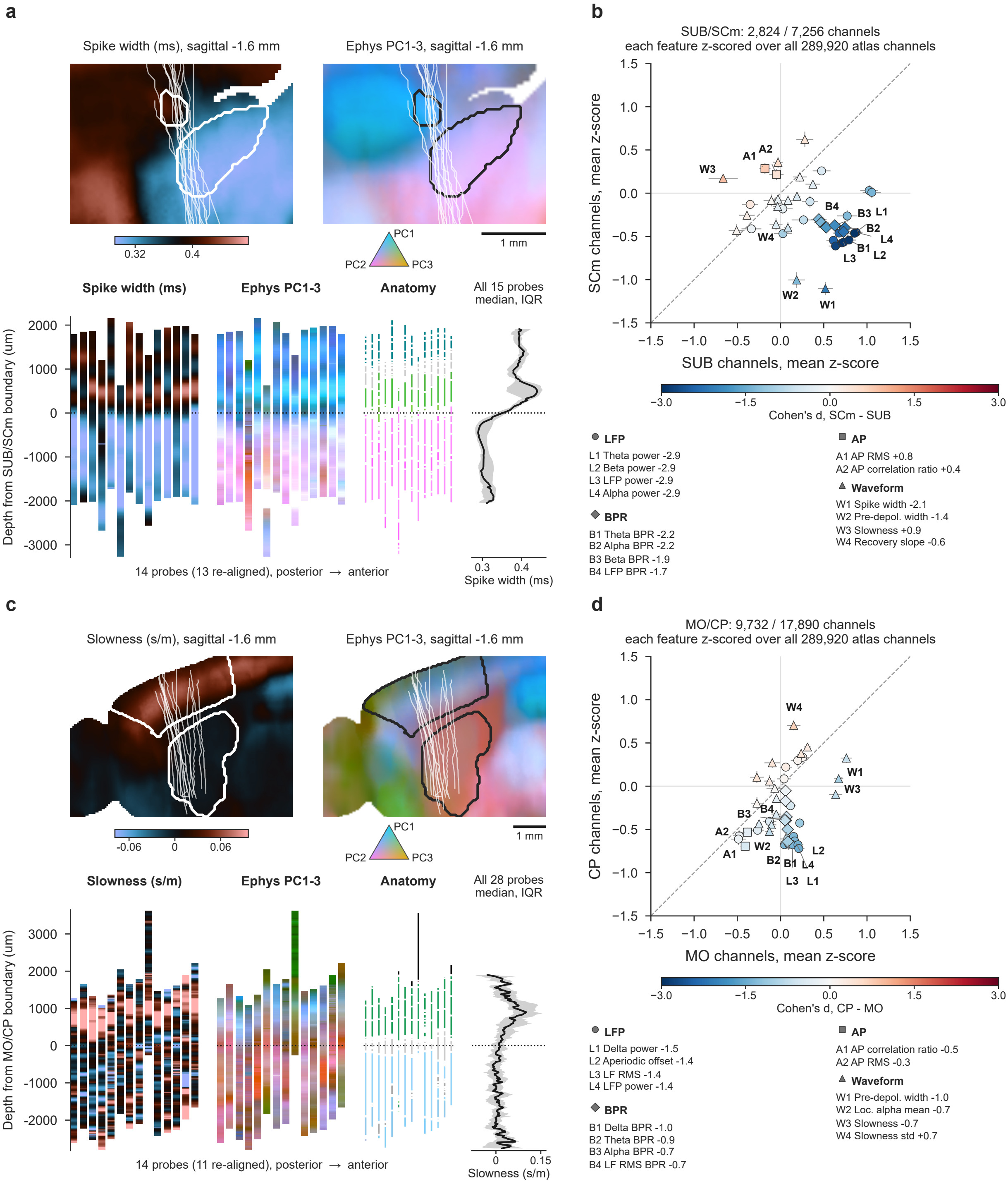


***Figure S5. Two more region-pair landmarks: SUB/SCm is a sharp interface, MO/CP a graded one, related to Figure 3.*** ***(a)*** *Subiculum (SUB) and motor layers of the superior colliculus (SCm), shown with spike width. Top, sagittal sections at ML $-1.6$ mm of the spike-width volume (left) and of PC1–3 of the encoding volume (right), with region outlines and insertion trajectories. Bottom, 14 insertions crossing both regions, sorted posterior to anterior, with depth relative to the interface (dotted line); each is drawn three times: spike width, PC1–3 and Allen CCF region. Insertions use their histology re-alignment. Right, median and interquartile range of spike width against depth, across all 15 insertions that cross the interface. Spike width drops sharply at the interface, from about 0.4 ms in SUB to about 0.3 ms in SCm ($d = -2.1$). Slowness reverses sign: spikes propagate downwards in SUB and show no consistent direction in SCm ($d = +0.9$).* ***(b)*** *Cross-plot of all 43 features, SUB ($x$) against SCm ($y$). Each marker is one feature, placed at its mean over the channels of each region, z-scored against all channels. Whiskers,*

*$\pm 1$ SEM across insertions; color, Cohen's d between the regions; marker shape, the feature family. The four largest $|d|$ of each family are labeled (L1–L4, B1–B4, A1–A2, W1–W4). Besides spike width, LFP and band-power features also separate the two regions strongly ($|d| \geq 1.7$), so many features lie far from the diagonal. **(c, d)** As **(a)** and **(b)** for motor cortex (MO) and caudoputamen (CP), shown with slowness. Positive slowness is a wave traveling away from the probe tip, i.e. upwards. Of the 14 insertions, 11 are re-aligned, and the profile covers 28 insertions. Most features lie close to the diagonal, so the contrast is moderate ($|d| \leq 1.5$). Deep MO shows the upward back-propagation of action potentials known from deep cortical layers, consistent with layer 5, seen as an inflection on the profile above the interface. Spikes in CP have a smaller spatial extent and no consistent direction ($d = -0.7$).*

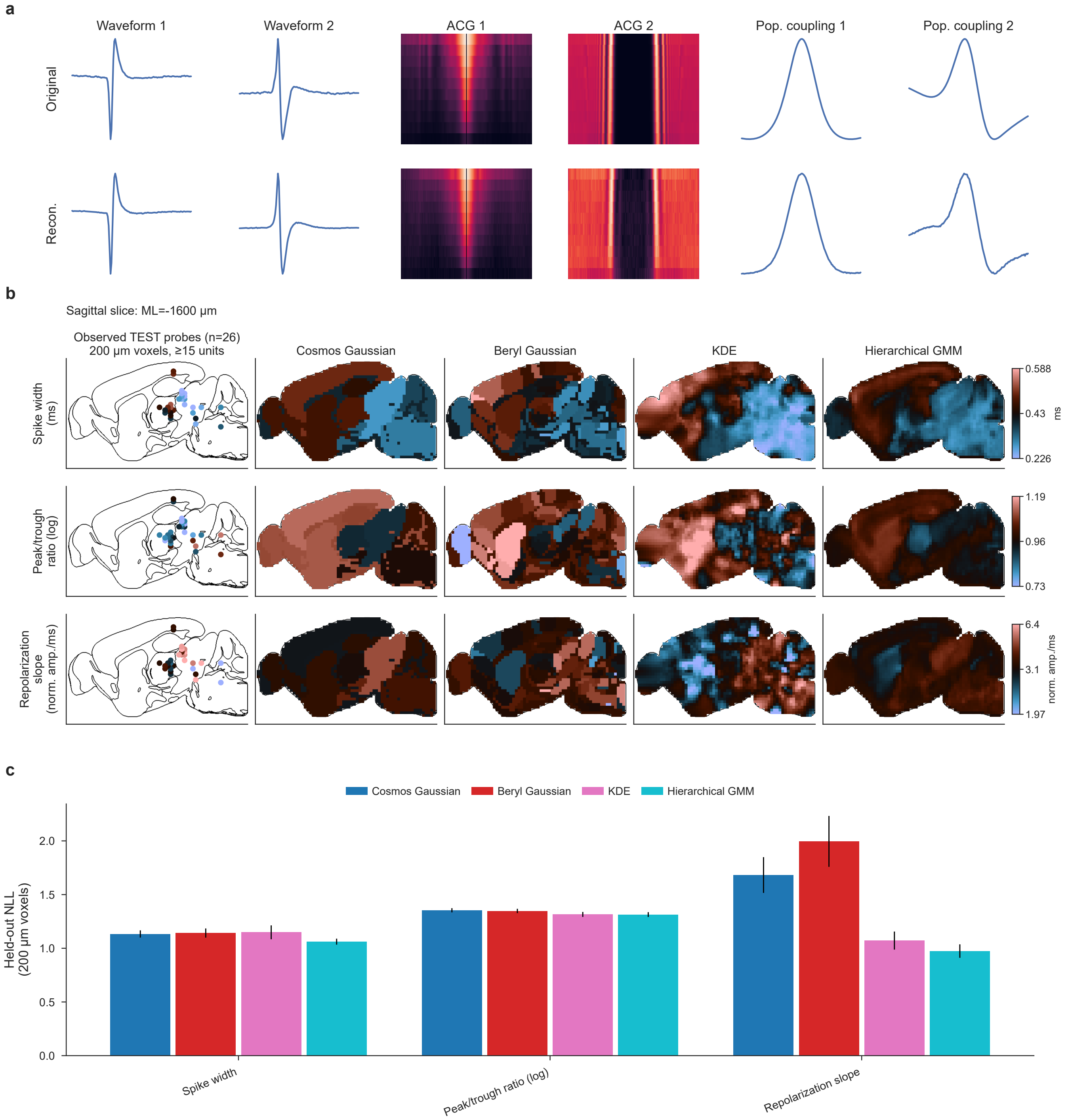



***Figure S6. Validation of the unit-level model, related to Figure 4.*** ***(a)*** *Held-out test units (top) and their reconstructions by the autoencoders (bottom), two per modality: the waveform on the channel of largest amplitude, the three-dimensional autocorrelogram (firing-rate bins* $\times$ *time lags) and the population coupling. On all 20,205 test units, the autoencoders (20 dimensions per modality) explained 84%, 96% and 99.6% of the variance; larger codes change the explained variance only slightly (Table S4).* ***(b)*** *Expected waveform features in a sagittal section on a 200* $\mu$*m grid, predicted by a diagonal Gaussian per Cosmos or Beryl region, a spatial kernel density estimate and the unit-level model (columns 2–5), next to the held-out test units averaged per voxel (left; voxels with at least 15 units). Rows: spike width, peak-to-trough ratio (log) and repolarization slope. Each row shares one diverging color scale, centered on the median of the observed voxel means and spanning their 10th to 90th percentiles.* ***(c)*** *Held-out negative log-likelihood (lower is better) of the waveform features of test units under each method's prediction for the unit's voxel (STAR Methods, Evaluation). Error bars, standard errors clustered by insertion.*

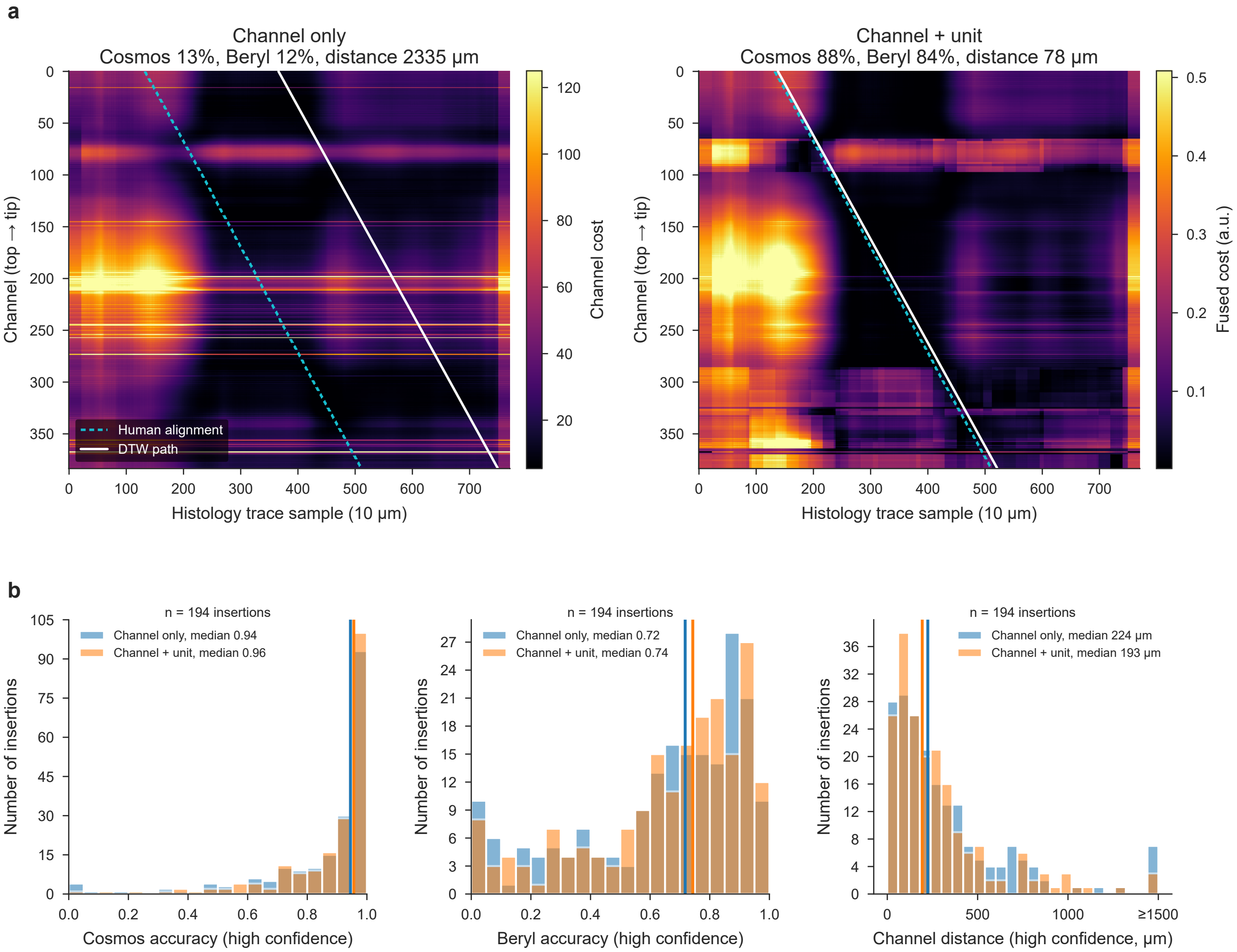


***Figure S7. Unit-level evidence in histology-based alignment, related to Figure 6.*** ***(a)*** *The held-out insertion whose channel distance decreases most with the unit evidence, aligned along its reconstructed histological track with the channel-level cost alone (left) and with the fused channel and unit-level cost (right). This insertion passes the quality control at every level (Figure S1). White, dynamic-time-warping path; dashed cyan, the manual alignment. Titles give the Cosmos and Beryl accuracies and the channel distance (median over the channels) relative to the manual alignment.* ***(b)*** *Per-insertion high-confidence Cosmos accuracy, Beryl accuracy and channel distance of the two variants on the 194 held-out insertions with high-confidence channels under both (the one insertion without spike-sorted units keeps its channel-level alignment; distances above 1.5 mm are counted in the last bin). Vertical lines, medians.*

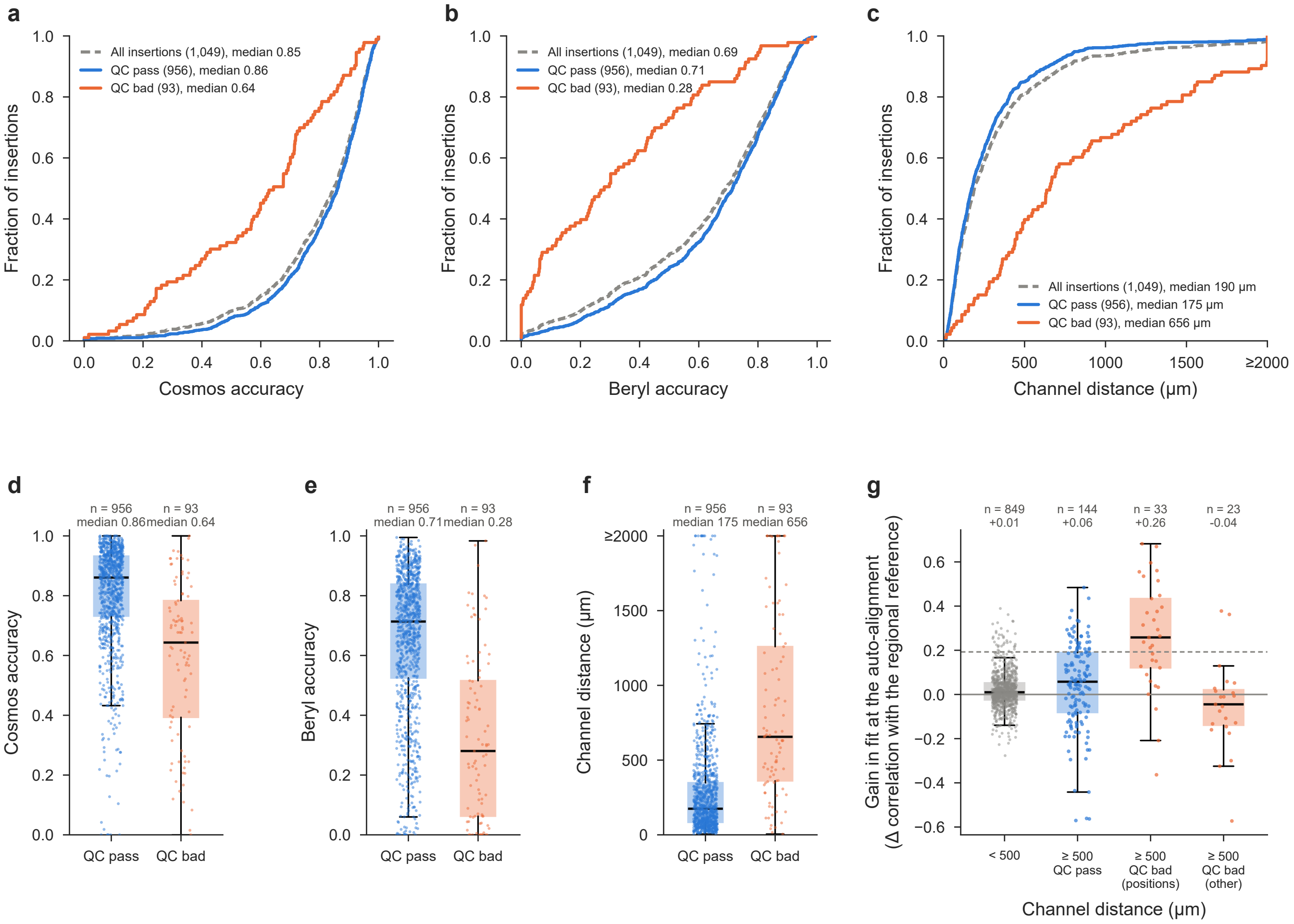



***Figure S8. Histology-based alignment of all insertions by quality control, related to Figure 6.*** ***(a–c)*** *Cumulative distributions of the Cosmos accuracy* ***(a)***, *Beryl accuracy* ***(b)*** *and channel distance* ***(c)*** *of the automated alignment relative to the manual alignment, for all 1,049 insertions, the 956 that pass the quality control and the 93 that the quality control marks bad (level L3; Figure S1). Legend, medians; distances above 2 mm are drawn at 2 mm.* ***(d–f)*** *The same as box plots (boxes, quartiles and medians; whiskers, 1.5 times the interquartile range; dots, insertions). The alignments of the training insertions that pass the quality control are in-sample; no other insertion was used for training (STAR Methods, Dataset-wide alignment).* ***(g)*** *Gain in the fit of each recording to its regions at its automatically aligned positions over its recorded ones, a difference of correlations (the fit is the correlation of the recording with the reference of its regions, averaged over the features; positive, a better fit at the automated alignment), for the insertions aligned less than 500* $\mu$*m from their recorded positions and for those 500* $\mu$*m or more away, split by the quality control (pass, bad for the channel positions, bad for another reason); numbers above, insertions and median gain. Dashed, the 95th percentile over the held-out insertions that pass the quality control (0.19), the threshold of the misplacement estimate.*

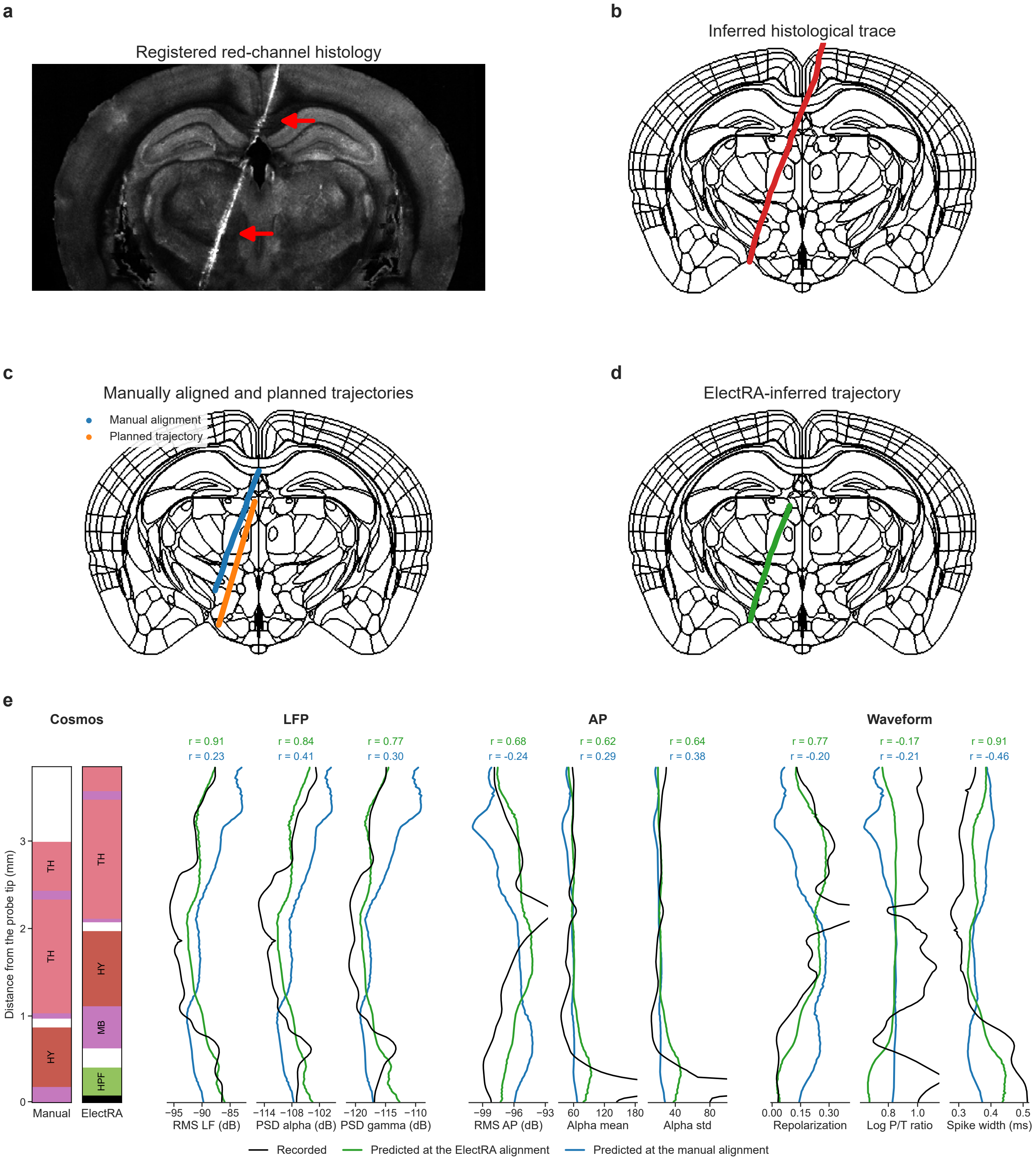


***Figure S9. Correction of a misaligned probe, related to Figure 6.*** ***(a)*** *Registered histology (red channel) along the probe track; arrows, the fluorescent track.* ***(b)*** *Trace inferred from the histology.* ***(c)*** *Manually aligned and planned trajectories.* ***(d)*** *Trajectory inferred with ElectRA.* ***(e)*** *Nine features along the probe (rows, 20 $\mu$m apart, from the top of the probe down): recorded (black), and predicted by the atlas at the automatically aligned positions (green, as in d) and at the original manually aligned positions (blue, as in c); left, the Cosmos regions of the channels under the two alignments; each axis spans both predictions and the central 90% of the recording. Above each feature, the correlation over the depth rows of the recording with the prediction at the automatically aligned (green) and at the manually aligned positions (blue). The automatic alignment places the probe about 1.1 mm deeper along the histological track than the manual alignment, at the insertion depth recorded by the micromanipulator. Over all 43 features, the*

*recording correlates with the prediction at the automatically aligned positions (median correlation over the depth rows, 0.66) but not with the prediction at the manually aligned positions ($-0.10$), and is closer to the prediction at the automatically aligned positions for 41 of the 43 features. Features: RMS LF, alpha- and gamma-band PSD (LFP); RMS AP, mean and standard deviation of the spike localization amplitude (AP); repolarization slope, peak-to-trough ratio and spike width (waveforms). The automatic quality control marks this insertion bad (level L3, for its channel positions), so the atlas was not trained on this insertion.*

### Table S1. Channel-level electrophysiological features used in ElectRA, related to Figure 1

| LF (25) | LF, continued | Waveform (13) |
| --- | --- | --- |
| `rms_lf` | `psd_residual_delta` | `depolarisation_slope` |
| `psd_delta` | `psd_residual_theta` | `repolarisation_slope` |
| `psd_theta` | `psd_residual_alpha` | `recovery_slope` |
| `psd_alpha` | `psd_residual_beta` | `polarity` |
| `psd_beta` | `psd_residual_gamma` | `slowness_s_per_m` |
| `psd_gamma` | `psd_residual_lfp` | `slowness_s_per_m_std` |
| `psd_lfp` | `aperiodic_offset` | `spatial_spread_um` |
| `rms_lf_bpr` | `aperiodic_exponent` | `spatial_spread_um_std` |
| `psd_delta_bpr` | `decay_fit_error` | `tip_val` |
| `psd_theta_bpr` | `decay_fit_r_squared` | `spike_width_secs` |
| `psd_alpha_bpr` | `decay_n_peaks` | `predepolarisation_width_secs` |
| `psd_beta_bpr` | | `spike_amplitude` |
| `psd_gamma_bpr` | **AP (5)** | `peak_to_trough_ratio_log` |
| `psd_lfp_bpr` | `rms_ap` | |
| | `alpha_mean` | |
| | `alpha_std` | |
| | `spike_count` | |
| | `cor_ratio` | |

The 43 handcrafted features used by the channel-level interpolation model, grouped by the band on which each feature is computed. The group scores (Figure S3a) and the group means of Table S3 count `cor_ratio` with the LF features (26 LF, 4 AP).

### Table S2. Unit-level electrophysiological inputs and features used in ElectRA, related to Figure 4

| **Model input** | **Size** |
| --- | --- |
| Multi-channel waveform | 20 channels × 128 samples |
| 3D autocorrelogram | 10 firing-rate bins × 201 lags |
| Population coupling | ±80 ms, 161 samples |
| **Interpretable waveform features (10)** | |
| `depolarisation_slope` | `spike_width_secs` |
| `repolarisation_slope` | `predepolarisation_width_secs` |
| `recovery_slope` | `spike_amplitude` |
| `spatial_spread_um` | `peak_to_trough_ratio_log` |
| `tip_val` | `polarity` |

The high-dimensional electrophysiological inputs used by the unit-level model, and the ten interpretable waveform features used to read out and evaluate the model.

### Table S3. Held-out $R^2$ of the interpolation methods, related to Figure 2

| **(a)** | $R^2$, release split | | | |
| --- | --- | --- | --- | --- |
| Method | All (43) | LF (26)[e] | AP (4)[e] | Waveform (13) |
| Region mean (Cosmos) | 0.239 | 0.284 | 0.224 | 0.155 |
| Region mean (Beryl) | 0.288 | 0.343 | 0.255 | 0.188 |
| Gaussian smoothing, 200 $\mu$m | 0.334 | 0.387 | 0.332 | 0.229 |
| Gaussian smoothing, 500 $\mu$m | 0.349 | 0.410 | 0.351 | 0.225 |
| Gaussian smoothing, one width (300 $\mu$m)[a] | 0.368 | 0.426 | 0.373 | 0.251 |
| Gaussian smoothing, width per feature[a] | 0.363 | 0.422 | 0.366 | 0.244 |
| Gaussian smoothing, combined widths[a] | 0.362 | 0.424 | 0.368 | 0.237 |
| Gaussian smoothing, adaptive width[a] | 0.375 | 0.440 | 0.361 | 0.250 |
| Gaussian smoothing, width per feature[b] | 0.371 | 0.430 | 0.376 | 0.252 |
| Ridge regression | 0.356 | 0.410 | 0.353 | 0.248 |
| Context-conditioned NN, cellular only[c] | 0.370 | 0.435 | 0.355 | 0.247 |
| Context-conditioned NN, molecular only[c] | 0.383 | 0.443 | 0.376 | 0.265 |
| Context-conditioned NN, molecular + cellular | 0.387 | 0.445 | 0.379 | 0.272 |

| **(b)** | Method minus model | | |
| --- | --- | --- | --- |
| | Release split | | Five folds |
| Method | All channels | Sparse channels[d] | All channels |
| Region mean (Cosmos) | −0.147 [−0.169, −0.125] | −0.201 [−0.282, −0.142] | −0.153 [−0.163, −0.142] |
| Region mean (Beryl) | −0.099 [−0.114, −0.083] | −0.087 [−0.147, −0.029] | −0.102 [−0.109, −0.095] |
| Gaussian smoothing, 200 $\mu$m | −0.053 [−0.078, −0.032] | −0.467 [−0.682, −0.305] | −0.037 [−0.045, −0.029] |
| Gaussian smoothing, 500 $\mu$m | −0.038 [−0.052, −0.024] | −0.098 [−0.197, −0.024] | −0.040 [−0.048, −0.033] |
| Gaussian smoothing, one width (300 $\mu$m)[a] | −0.019 [−0.029, −0.009] | −0.176 [−0.293, −0.070] | −0.012 [−0.017, −0.007] |
| Gaussian smoothing, width per feature[a] | −0.024 [−0.036, −0.012] | −0.242 [−0.376, −0.124] | |
| Gaussian smoothing, combined widths[a] | −0.025 [−0.037, −0.013] | −0.212 [−0.342, −0.097] | |
| Gaussian smoothing, adaptive width[a] | −0.011 [−0.020, −0.003] | −0.098 [−0.181, −0.032] | −0.010 [−0.015, −0.005] |
| Gaussian smoothing, width per feature[b] | −0.016 [−0.026, −0.006] | −0.152 [−0.261, −0.051] | |
| Ridge regression | −0.031 [−0.041, −0.021] | −0.085 [−0.156, −0.022] | −0.021 [−0.026, −0.016] |
| Context-conditioned NN, cellular only[c] | −0.016 [−0.024, −0.009] | −0.025 [−0.062, +0.014] | −0.009 [−0.012, −0.006] |
| Context-conditioned NN, molecular only[c] | −0.004 [−0.011, +0.002] | −0.018 [−0.046, +0.009] | +0.003 [+0.001, +0.006] |

Mean over features of each group. Release split: the 196 test insertions (92 mice) of the released model; method minus model, each method minus the model conditioned on both contexts on the same test channels (all 75,264, and the 4,694 sparsely sampled ones[d]); in brackets, 95% intervals over 10,000 resamples of the test mice. Five folds: a cross-validation by session in which each of the 956 insertions (162 mice) is a test insertion once and every method is refitted in each fold; the difference over all 956 insertions, each predicted by the fold in which the insertion was held out, with intervals over resamples of the mice. Neural models are scored as the released model predicts (interpolated context, mean over four neighbor draws), and ridge regression on the interpolated context. [a]Chosen on the validation insertions (in every fold, the single width chosen was 300 $\mu$m). [b]Each feature's width chosen on the test insertions: an optimistic bound of the smoothing. [c]Release split: the ablations (Figure S2), trained on bilaterally averaged context; in the five folds, the three contexts are trained identically. [d]At most two training insertions within 500 $\mu$m. [e]`cor_ratio`, an AP-band feature in Table S1, is counted with the LF features.

### Table S4. Reconstruction of held-out units as a function of the code size of the autoencoders, related to Figure 4

| Latent dimensions per modality | Waveform | 3D ACG | Population coupling |
| --- | --- | --- | --- |
| 5 | 0.69 | 0.94 | 0.993 |
| 10 | 0.77 | 0.93 | 0.993 |
| 20 (released settings) | 0.84 | 0.96 | 0.996 |
| 40 | 0.86 | 0.94 | 0.994 |

Fraction of the variance of the held-out test units explained by the reconstructions (one minus the summed squared reconstruction error divided by the summed squared deviation from the training mean), median of five trainings with different random seeds of the autoencoders with the released settings and data split. The released model, one training at 20 dimensions, explains 84%, 96% and 99.6% (Figure S6a). The population-coupling values exclude the 66 test units whose peak coupling exceeds the 99.9th percentile of the training units.

### Table S5. Held-out voxel-conditional negative log-likelihood of unit waveform features, related to Figure 4

| Method | Spike width | Peak/trough (log) | Repol. slope |
| --- | --- | --- | --- |
| Cosmos Gaussian | 1.13 ± 0.03 | 1.35 ± 0.02 | 1.68 ± 0.17 |
| Beryl Gaussian | 1.14 ± 0.04 | 1.35 ± 0.02 | 2.00 ± 0.24 |
| Spatial KDE | 1.15 ± 0.06 | **1.32 ± 0.02** | 1.07 ± 0.08 |
| Hierarchical GMM (members) | **1.06± 0.03** | **1.31 ± 0.02** | **0.97 ± 0.06** |
| Location-agnostic reference | 1.34 ± 0.03 | 1.40 ± 0.02 | 1.27 ± 0.06 |

Values in nats, for training-standardized features; lower is better. Mean over 16,919 test units in 1,446 voxels of 200 $\mu$m with at least five test units, on 188 test insertions (spike widths dequantized; mean of five repetitions of the sampling); ± standard error clustered by insertion. Bold, the lowest value of each feature (the model and the spatial KDE are tied for the peak-to-trough ratio: difference 0.001 ± 0.005).

### Table S6. Insertions used by each analysis, related to the STAR Methods

| Analysis | Insertions | Selection |
|---|---:|---|
| Data split, before the quality control | 734 / 105 / 210 | Training, validation and test insertions of the release, drawn by session |
| Channel-level model and baselines (Figures 2, S2 and S3; Table S3) | 196 | Test insertions that pass the quality control (92 mice) |
| Five-fold cross-validation (Figure S3e,f; Table S3) | 956 | All insertions that pass the quality control (162 mice) |
| Choice of the quality-control level (Table S7) | 174 | Test insertions that pass the quality control at every level |
| Unit-level model (Figures 4 and S6) | 198 | Test insertions of the unit-level split (199; 94 mice) with spike-sorted units |
| Unit waveform likelihood (Table S5) | 188 | Test insertions with a 200 $\mu$m voxel of at least five test units |
| Histology-based alignment (Figures 6c and 7b) | 196 | All test insertions of the channel-level model |
| Unit-level evidence (Figure S7) | 196 | The insertion without spike-sorted units keeps its channel-level alignment |
| high-confidence channels (Figure S7b) | 194 | Insertions with high-confidence channels under both alignments |
| unit-only alignment | 195 | Test insertions with spike-sorted units |
| Ephys-only localization and planned trajectory (Figure 7) | 195 | Test insertions with a usable planned trajectory |
| Likelihood temperature of the ephys-only localization | 96 | Validation insertions with a planned trajectory |
| Dataset-wide alignment (Figures 6d and S8) | 1,049 | All insertions of the release, including those marked bad |

Each analysis uses every test insertion that it can process, so the numbers differ by the insertions that lack what the analysis needs (STAR Methods).

### Table S7. Choice of the quality-control level, related to Figure S1

| | Bad | Training | Change in $R^2$ | Model trained without quality control | | |
|---|---|---|---|---|---|---|
| Level | insertions | insertions | [95% interval] | $R^2$, pass | $R^2$, bad | Distance |
| None | 0 | 734 | | | | |
| L1 | 44 | 701 | −0.002 [−0.013, +0.009] | 0.369 (205) | −0.398 (5) | 222 / 764 |
| L2 | 65 | 685 | −0.003 [−0.016, +0.009] | 0.376 (201) | −0.186 (9) | 220 / 990 |
| L3 (released) | 93 | 663 | +0.004 [−0.010, +0.019] | 0.381 (196) | −0.058 (14) | 218 / 716 |
| L4 | 130 | 637 | +0.003 [−0.012, +0.018] | 0.394 (187) | −0.003 (23) | 212 / 580 |
| L5 | 176 | 607 | −0.002 [−0.016, +0.013] | 0.410 (174) | 0.080 (36) | 181 / 600 |

Bad insertions, of the 1,049 of the release; training insertions, of the 734 of the split. Change in $R^2$: the channel-level model retrained at each level minus the model trained without quality control, on the 174 test insertions that pass every level; the 95% intervals combine a paired bootstrap over test insertions with the variability between trainings (STAR Methods, Choice of the level). Right, post hoc, the model trained without quality control on the test insertions that pass each level and on those marked bad at that level: held-out $R^2$ (number of insertions) and the median channel distance ($\mu$m; pass / bad) of its histology-based alignment from the recorded positions.
